# *Akkermansia* genomic phase variation shapes context-dependent host interactions

**DOI:** 10.64898/2026.12.10.772750

**Authors:** Magdalena Ksiezarek, Mi Ni, Yu Fan, Jessica A. Portillo, Wanjin Qiao, Meifan Zhang, Edward A. Mead, Yangmei Li, Anketse Debebe, Mellissa Picker, Thomas Marron, Jeremiah J. Faith, Susan Bressman, Rachel Saunders-Pullman, Inga Peter, Xue-Song Zhang, Martin J. Blaser, Lauren E. Davey, Raphael H. Valdivia, Gang Fang

## Abstract

*Akkermansia muciniphila* (Amuc) is a prominent human gut commensal associated with several diseases and treatment responses, and a candidate next-generation probiotic for metabolic and immunological health. Yet, its biological effects vary across hosts and are not fully explained by bacterial abundance or strain identity. Here, we broadly charted a landscape of genomic phase variation (gPV) in Amuc and show that gPVs generate extensive reversible heterogeneity within Amuc populations. We identified 43 gPV loci affecting 94 genes, with enrichment in bacterial surface-associated functions, especially proteins with a signature PEP-CTERM sorting motif. Analysis of ∼3,000 Amuc-positive human gut metagenomes revealed gPV shaped by both host (e.g. age) and microbial factors (gut microbiome composition, *Akkermansia* strain). When comparisons were restricted to the same bacterial strain, gPV configurations were more similar within individuals over time than between individuals, while greater fluctuations were observed during early life. Experimental colonization of mice reproducibly selected specific gPV orientations, and human gPV configurations were frequently lost during cultivation, together suggesting that individual gPV loci are subject to distinct selective pressures during host colonization. Finally, we showed that selected phase-variable PEP-CTERM proteins altered the physiology of human intestinal epithelial cells, suggesting roles in modulating host cellular responses. Together, our findings establish gPV as a source of functional heterogeneity beyond strain identity, providing a mechanism through which the same Amuc strains may interact differently within and across hosts. Accounting for this within-strain plasticity may improve the efficacy of *Akkermansia*-based interventions.

## INTRODUCTION

*Akkermansia muciniphila* (Amuc) is a prominent member of the human gut microbiome and a candidate next-generation probiotic, with reported effects on host metabolic, inflammatory and immune outcomes as well as treatment responses^1–4^. Several Amuc-derived molecules, including the outer membrane protein Amuc_1100, the secreted protein Amuc_1631, and extracellular vesicles, can directly engage host immune, metabolic, and epithelial signaling pathways^3,5–10^, supporting the growing interest in Amuc as both a marker of host health status and as a potential therapeutic candidate^11–14^. However, the gastrointestinal (GI) tract represents a dynamic selective environment, shaped by host mucosal innate and adaptive immunity, dietary intake, competition within a dense resident microbiota, and other pressures that vary substantially between individuals and over time within the same host^15–18^. Consistent with this heterogeneity, the associations and biological effects reported for Amuc are not uniform across hosts or experimental contexts, with both beneficial and detrimental consequences described^14,19–21^. This variability indicates that the presence or abundance of Amuc per se does not fully predict the physiological outcomes to their host, raising the question of the sources that contribute to this heterogeneity.

Genetic variation plays an important role in the adaptation of bacterial populations to such host and environmental pressures^22,23^. The genus *Akkermansia* comprises several human-associated species with distinct genomic and functional characteristics^24–28^, and substantial diversity also exists within Amuc, the predominant *Akkermansia* species in the human gut. For instance, the two Amuc subspecies commonly called phylogroups AmIa and AmIb, differ in genomic content and have been associated with differences in potential host-related outcomes^25,27^. However, genetic variation between species or strains accounts for only some differences in bacterial behavior, suggesting additional mechanisms that contribute to functional heterogeneity, below the level of gene content or strain identity.

Phase variation (PV) offers a complementary adaptive mechanism^29–33^. By reversibly changing the expression or structure of specific bacterial components within a single bacterial strain, often through invertible DNA elements, PV can generate phenotypically distinct subpopulations without the fitness cost of a fixed mutation^31,34^. Phase-variable expression has been extensively characterized in bacterial pathogens, where it regulates functions including adhesion, cell surface composition, and virulence^35–37^. PV is also widespread among commensal gut bacteria, particularly affecting surface-associated and host-interacting functions^29,30,38–40^. In *Bacteroides*, reversible genomic inversions regulate capsular polysaccharides and other surface components, and environmental pressures including bacteriophage exposure and intestinal inflammation can select for their specific orientations^34,38,40,41^. This example illustrates how phase-variable regulation allows gut bacteria to adapt to changing host and environmental conditions without the cost of permanent genetic change.

Genomic phase variation (gPV) mediated by reversible inversions has also been identified in *Akkermansia*^29,39,42,43^. Preliminary studies have linked individual gPV loci to host colonization and adaptation to environmental conditions^39,43^. However, the extent and organization of gPV across *Akkermansia* populations within the human gut remain poorly understood. More importantly, it is unknown whether the same strain can occupy different phase-variable states in different hosts, allowing PV to serve as a source of functional variation beyond strain identity, and whether there are consequences for Amuc–host interactions.

Here, we comprehensively map gPV across host-associated *Akkermansia*, focusing on Amuc in the human gut. We hypothesized that gPV defines functional states below the level of strain identity, in which the same strain can present different host-facing molecules in different hosts. To test this, we asked three questions: (1) how extensive is gPV in *Akkermansia*, and which bacterial functions are impacted; (2) can the same strain assume differing gPV states according to host, and which factors shape these states in humans and in controlled colonization; and (3) can proteins regulated by phase-variable loci directly influence host-cell responses. By integrating long-read DNA sequencing with population-scale analysis of human metagenomes, longitudinal and same-strain comparisons, experimental colonization models, and functional characterization of selected phase-variable proteins, we show that conserved genomic inversions in *Akkermansia* generate distinct gPV configurations that are selected by the host factors and resident microbiome, and remain dynamic within the same strain. Functional characterization further shows that proteins encoded by highly variable gPV loci can directly affect host-cell responses. Together, our findings establish gPVs as a biologically relevant source of functional heterogeneity beyond strain identity, with implications for Amuc–host interactions.

## RESULTS

### Genomic phase variation forms a widespread regulatory architecture enriched for host-facing functions in *Akkermansia*

To characterize gPV mediated by genomic inversions (**Fig. 1A**) in *Akkermansia*, we first assessed the overall prevalence of gPV loci and their distribution across species of the *Akkermansia* genus. *De novo* detection from ∼1,600 genomes assembled from public short-read metagenomic datasets suggests that gPV is widespread across the genus, with the greatest number of loci detected in Amuc. However, other species are less common in humans and may be underrepresented in the analyzed datasets (**Fig. 1B, Methods**).

**Figure 1.**
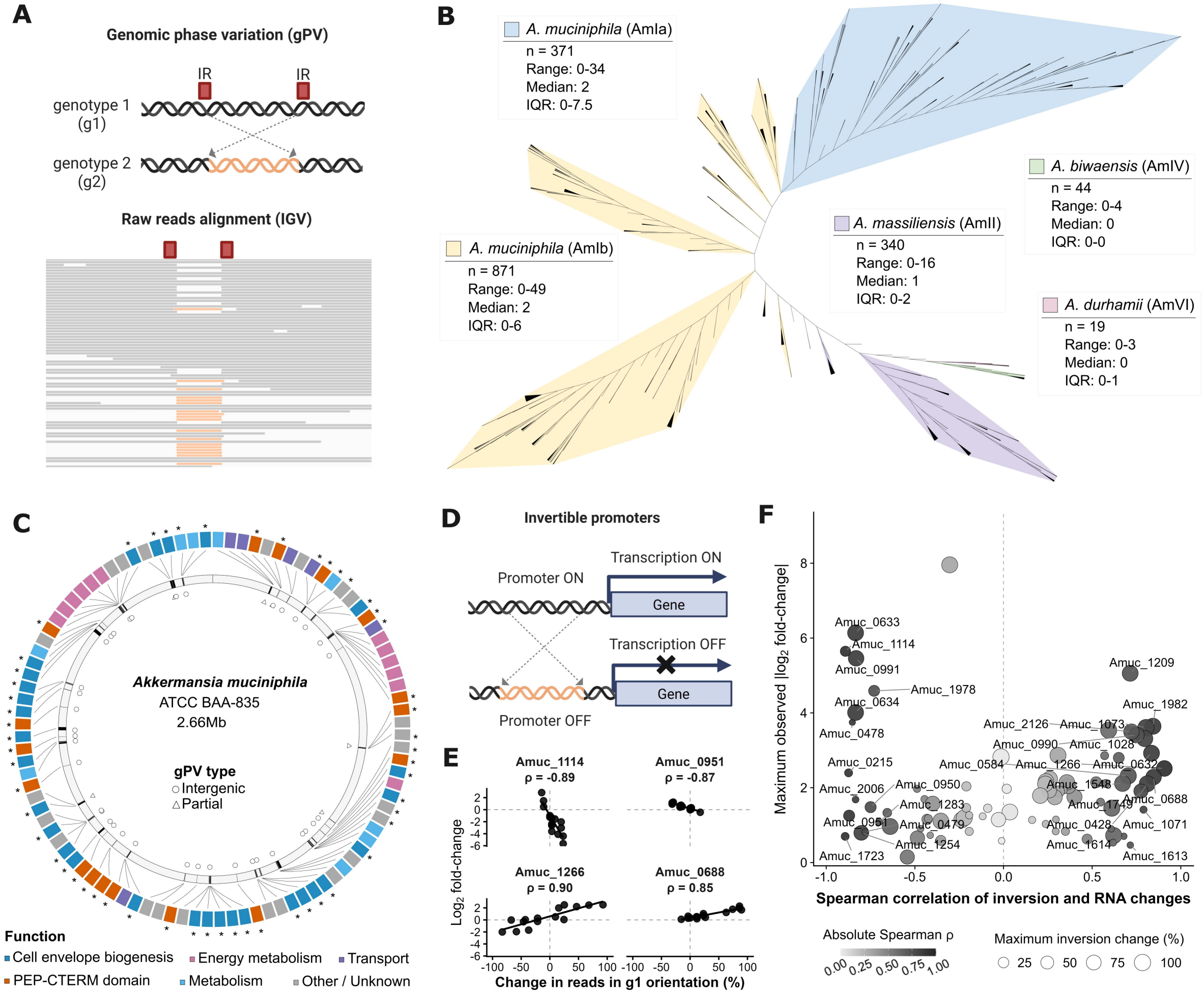
A phase-variable regulatory architecture in *Akkermansia*. **(A) Schematic of genomic phase variation (gPV)** mediated by inversion of a DNA segment between inverted repeats (IRs; indicated by red rectangles), generating two alternative orientations (genotypes g1 and g2). The bottom panel shows representative raw long-read alignments illustrating the coexistence of both orientations, visible as split-read alignments, with inverted segments (g2) highlighted in orange to match the upper panel. **(B) Species-level overview of *de novo* detected gPVs across *Akkermansia* species.** The midpoint-rooted *rpoB* phylogeny includes human-associated metagenome-assembled genomes (MAGs) with ≥30× estimated *Akkermansia* coverage. Only MAGs with ≥90% completeness and <5% contamination were subjected to gPV detection using PhaseFinder. Colored clades indicate the five major *Akkermansia* species/subspecies, assigned by ANI. Summary boxes show the number of genomes analyzed (n) and the range, median, and IQR of the number of inversions detected per genome using PhaseFinder. **(C) Genomic distribution and functional annotation of phase-variable genes in *A. muciniphila*.** The Circos plot shows the ATCC BAA-835 chromosome, with phase-variable genes indicated by black bands. Inner symbols denote intergenic (circles) or partial (triangles; affecting both intergenic and intragenic regions) gPV types, and the outer colored layer indicates the functional class of each phase-variable gene (multiple genes may be associated with a single gPV; see Methods). Asterisks denote genes predicted to encode a signal peptide or assigned to functional classes associated with surface exposure. **(D) Invertible-promoter regulation of gene expression.** Schematic representation of a promoter inversion and the resulting change in downstream gene expression. **(E) Representative correlations between gPV orientation and gene expression.** Four genes showing positive and negative correlations between changes in g1-oriented reads (%) and gene expression (RNA log₂ fold change) are shown. Each point represents one of the 15 pairwise comparisons among the six biological groups. Lines show linear fits for visualization. Panel titles indicate the gene and Spearman correlation coefficient (ρ). **(F) Association between gPV orientation and gene expression across biological-group comparisons.** Each point represents one phase-variable gene. For each gene, the x-axis shows the Spearman correlation between changes in g1 orientation and RNA log₂ fold change across the 15 pairwise comparisons among the six biological groups. The y-axis shows the largest absolute RNA log₂ fold change observed for each gene. Point size represents the maximum observed change in gPV orientation (%), and point shading indicates the absolute Spearman correlation coefficient (|ρ|). Labels denote the 30 genes with the strongest correlations, ranked by |ρ|.

We next used in-house long-read sequencing across diverse experimental conditions to capture the gPV repertoire present in the Amuc type strain MucT (ATCC BAA-835, **Methods**) in individual samples. The collection was comprised predominantly of the Amuc MucT and its isogenic variants across *in vitro* cultured and *in vivo* mouse samples (n = 212), with additional human-derived strains and samples (n = 145; **Supplementary Table S1**). We detected a median of eight *de novo* gPV loci per Amuc sample (range 1–25; median length 203 bp), with notably more gPV loci detected in mouse-derived than cultured populations when comparing datasets from the same strain (median 10 versus 6 per sample, **Supplementary Table S2**), indicating greater gPV heterogeneity *in vivo*. Apart from the known structural variants in the MucT-derived collection, no additional deletions or insertions were identified, suggesting that gPV represents a major source of short-term genomic plasticity in Amuc.

We validated 43 inversions (**Fig. 1C**) based on both inverted repeats and sequencing reads supporting the presence of both gPV states (**Methods**). In total, 94 genes were positioned downstream of gPV loci (including 65 proximal genes, **Methods**). These genes were enriched for predicted surface-exposed factors, including outer membrane autotransporters, glycosyltransferases, lipopolysaccharide-associated proteins, and PEP-CTERM domain-containing proteins. Genes associated with energy and metabolic functions formed a secondary group (**Fig. 1C**). Notably, many gPV-regulated genes belonged to recurring protein families (**Supplementary Fig. S1, Methods, Supplementary Table S3**). The largest cluster comprised proteins of unknown function that share a conserved PEP-CTERM motif and EstA autotransporters. All *estA* genes encoded in the Amuc genome were associated with upstream gPVs, suggesting pervasive phase-variable regulation of this family of proteins with highly conserved autotransporter domain (**Supplementary Fig. S2**). Glycosyltransferase families 2 and 8 were also enriched among gPV-associated genes, providing further indication that Amuc surface-exposed functions are disproportionately regulated by gPV.

The most common gPV type was an invertible promoter (**Fig. 1D**), located upstream of coding sequences and predicted to alter promoter architecture, consistent with a regulatory role (**Supplementary Table S4**). To test the regulatory impact of gPVs, we integrated corresponding RNA and DNA datasets. Among the 86 genes for which correlations could be calculated (**Methods**), the median absolute Spearman correlation between gene expression and inversion orientation was 0.51 (IQR: 0.29-0.74). Strong correlations (|Spearman ρ| ≥ 0.7; **Fig. 1E,F**) were observed for 28 genes, including 23 proximal genes, with PEP-CTERM proteins among the most strongly correlated (**Supplementary Table S5**). Most proximal genes associated with these gPV loci were conserved across other Amuc strains, and less across other *Akkermansia* species (**Supplementary Figs. S3-S4, Methods**). Nonetheless, gPV loci detected *de novo* in *A. massiliensis* frequently affected similar functional groups, including PEP-CTERM/VPEP domain-containing proteins, autotransporters, and glycosyltransferase-associated genes (**Supplementary Table S6**). These findings suggest that gPV targeting host-facing functions is a shared feature across *Akkermansia* species.

### Phase-variable states are structured in the gut and often change during cultivation

Having established gPV as regulators of cell surface components, we next asked whether the orientations of these loci are randomly distributed across samples obtained from the human gut or reflects host-associated selection. To address this question, we sequenced 45 fecal samples from 35 subjects as a long-read discovery cohort (**Methods, Supplementary Table S1**) and cultured isolates from 10 matched *in vivo*–*in vitro* pairs.

Across these human samples, 23 of 37 gPV loci (62.6%) displayed bimodal orientation distributions, with populations occupying either predominantly forward or reverse states rather than intermediate frequencies (**Fig. 2A, Supplementary Table S7**). In contrast, other 14 loci (37.8%) showed a strong preference for a single orientation across individuals. These patterns were observed across both Amuc phylogroups (**Supplementary Fig. S5**) but were less defined among the gPV loci shared with *A. massiliensis* (**Supplementary Fig. S6**).

**Figure 2.**
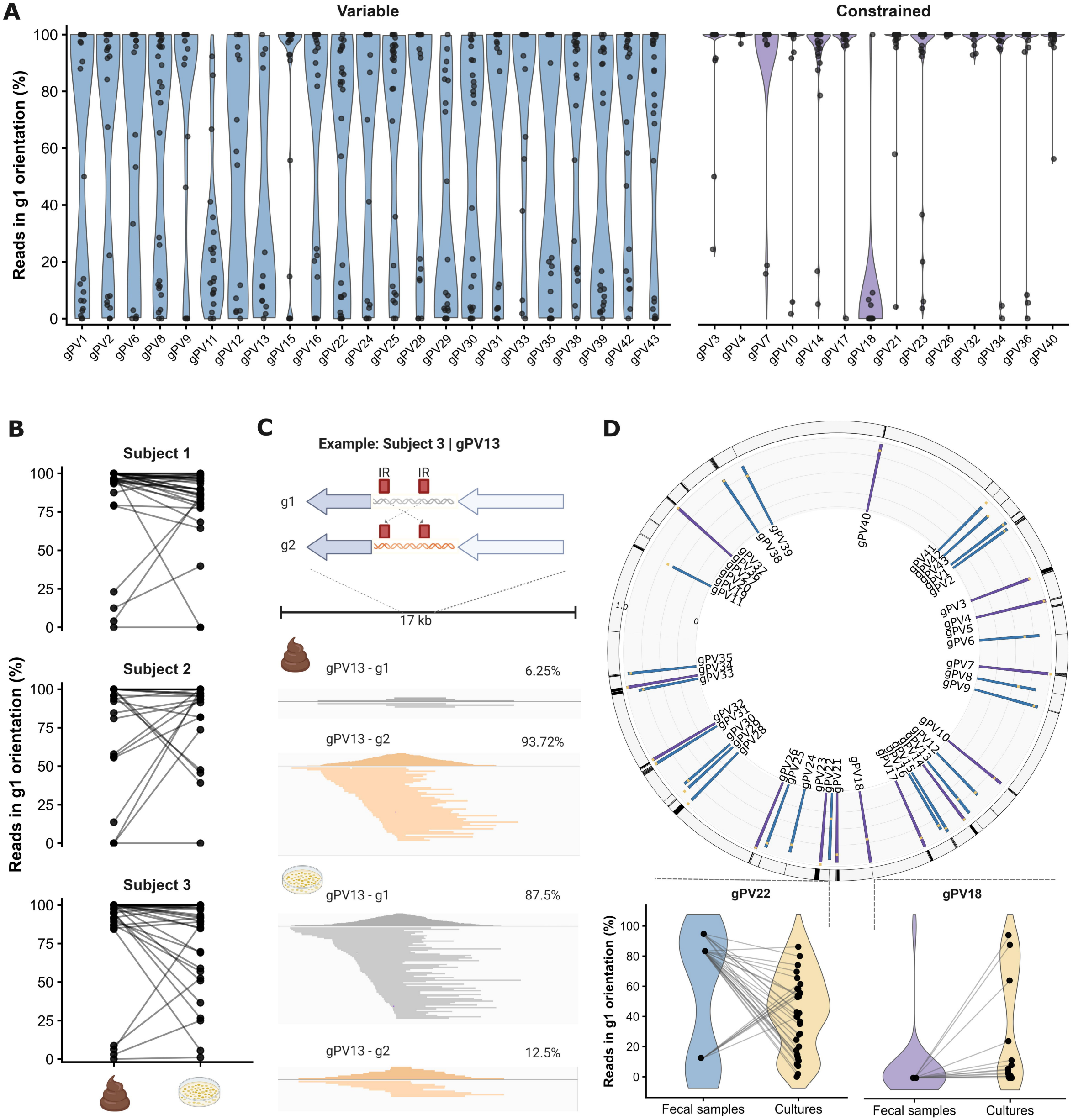
Host-associated selection shapes phase-variable states in *Akkermansia* populations. **(A) Distribution of gPV inversion orientations across human gut samples.** Each point represents one sample and violins summarize the distribution of g1 orientation frequencies for each gPV locus. Only loci detected in at least 40% of samples with ≥10 supporting reads were included. Based on their orientation patterns across the cohort, loci were classified as Constrained (narrow orientation distribution or ≥80% of samples in the same dominant orientation) or Variable (all remaining loci). **(B) Matched human-to-culture comparison of gPV inversion orientations in three representative human-derived *A. muciniphila* strains.** Each panel shows the original human fecal sample (left; fecal icon) with the corresponding cultured isolate (right; culture plate icon). Each line represents one gPV locus detected in both samples, connecting its orientation frequency before and after cultivation. Human icons above each panel denote different individuals. **(C) Representative example of host-associated states of a gPV *in vivo* and following initial laboratory cultivation *in vitro*.** The upper panel shows the genomic organization of the inversion relative to neighboring genes. The lower panel shows long-read alignments to genotype-specific reference sequences (g1 and g2) for the selected gPV. The IGV view was zoomed out to display the full length of reads spanning the inversion region. Reads corresponding to the g1 orientation are shown in grey and those corresponding to g2 in orange. Percentages indicate the proportion of reads assigned to the g1 and g2 orientations in each sample. Mismatched bases are not shown for clarity. **(D) Genome-wide organization of variable and constrained gPVs across the *A. muciniphila* chromosome.** The Circos plot displays genomic positions of all evaluated gPVs. The inner histogram represents the human organization score for each locus, calculated only for gPVs evaluated in at least 10 human samples. Histogram bars are colored according to the human classification, with Variable loci shown in blue and Constrained loci shown in purple. Yellow marks indicate the corresponding culture organization score for each gPV, allowing direct comparison between human and cultured samples. Representative examples of one Variable (gPV22) and one Constrained (gPV18) locus are shown below. Black points indicate human samples with matched cultured isolates, and lines connect corresponding strains (cultures include multiple replicates and conditions). Violins summarize the distribution of inversion orientations across all evaluated human and cultured samples.

To assess whether host-associated Amuc gPV states persist during cultivation under laboratory conditions, we compared human fecal samples and their corresponding cultured isolates obtained after liquid enrichment and isolation of pure colonies on agar. Across subjects carrying Amuc, gPV configurations frequently differed between *in vivo* and *in vitro* states (**Fig. 2B,C**). For several loci, orientation frequencies changed dramatically from their original state following cultivation. Notably, loci showing bimodal orientation distributions in human samples often exhibited more intermediate orientation patterns (20-80% of reads in g1 orientation) in culture (two-sided paired Wilcoxon signed-rank test, P = 0.011; **Supplementary Fig. S7**; examples shown in **Fig. 2D**, **Supplementary Fig. S8**). *A. massiliensis* shared substantially fewer gPV loci, nevertheless, shifts following cultivation were also observed (**Supplementary Fig. S9**). These observations suggest that factors in the human GI tract contribute to the selection of specific gPV states *in vivo*, while growth under laboratory conditions alters these selective pressures and disrupts the host-associated gPV configurations. Furthermore, gPV configurations can be both persistent and dynamic within an individual. In one infant^44^ sampled at five timepoints spanning 430 days, several gPV states remained stable throughout this period, while others shifted over time (**Supplementary Fig. S10**), either across consecutive timepoints or in association with antibiotic treatment or strain replacement events.

Together, these findings indicate that *Akkermansia* gPVs do not occupy random orientation states in humans. Instead, many gPV loci repeatedly occur in discrete *in vivo* configurations that differ from their corresponding cultured isolates, consistent with ongoing host-associated selection acting on phase-variable states within the gut and/or relaxed or opposing selection under culture conditions, although the underlying selective pressures remain unknown.

### Host, microbial ecology and phylogroup shape phase-variable states in the human gut

To test whether the gPV patterns in our discovery cohort are reflective of larger populations, we screened ∼30,000 public human gut metagenomes, focusing on Amuc, as many gPV loci identified in our reference are species-specific. We identified a validation cohort of 2,940 samples from 2,447 subjects across multiple studies with sufficient Amuc coverage, detecting a median of 30 reference gPV loci per sample (**Methods; Supplementary Tables S8 and S9**). Four gPVs were excluded from downstream analyses due to low support, limited variation or insufficient representation (**Methods; Supplementary Table S10**). Notably, two of these excluded gPVs were nearly invariant across human populations and were located in regions linked to differential DNA methylation, suggesting an additional layer of phase-variable regulation in Amuc (**Supplementary Fig. S11**).

The population-scale data confirmed that gPV states are structured rather than random. Most sample-gPV observations (89%) were dominated by a single orientation, either forward (g1) or reverse (g2) (**Fig. 3A**), and individual loci recapitulated the distributions observed in our discovery cohort (**Fig. 3B**). Surface-associated proteins, particularly PEP-CTERM domain proteins, were the most variable functional class, with the greatest g1/g2 variation across samples (**Fig. 3C**).

**Figure 3.**
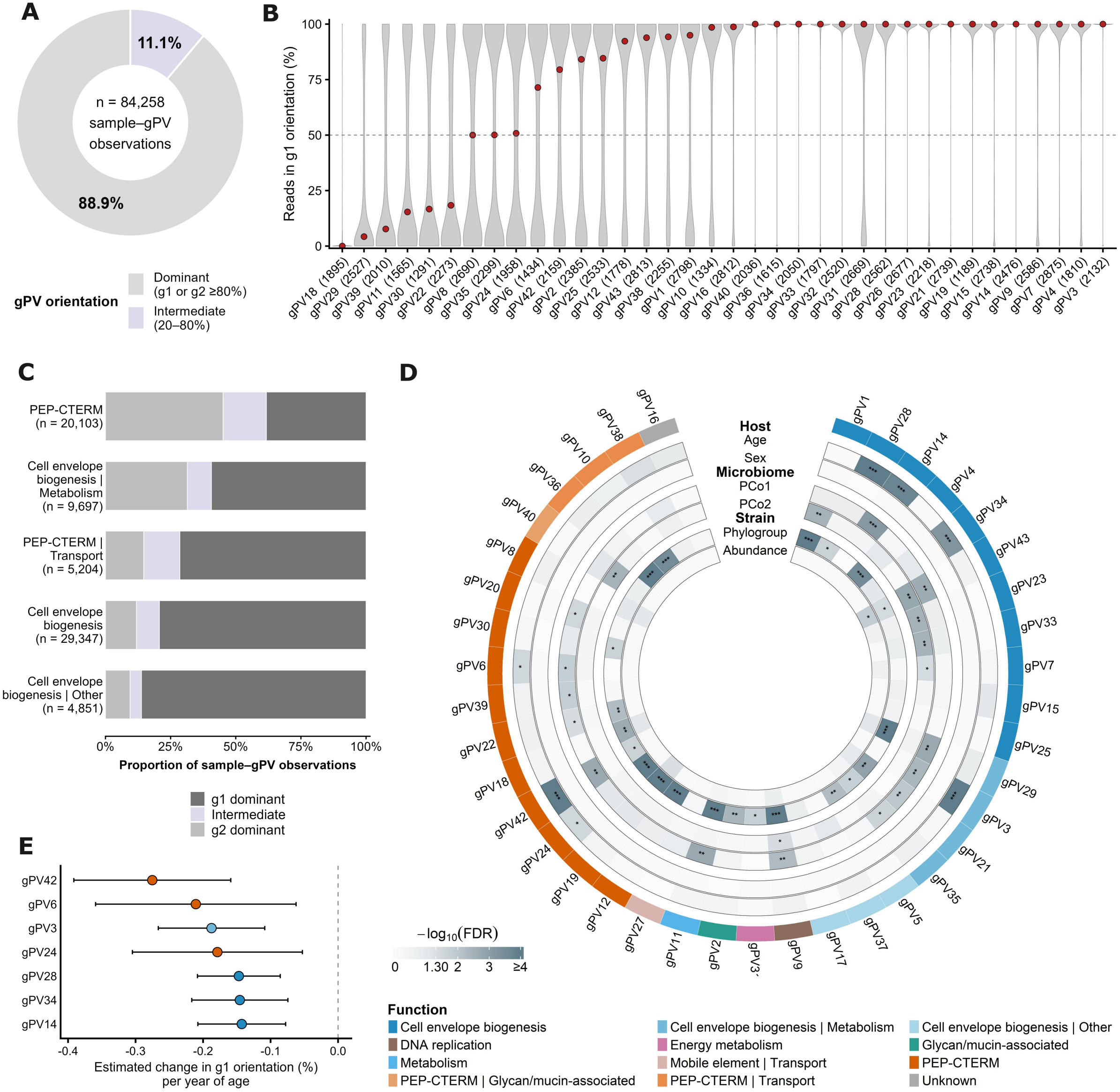
Host, microbial ecology and lineage shape phase-variable states in the human gut. **(A) Proportion of sample–gPV observations classified as dominant (g1 or g2 ≥80%) or intermediate (20–80%) states across human gut metagenomes.** The total number of sample–gPV observations is indicated in the center. **(B) Violin plots showing the distribution of g1 orientation frequencies across human samples for each gPV detected in** ≥**1,000 samples.** Red circles indicate medians. Numbers in parentheses denote the number of samples contributing to each distribution. The dashed line indicates equal representation of the two orientations (50%). gPVs are ordered by increasing median. **(C) Functional distribution of gPV orientations across the *A. muciniphila* population.** Horizontal bars show the proportion of sample–gPV pairs assigned to the g1, g2, or intermediate orientation within each functional class (top five shown). Each gPV was classified as predominantly g1 (>80%) or g2 (<20%), with intermediate representing 20-80%. Numbers in parentheses indicate the number of sample–gPV observations in each functional class. **(D) Circular heatmap showing associations between individual phase-variable loci and host, microbiome, and strain characteristics.** Phase-variable loci are arranged around the circle and grouped by functional annotation, indicated by the outer colored ring. Concentric association rings show the significance of associations with host age and sex, gut microbiome composition (PCo1 and PCo2), and *Akkermansia* strain characteristics (phylogroup and relative abundance). Each phase-variable locus was analyzed using a multivariable linear mixed-effects model including host age, host sex, gut microbiome principal coordinates (PCo1 and PCo2), *Akkermansia* phylogroup, and *Akkermansia* relative abundance. Associations for each variable represent effects adjusted for all other variables in the model. Cell color represents −log10(FDR), with darker colors indicating stronger statistical significance. Asterisks denote significance at FDR ≤ 0.05, ≤ 0.01, and ≤ 0.001 (*, **, ***, respectively). False discovery rate correction (Benjamini–Hochberg) was performed independently across phase-variable loci for each covariate. **(E) Forest plot of age-associated gPV loci.** Adjusted effect sizes (β ± 95% confidence intervals) for gPV loci significantly associated with host age (FDR < 0.05). The age range of subjects included in this analysis was 0-109 years. Effect estimates were obtained from multivariable linear mixed-effects models adjusting for host sex, *Akkermansia* phylogroup, microbiome composition (PCo1 and PCo2), and *Akkermansia* relative abundance. Points are colored according to the predicted functional class of the associated gPV shown on the right. Negative effect sizes indicate decreasing g1 orientation frequency with age. Effect sizes are expressed as adjusted percentage-point changes in g1 orientation per year of age.

We hypothesized that variation in gPV orientation across the human population reflects the combined influence of host and microbial factors. To test this, we modeled gPV orientation first against host age and sex, and then in a full multivariable model that also accounted for microbiome composition and Amuc phylogroup and abundance (**Fig. 3D; Methods; Supplementary Tables S11 and S12**). Host age, Amuc phylogroup and microbiome composition emerged as the main correlates of gPV orientation, whereas sex and Amuc abundance showed limited associations. Age was associated with 17 of 39 gPVs in the age and sex model (FDR < 0.05) and remained significant for 7 loci in the full model (ages 0-109 years). In the same model, Amuc phylogroup was associated with 21 loci and microbiome composition with 18 loci, while Amuc abundance was associated with only one. Thus, gPV orientation was associated with host-related factors, phylogroup and microbiome composition across loci.

The seven age-associated gPVs were mostly linked to PEP-CTERM and other surface-associated functions, with the g1 orientation decreasing with increasing age by 0.14 to 0.28 percentage points per year (**Fig. 3E; Supplementary Table S12**). Given the heterogeneity across the human cohorts, we repeated the analysis leaving out one study at a time. All seven loci retained the same direction with confidence intervals excluding zero, and six remained FDR-significant in at least four of five analyses (**Supplementary Fig. S12; Supplementary Table S13**).

Amuc phylogroup and microbiome composition explained additional variation in gPV orientation but do not fully account for the observed heterogeneity. Phylogroup effects were stronger than abundance effects, accounting for up to an additional 10.5% of variance in gPV orientation (gPV12; **Supplementary Fig. S13; Supplementary Table S12**). Although several gPV loci differed in prevalence between phylogroups (**Supplementary Fig. S14**), orientation remained variable within both groups (**Supplementary Fig. S15**), indicating that phylogroup is associated with, but does not determine, gPV orientation. Microbiome-associated loci were linked to both overall community structure and specific taxa. Among the 18 gPVs associated with microbiome composition (PCo1 and/or PCo2), 8 were also associated with alpha diversity (**Supplementary Fig. S16; Supplementary Table S14**), and genus-level analyses identified 74 associations involving 61 genera that remained significant after adjusting for overall composition (**Supplementary Fig. S17; Supplementary Tables S15 and S16**).

Beyond host age, sex, and microbial factors, we explored a broader set of host genetic, clinical, and environmental factors. In the 500FG cohort, for which matched host genotype and gPV data were available, GWAS identified no genome-wide significant associations between host genetic variants and individual gPV states (**Methods; Supplementary Fig. S18; Supplementary Table S17**). Associations with antibiotic exposure, delivery mode, birth-term status, infant feeding and diet were not significant after FDR correction (n = 33–1,021 across analyses; **Supplementary Figs. S19–S20; Supplementary Table S18**). A smaller number of loci showed associations with Parkinson’s disease with covariates adjustment (**Methods**; 2/39 gPVs: gPV3, n = 817 [90 PD, 727 controls], FDR = 0.009; gPV29, n = 896 [89 PD, 807 controls], FDR = 0.028; direction of the gPV3 signal was also supported by our long-read cohort, **Supplementary Fig. S21**) and country of origin (5/39 gPVs; **Supplementary Table S19**), although replications in independent cohorts will be needed for confirmation.

Together, these findings identify host age, Amuc phylogroup, and microbiome composition as major correlates of gPV configuration across human populations. Notably, several of the most robust associations involved PEP-CTERM and other predicted surface-associated functions, suggesting that closely related Amuc populations may occupy distinct functional states across and within individuals.

### Host context shapes phase-variable states independent of strain background

Because Amuc phylogroup itself differs systematically among hosts, the population-level associations above cannot distinguish host contributions from Amuc genetic background. To address this, we restricted subsequent comparisons to samples carrying the same Amuc strain (n=903 comparisons) and examined gPV shifts within individuals over time and between different hosts (**Fig. 4**). We found that gPV profiles differed substantially between hosts. Pairwise gPV-profile differences were significantly lower within the same host over time (median 10.13%) than between different hosts carrying the same strain (20.41%; linear mixed-effects model P = 1.36 × 10^−1^^5^; **Fig. 4A, Supplementary Table S20, Methods**). This pattern was also evident at the level of individual gPVs across both PEP-CTERM and cell-envelope-associated loci (**Fig. 4B**). Together, the within- versus between-host comparisons indicate that gPV configurations remain more similar within an individual than between hosts even when bacterial genetic background is held constant.

**Figure 4.**
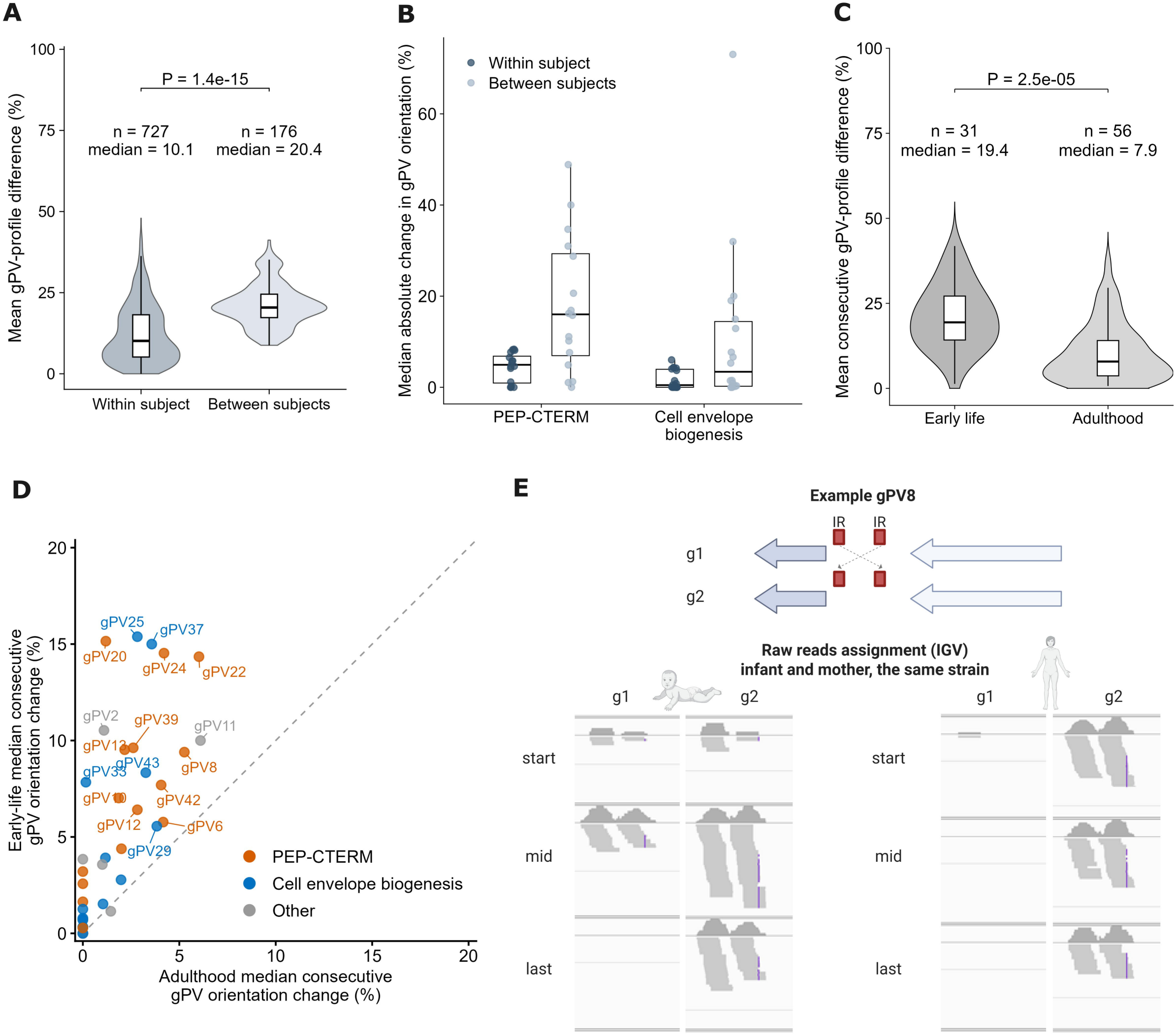
Host context shapes phase-variable states independently of strain background. **(A) Mean gPV-profile difference between samples carrying the same strain within and between hosts.** gPV-profile difference was calculated as the mean absolute difference in g1 orientation frequency across shared gPV loci between two samples. Only sample pairs sharing at least 10 detected gPVs were included. **(B) Per-gPV changes across functional classes in within-host and between-host same-strain comparisons.** Each point represents one gPV locus summarized across all relevant pairwise comparisons. For visualization, gPVs with functional annotations containing PEP-CTERM or cell envelope biogenesis were pooled into the PEP-CTERM and cell envelope biogenesis classes, respectively. **(C) Subject-level consecutive gPV changes within the same strain**. Each point represents one longitudinal subject, summarized as the mean absolute gPV-profile difference across all consecutive same-strain sample pairs. Early-life (<3 years) and adult (≥18 years) subjects were compared using a linear model adjusted for total follow-up duration and the number of consecutive sample pairs. **(D) Per-gPV changes in early-life and adult subjects.** Each point represents one gPV, summarized across all consecutive same-strain longitudinal comparisons. The x-axis and y-axis show the median consecutive gPV orientation change in adult and early-life subjects, respectively. Points above the diagonal indicate gPVs showing greater orientation changes during early life than adulthood. PEP-CTERM and cell envelope biogenesis loci are highlighted, and gPVs with an early-life median >5% are labeled. **(E) Representative example of longitudinal gPV changes within a family.** The upper panel shows the genomic organization of the selected gPV locus and its neighboring genes. The lower panels show short-read alignments mapped to the two reference genotypes (g1 and g2). Three approximately matched longitudinal timepoints spanning ∼1 year were available for both the infant and mother and are shown as the beginning, middle, and end of the study. Infant samples are displayed on the left and maternal samples on the right. The infant shows greater changes in gPV orientation, while the maternal strain remains comparatively stable over the same period. Mismatched bases are not shown for clarity.

We next assessed the impact of age in within-host gPV remodeling by comparing consecutive same-strain longitudinal samples from 87 subjects, grouped into early life (younger than 3 years) and adulthood (18 years or older). Early-life subjects showed significantly greater consecutive gPV remodeling than adults, with a median of 19.42% versus 7.89%. This difference remained significant in a linear model adjusted for follow-up duration and sampling density (P = 2.51 × 10^⁻5^; **Fig. 4C; Supplementary Tables S20 and S21; Supplementary Fig. S22**). The association also remained significant after additional adjustment for Amuc coverage (P = 3.40 × 10^-4^; **Supplementary Table S20**). At the individual-locus level, elevated median shifts in early life were observed across multiple gPVs, including PEP-CTERM and cell-envelope-associated functions (**Fig. 4D**). An illustrative longitudinal example at a PEP-CTERM associated locus (Amuc_0789) showed a modest fluctuation in the infant, while the corresponding maternal profile remained comparatively stable over time (**Fig. 4E)**.

Additionally, among the four individuals with samples available from multiple gastrointestinal (GI) sites (up to five samples per subject), gPV configurations were generally similar across sites, suggesting that at a given timepoint Amuc may display similar gPV profiles across different regions of the GI tract and feces (**Supplementary Fig. S23**).

Together, these analyses indicate that the host context shapes gPV configurations independent of bacterial strain background, with the same Amuc strain showing different phase-variable profiles across individuals and greater remodeling during early life. As this within-strain heterogeneity involves genes encoding host-facing functions, these findings suggest that genetically similar *Akkermansia* populations may differ in their functional interactions with the host.

### Host-associated selection shapes phase-variable states during *in vivo* colonization

We next asked whether the host colonization actively selects for specific gPV states by performing mouse colonization experiments with Amuc MucT and its isogenic variants. Inversion orientations frequently differed between the administered inoculum and populations recovered from colonized animals, with multiple loci changing substantially (**Fig. 5A**, **Supplementary Fig. S24**). These findings indicate that gPV configurations are not simply maintained from the inoculum but are selected in mice. Consistent with observations from human cohorts, gPV configurations remained largely stable across GI tract (**Fig. 5A**).

**Figure 5.**
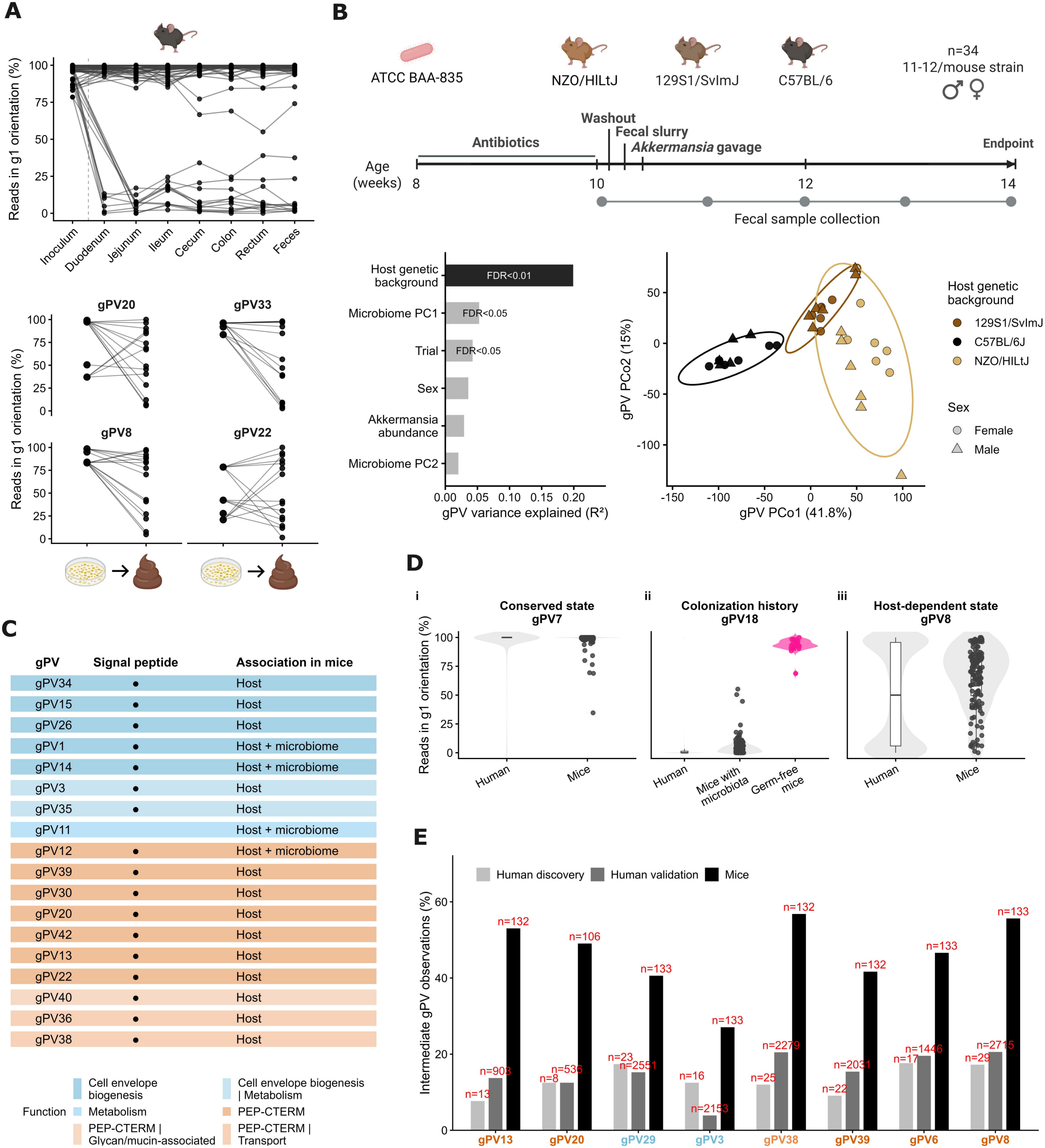
Host-associated selection shapes phase-variable states during *in vivo* colonization. **(A) Representative gPVs showing changes in orientation following mouse colonization.** The upper panel shows gPV orientation trajectories along the gastrointestinal tract of C57BL/6 mice (n=2) following inoculation. Six sections spanning the small and large intestine were analyzed from tissue samples, together with matched fecal samples. Each line represents one gPV, with data from two mice shown collectively. Bottom panels show four representative gPVs and their changes in g1 orientation relative to the inoculum following mouse colonization. Lines connect the inoculum orientation state with the corresponding states recovered from colonized animals. Data from multiple independent mouse experiments in which the exact gavaged inoculum was sequenced were pooled for this representation (n=15 mice). **(B) Effects of host context on global gPV configuration in mice colonized with the same strain.** The upper panel shows a schematic overview of the experimental design. The bottom-left panel shows the variance in global gPV configuration explained (PERMANOVA R²) by host genetic background, microbiome composition (PCo1 and PCo2), experimental trial, sex, and *Akkermansia* relative abundance. The right panel shows a principal coordinate analysis of global gPV states colored by host genetic background shows clustering by mouse strain. **(C) Functional classes of gPVs associated with mouse genetic background.** Overview of significant gPV loci identified in the mouse genetic background analysis. **(D) Representative gPV orientation patterns across human and mouse datasets.** All panels integrate long-read data from the human discovery cohort with data pooled across multiple independent mouse experiments. (i) Conserved state (gPV7), showing similar predominant orientations in humans and mice. (ii) Colonization history (gPV18), comparing humans, mice with prior microbiota, and germ-free mice. (iii) Host-dependent state (gPV8), showing different gPV orientation patterns in humans and mice. **(E) Proportion of intermediate gPV observations across human discovery, human validation, and mouse datasets for selected host-dependent gPV loci.** Numbers above bars indicate the number of observations included for each gPV and dataset. The eight gPVs with the largest difference between the human validation and mouse datasets are shown.

Based on these findings and gPV variability in humans, we hypothesized that host genetic background influences how gPVs are selected (**Methods**). To test this, we pretreated mice from three genetic backgrounds (C57BL/6J, 129S1/SvImJ and NZO/HlLtJ), including both sexes, with an antibiotic cocktail to deplete the endogenous microbiota, then gavaged them with Amuc MucT and *Akkermansia*-free mouse fecal slurry (**Methods**), providing each genetically diverse mouse with similar microbes. The experiment was repeated twice (Trial 1 and Trial 2), each with a different source of *Akkermansia*-free stool (**Methods**). Analysis of the final sampling timepoint from each animal identified host genetic background as the strongest correlate of global gPV structure (PERMANOVA R² = 0.20, FDR = 0.006; **Fig. 5B, Supplementary Table S22**). Microbiome composition explained additional variation (PCo1 R² = 0.053, FDR = 0.012; trial R² = 0.043, FDR = 0.024; **Supplementary Fig. S25**), whereas sex showed no significant effect after multiple-testing correction (R² = 0.036, FDR = 0.056). At the individual-locus level, 18/35 tested gPVs were associated with host genotype after FDR correction (**Supplementary Table S23; Supplementary Fig. S26**). Significant host-associated loci were dominated by PEP-CTERM and cell-envelope biogenesis functions, with 17/18 loci classified as surface-associated (**Fig. 5C**), paralleling the functional classes observed in human populations.

We next asked whether the gPV states selected in mice resemble those observed in humans, and whether microbiota exposure influences them. To test this, we compared the mouse datasets, which include germ-free mice and mice with a resident microbiota, with the human discovery and validation cohorts (**Fig. 5D**). Some loci maintained similar predominant orientations across humans and mice, whereas others differed markedly between experimental settings. The clearest example was gPV18, which shifted in orientation in germ-free mice compared with both humans and mice with a microbiota, providing evidence that microbiota exposure can influence which state is selected (**Fig. 5D**). Several loci that showed strongly dominant orientation states in humans exhibited substantially greater proportions of intermediate orientations in mice (**Figs. 5D,E**). Across loci, intermediate orientations were more frequent in mice than in the human discovery (19.5% vs 7.3%, P = 5.7 × 10) and validation (median 19.5% vs 11.7%, paired Wilcoxon signed-rank test, P = 0.0012) datasets (**Fig. 5E, Supplementary Table S24**). Strong orientation preferences observed in humans are therefore not always maintained in mice, consistent with host-dependent differences in the selection of gPV states. Similar to our findings in humans, no reproducible diet-associated shifts were observed across additional experimental mouse datasets, although whether other dietary exposures influence gPV configuration remains to be determined (**Supplementary Figs. S27 and S28**).

Collectively, these experiments support a model in which host context shapes *Akkermansia* gPV configurations *in vivo*. The recurrent involvement of cell surface components, together with context-dependent selection of specific gPV states suggests that phase variation may both facilitate bacterial adaptation to individual host environments and modulate the resulting bacteria–host interaction.

### Phase-variable *Akkermansia* proteins modulate epithelial host responses

The extensive variation in gPV states observed across human Amuc populations and experimental models raised the question of whether this heterogeneity could alter interactions with the host. To address this, we selected three PEP-CTERM proteins, Amuc_0688, Amuc_0991, and Amuc_1333, from broadly conserved gPV loci that showed variable orientations across host contexts and whose orientations correlated with gene expression. Purified recombinant forms of these proteins were then tested in intestinal epithelial cells (**Fig. 6A**, **Methods**). Amuc_0688 was first screened across a range of concentrations in Caco-2 and HT-29 cells, with targeted assays identifying epithelial responses that included increased IL-8 secretion in both cell models (**Fig. 6B**). We subsequently performed exploratory transcriptomic profiling of Caco-2 cells at 1 and 5 µg/mL to characterize the response in greater depth. The 1 µg/mL dose was then used for comparative transcriptomic profiling of all three proteins in HT-29 cells.

**Figure 6.**
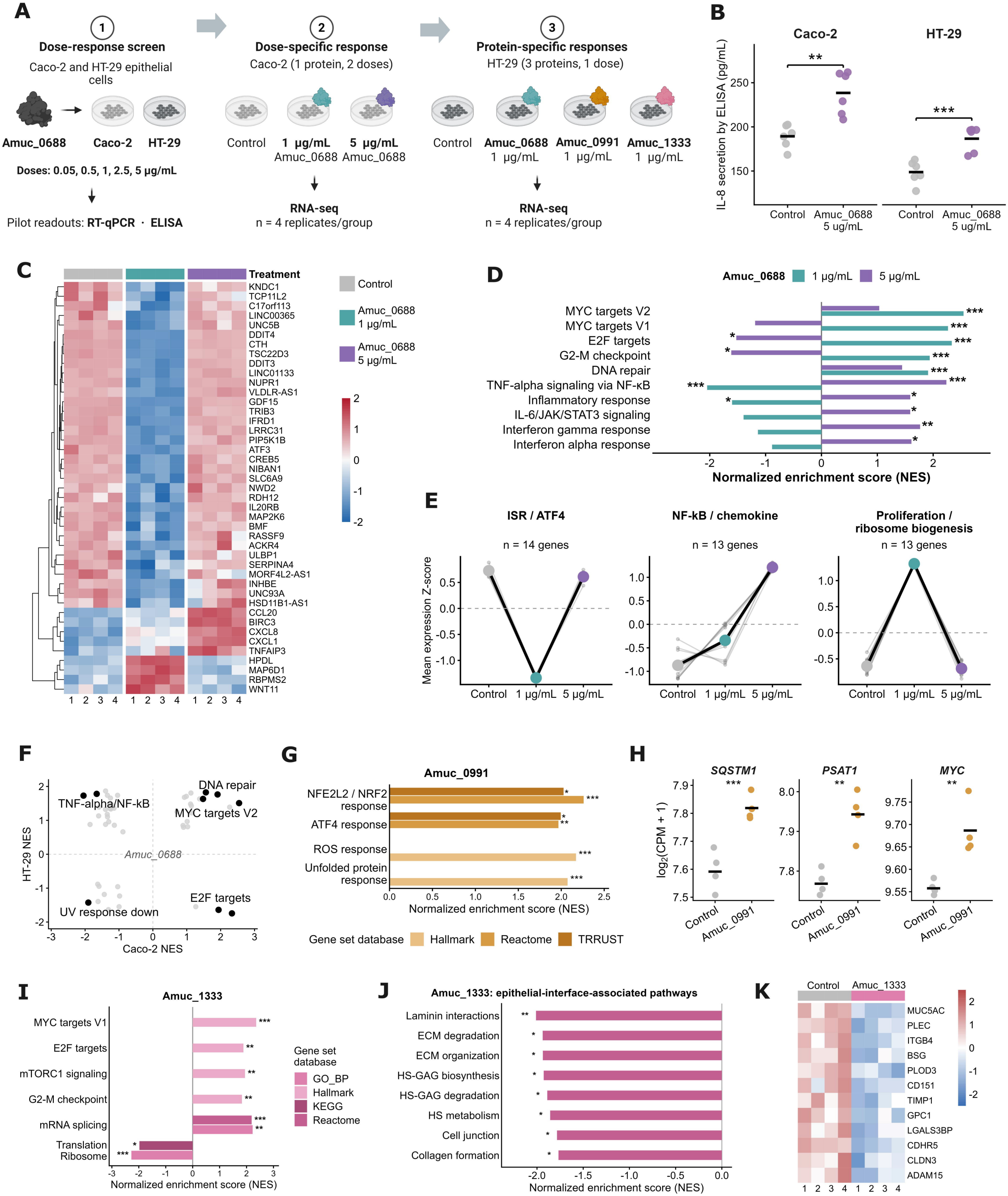
Phase-variable *Akkermansia* proteins modulate epithelial host responses. **(A) Experimental strategy for functional characterization of selected phase-variable *A. muciniphila* proteins.** Amuc_0688 was first evaluated across a range of concentrations in Caco-2 and HT-29 epithelial cells, followed by dose-dependent RNA-seq analysis in Caco-2 cells. Protein-specific responses were then examined in HT-29 cells treated with Amuc_0688, Amuc_0991 or Amuc_1333. **(B) IL-8 secretion by Caco-2 and HT-29 cells following treatment with Amuc_0688 (5 µg/mL), measured by ELISA.** Points represent individual replicates (n = 6 per condition), and horizontal lines indicate means. Statistical significance was assessed separately for each cell line using two-sided Welch’s t-tests. **P < 0.01, ***P < 0.001. **(C) Heatmap of the top differentially expressed genes across Caco-2 samples following Amuc_0688 exposure.** Genes were selected from those significantly differentially expressed (FDR < 0.05) in either the 1 or 5 µg/mL treatment relative to control and ranked by the largest absolute log₂ fold change observed across the two comparisons. Expression values are shown as row Z-scores of log₂(CPM + 1)-transformed expression; columns represent individual replicates (n = 4 per group). **(D)** Hallmark gene-set enrichment analysis (GSEA) of Caco-2 transcriptional responses to **1 and 5 µg/mL Amuc_0688, each independently compared with control.** Bars show normalized enrichment scores (NES) for 10 representative pathways with significant enrichment in at least one treatment. Positive and negative NES indicate enrichment toward up- and downregulated genes, respectively. Asterisks indicate FDR-adjusted significance (*FDR < 0.05, **FDR < 0.01, ***FDR < 0.001). **(E) Expression trajectories of ISR/ATF4, NF-**κ**B/chemokine, and proliferation/ribosome-biogenesis gene modules following Amuc_0688 exposure.** Expression was standardized for each gene across samples. Thin gray lines represent mean expression Z-scores for individual genes within each treatment, and black lines represent the mean trajectory across genes in each module; colored points indicate treatment-group module means. Module sizes are indicated above each panel. **(F) Hallmark GSEA comparison between Caco-2 and HT-29 cells treated with Amuc_0688 (1 µg/mL).** Black points indicate pathways significantly enriched in both cell lines (FDR < 0.05); grey points indicate all other Hallmark pathways. **(G) GSEA of the HT-29 transcriptional response to Amuc_0991 relative to control.** Representative significantly enriched pathways and transcriptional programs are shown from Hallmark, Reactome, and TRRUST gene-set databases. Bars indicate normalized enrichment scores (NES); positive and negative values indicate enrichment toward up- and downregulated genes, respectively. Asterisks indicate FDR-adjusted significance (*FDR < 0.05, **FDR < 0.01, ***FDR < 0.001). **(H) Replicate-level expression of selected Amuc_0991-responsive genes in HT-29 cells.** Expression of SQSTM1, PSAT1, and MYC is shown for cells treated with Amuc_0991 (1 µg/mL) and control cells. Points represent individual biological replicates (n = 4); black lines indicate group means. Expression is shown as log₂(CPM + 1). Asterisks indicate FDR-adjusted significance (*FDR < 0.05, **FDR < 0.01, ***FDR < 0.001). **(I) GSEA of the HT-29 transcriptional response to Amuc_1333 relative to control.** Representative significantly enriched pathways are shown from Hallmark, GO Biological Process, Reactome, and KEGG gene-set databases. Bars indicate normalized enrichment scores (NES); positive and negative values indicate enrichment toward up- and downregulated genes, respectively. Asterisks indicate FDR-adjusted significance (*FDR < 0.05, **FDR < 0.01, ***FDR < 0.001). **(J) GSEA of the HT-29 transcriptional response to Amuc_1333 relative to control.** Representative significantly enriched Reactome pathways related to the epithelial interface are shown. Bars indicate normalized enrichment scores (NES); positive and negative values indicate enrichment toward up- and downregulated genes, respectively. All pathways shown were significantly enriched at FDR < 0.05. ECM, extracellular matrix; HS, heparan sulfate; GAG, glycosaminoglycan. **(K) Heatmap showing replicate-level expression of selected epithelial-interface-associated genes in HT-29 cells following Amuc_1333 treatment (1 µg/mL; n = 4 replicates per group).** Selected genes include mucus-, junction-, extracellular-matrix- and cell-surface-associated genes. Expression values are displayed as row Z-scores, with genes ordered by increasing FDR from the Amuc_1333-versus-control differential-expression analysis.

Amuc_0688 induced a transcriptional response in Caco-2 cells (**Figs. 6C-E**). RNA-seq revealed coordinated transcriptional changes across replicates and confirmed induction of CXCL8, particularly at 5 µg/mL, consistent with the IL-8 secretion detected by ELISA (**Figs. 6B,C**). Targeted RT-qPCR further supported the direction of the CXCL8 responses (**Supplementary Fig. S29**). Amuc_0688 also induced transcriptional responses in HT-29 cells, with a subset of responses conserved between the two epithelial models (**Fig. 6F and Supplementary Fig. S30**). This agreement across independent assays and epithelial models supports the biological activity of recombinant Amuc_0688 in modulating host epithelial responses.

The transcriptional response to Amuc_0688 differed between the two concentrations examined (**Fig. 6C-E and Supplementary Fig. S29**). At 1 µg/mL, Amuc_0688 induced broad transcriptional remodeling, with positive enrichment of MYC, E2F and G2-M programs and reduced ISR/ATF4-associated expression. At 5 µg/mL, much of this pattern was attenuated, and NF-κB and chemokine-associated responses increased, consistent with higher CXCL8 expression (**Fig. 6D,E**). Thus, the lower dose was associated mainly with cell-cycle and growth-associated transcriptional programs and reduced stress-response signatures, while the higher dose was associated mainly with chemokine and innate immune-associated signatures.

We next investigated whether two additional proteins regulated by highly variable gPV loci affected distinct epithelial programs. In HT-29 cells, recombinant Amuc_0991 and Amuc_1333 each induced transcriptional changes associated with distinct biological programs (**Fig. 6G–K and Supplementary Fig. S31**). Amuc_0991 was predominantly associated with stress/redox-related responses, including enrichment of NRF2/NFE2L2-, ATF4-, reactive-oxygen-species- and unfolded-protein-response programs (**Figs. 6G,H**). In contrast, Amuc_1333 produced a broader transcriptional response and showed particularly coordinated negative enrichment of epithelial-interface-associated programs, including cell-junction, extracellular-matrix, laminin-interaction and heparan-sulfate pathways (**Fig. 6I–K**). This epithelial-interface-associated signature was largely absent following Amuc_0688 or Amuc_0991 treatment (**Supplementary Fig. S31**).

Together, these experiments establish that recombinant forms of the three proteins regulated by highly variable Amuc gPV loci can induce distinct transcriptional responses in human intestinal epithelial cell models, involving proliferative, inflammatory, stress/redox, cell-cycle and epithelial-interface-associated programs. Thus, the host-associated variation in gPV states observed in humans and experimental models may be functionally consequential: by altering the expression of host-facing proteins, gPV could diversify Amuc–host interactions even within a single strain.

## DISCUSSION

Here, we demonstrate that phase variation represents a major source of within-strain regulatory heterogeneity in *Akkermansia*, particularly *A. muciniphila* (Amuc). Conserved genomic inversions generate alternative gPV orientations that appear subject to strong and reproducible selection during host colonization. A single strain can display different gPV configurations across individuals or over time, indicating that persistence of the same strain does not necessarily imply persistence of the same functional state. Together with our characterization of selected phase-variable proteins, our findings suggest that reversible genomic variation can contribute to differences in Amuc–host interactions beyond strain identity, extending the increasingly strain-resolved view of the human microbiome to the level of individual invertons.

Invertible promoters are widespread among host-associated gut bacteria and have previously been identified in *Akkermansia*^29,38,42,43^. The comprehensive characterization of Amuc gPV loci in this study suggests that this heterogeneity is particularly relevant at the Amuc surface. Many gPV loci are conserved across strains and disproportionately affect particular surface-associated functional groups. In particular, PEP-CTERM domain-containing proteins, the most prominent group among highly variable gPV loci, are associated with protein sorting and cell-surface localization and have previously shown growth-condition-dependent protein detection in Amuc^45^. Our findings identify gPV as one mechanism regulating members of this protein family.

In contrast to *Bacteroides*, where intragenic phase-variable inversions are common^38,41^, most Amuc gPV loci identified here occur in intergenic regions suggesting a predominant role in regulating gene expression rather than directly altering protein-coding sequences. However, both organisms have been reported to exhibit phase-variable regulation of capsular polysaccharides^40,43^. Notably, several well-characterized host-interacting proteins, including Amuc_1100^5^, were not phase-variable through genomic inversions in our analyses, suggesting that this mechanism diversifies a particular subset of the Amuc–host interface rather than representing a general feature of host-interacting functions. Put in the context of the high genomic stability and low mutation rates reported for Amuc during prolonged cultivation^46^, reversible gPV could provide an alternative mechanism for short-term adaptation of Amuc.

The presence of a reversible inversion did not imply that alternative gPV orientations were maintained at similar frequencies *in vivo*. Individual gPV loci ranged from structured but highly variable to strongly biased toward one orientation, with adhesin Amuc_1620^47^, for example, found almost exclusively in the g1 orientation in human metagenomes despite carrying an invertible promoter. The contrast suggests that individual phase-variable functions experience substantially different selective pressures during human colonization. Environment-dependent selection of gPVs has previously been demonstrated in other gut bacteria under different gut conditions, including antibiotic exposure, intestinal inflammation, and bacteriophage pressure^29,39,41^, suggesting that reversible promoter orientation provides a broader mechanism of adaptation to changing gut environments.

Within human populations, gPV selection patterns appear to reflect both the individual host context, including the associated microbiome, and Amuc genetic background. The strong phylogroup associations indicate that Amuc genetic background influences gPV orientation, but comparisons restricted to the same strain further showed an important contribution of the host context with gPV orientations being more similar within the same individual over time than between different individuals carrying the same strain. This suggests that each host may select a characteristic gPV configuration from the variation available within a given bacterial background. This is consistent with growing evidence that host environments and exposures can shape within-strain adaptation of gut bacteria^29,39,41,48^.

Greater gPV dynamics observed during early life (0-3 years) suggest that selection of gPV orientations differs across the human lifespan. Given that many of these gPVs regulate surface-associated and host interactions^49–51^, this raises the possibility that phase variation may contribute to Amuc interactions with the developing gut environment. Whether gPVs simply respond to dynamic changes during early life, such as microbiome assembly, host development, and changing nutritional exposures^52^, or also contribute to early host–microbe interactions remains to be determined.

Several Amuc proteins have been shown to directly affect host responses^3,5–9^, but the impact of host-interacting proteins encoded by phase-variable loci remains largely unexplored. We focused on three representatives of the PEP-CTERM family and found that all three proteins induced human epithelial responses, with distinct patterns across the tested proteins. Phase-variable regulation of their expression may thus provide a mechanism through which different gPV configurations translate into functional impacts on host cells between otherwise genetically similar Amuc populations.

Amuc_0688 provides a particularly interesting example of this potential connection. Previous work demonstrated adaptive immune recognition of a peptide derived from Amuc_0688 during Amuc colonization, independently establishing this protein as a molecule recognized by the host immune system^53^. Our results further show that Amuc_0688 induces reproducible responses in human epithelial cells, supported across independent assays and epithelial cell models. Notably, the transcriptional response differed between the two doses tested, suggesting that the level of protein exposure may influence which host pathways are engaged, although other sources of experimental variation cannot be excluded. Together, these findings raise the possibility that gPV orientation may modulate host exposure to Amuc_0688 and consequently alter the host response.

Our findings have practical implications for Amuc-based therapeutics. For live bacterial preparations, host-associated selection (including microbiome-associated factors) may drive the same administered strain toward different gPV configurations, potentially contributing to variation in biological effects across individuals. Recent work in a mouse model of colitis showed that the efficacy of a probiotic consortium depended on the composition of the resident microbiome^54^, further highlighting the role of the host environment in responsiveness to probiotics. Phase variation may provide another explanation for why the same bacterial strain can have different effects in different gut environments. For non-live preparations and products derived from bacterial components (postbiotics), the gPV configuration established during manufacturing could influence which host-facing molecules are present in the final product. Current approaches to microbiome-based therapeutics^55^, largely defined by strain identity, manufacturing process and dose, may need to consider within-strain regulatory state as an additional variable.

These findings also affect how functional experiments are interpreted. gPV orientations observed in the human gut were often not maintained during cultivation, with changes occurring in both directions: during strain isolation from human feces and during mouse colonization. Some phase-variable genes may be beneficial during host colonization but impose a fitness cost under culture conditions. Thus, cultured isolates may not reproduce the gPV configuration present in the host, complicating the connection between phenotypes observed in culture and activity *in vivo*. More broadly, these findings have implications for how functional variation within the microbiome is defined. Microbiome studies increasingly resolve bacterial populations at the strain level, but different gPV configurations may alter the expression of host-interacting molecules without changes in gene content. For Amuc, this means that the presence and abundance of a specific strain in the human gut may be insufficient to predict its functional consequences^48,54^.

This study has several limitations. First, our analyses integrate heterogeneous human cohorts and, although we accounted for major covariates and potential confounders, some factors could not be adequately incorporated because of their uneven representation across studies. Therefore, the associations remain observational, as the contributions of age, microbiome composition, and other host-associated factors cannot be fully separated in human populations. Second, the recombinant proteins used for functional experiments were produced in *E. coli* and may not fully reproduce their native presentation and maturation by Amuc. These experiments establish the activity of the purified Amuc protein sequences, but do not capture potential effects of native processing, post-translational modification or presentation at the bacterial surface. Third, although our functional experiments demonstrate that proteins encoded by highly phase-variable loci can affect host cells, the mechanistic link between alternative gPV orientations and host phenotypes remains to be established. Finally, we focused on genomic phase variation, but genomic inversions may not be the only mechanism contributing to reversible within-strain heterogeneity in Amuc. For example, we also identified epigenetically distinct populations that were differentially selected during host colonization (**Supplementary Fig. S10**). Epigenetic regulation of surface-associated functions, including adhesins and pili, has been described in other bacteria through mechanisms involving competitive binding at regulatory sites^32,56^, raising the possibility that related mechanisms provide an additional source of reversible regulation in Amuc. Defining how these additional layers regulate Amuc–host interactions is an important direction for future work.

In summary, our findings establish phase variation as an important source of reversible functional heterogeneity within Amuc strains. By altering the expression of host-interacting molecules, gPV may allow the same strain to interact differently with different hosts. This within-strain plasticity may help explain why genetically identical bacterial populations can have different biological effects across individuals or over time. More broadly, accounting for reversible functional variation may be important for translating strain-resolved microbiome research into more predictable microbiome-based interventions.

## METHODS

### Sample and strain collection

#### Human and mouse samples

Samples referred to as *in vivo* comprised a collection of human fecal samples originating from multiple cohorts referred to as the human discovery cohort (ECAM study^44^, FMT study in individuals with IBD^57^, cancer cohort (unpublished), and patients with Parkinson’s disease (unpublished)), and mouse fecal contents, cecal contents, and gastrointestinal (GI) tissues. Details of individual samples and cohorts are provided in **Supplementary Table S1**. Human sample collection and use were performed under the corresponding Institutional Review Board-approved protocols. Prior to data deposition, reads potentially of human origin were removed using the NCBI Human Read Removal Tool (HRRT; Human Scrubber; database version 20260706v2). All animal experiments were conducted under protocols approved by the Institutional Animal Care and Use Committee of Rutgers University (New Jersey, USA) and Duke University (North Carolina, USA).

Mouse samples originated from C57BL/6 mice maintained under germ-free or conventional conditions, as well as conventional 129S1/SvImJ and NZO/HlLtJ mice. Experimental designs and sample collection schemes for the controlled mouse experiments are described below. All collected samples were stored at −80 °C until further processing.

#### Controlled mouse experiments

Different controlled mouse experimental designs were used to examine genomic phase variation (gPV) orientation *in vivo*.

To investigate the stability along the GI tract after colonization, 12-week-old male germ-free C57BL/6 mice were administered the commercially available Glucose Control probiotic formulation (Pendulum Therapeutics), containing the *A. muciniphila* (Amuc) strain WB-STR-0001. Mice received the probiotic daily for five consecutive days and were sacrificed two days after the final administration. Samples were collected from multiple GI sites; luminal contents were gently removed without washing the tissues to preserve loosely mucosa-associated Amuc populations. The probiotic formulation used for administration was used as the corresponding inoculum reference for comparison with the recovered *in vivo* populations.

The effect of host genetic background on gPV orientation was examined in two independent trials in C57BL/6J, 129S1/SvImJ and NZO/HlLtJ mice obtained from The Jackson Laboratory. In total (both trials), 11-12 animals per genetic background were used, with approximately equal numbers of female and male mice. Eight-week-old mice received broad-spectrum antibiotic treatment for two weeks, followed by an approximately 48 h washout period and oral gavage with an *Akkermansia*-negative fecal slurry prepared from conventional C57BL/6 donor mice. The two trials used fecal slurries derived from different donor mice, providing different background microbiota. On day 2 following fecal slurry administration, mice were colonized by oral gavage with a laboratory variant of the Amuc type strain ATCC BAA-835 (MucT). In Trial 1, fecal samples selected for long-read gPV profiling were collected on days 3, 12 and 24 after colonization. Trial 2 followed the same experimental framework with an extended sampling period up to day 30. All three Trial 1 timepoints were used to examine longitudinal gPV trajectories, while analyses of host genetic background used only the final sampling timepoint from each animal in each trial.

gPV dynamics were additionally examined in two diet experiments. In a longitudinal diet experiment, C57BL/6J mice with native microbiota and no prior antibiotic treatment or microbiota transplantation were maintained on a low-fat diet (LFD; PicoLab 5080, LabDiet; 9% kcal from fat) until 6 weeks of age, after which animals either remained on LFD or were switched to a high-fat diet (HFD; D12451, Research Diets; 45% kcal from fat) for 5 weeks. A total of 16 fecal samples from 8 mice were analyzed, comprising paired samples collected at week 6 (baseline) and week 11. In a separate diet-switch experiment, two 3-week-old male C57BL/6J mice followed sequential LFD–HFD–LFD or HFD–LFD–HFD regimens. These mice underwent antibiotic treatment with vancomycin (0.5 g/L), ampicillin (1 g/L), neomycin (1 g/L) and metronidazole (1 g/L), followed by colonization with a complex microbiota (hCom2-derived^58^) and Amuc before the dietary interventions. In this particular experiment, colonization with the introduced Amuc strain was not successful, and the same native *Akkermansia* strain was detected across longitudinal timepoints. Given stable colonization, these samples were suitable and used to assess within-strain gPV dynamics across the dietary interventions.

gPV dynamics were further examined in two subpopulation-selection experiments using Amuc populations enriched for alternative colony phenotypes (A1 and A2). The A1 and A2 phenotypes occurred spontaneously during culture, and populations enriched for each phenotype were obtained by serial passage of the respective colony types. In a pilot experiment, two 3-week-old germ-free C57BL/6J mice were each inoculated with either an A1- or A2-enriched population by oral gavage on two consecutive days and sampled approximately five days after the first inoculation. In a second experiment, six conventional 4-week-old C57BL/6J mice of both sexes received broad-spectrum antibiotic treatment as described above for one week, followed by inoculation with a complex microbiota and either the A1- or A2-enriched Amuc population. The complex microbiota was administered on three consecutive days and Amuc on five consecutive days, with longitudinal fecal sampling followed by terminal collection of GI contents approximately three weeks after the last inoculation.

For the diet-switch and subpopulation-selection experiments, unless otherwise specified, Amuc inocula were prepared from colonies grown on agar, resuspended in phosphate-buffered saline (PBS) containing 15% glycerol, stored at −80 °C and, at the time of the experiment, administered by oral gavage at approximately 10^9 CFU/ml, with equivalent inoculum concentrations used across comparison groups within each experiment. Amuc strain WB-STR-0001 (details provided below) was used unless otherwise indicated.

#### Cultured strains

The *in vitro* sample collection comprised *Akkermansia* strains isolated from the human samples described above, the Amuc type strain MucT, and the Amuc strain WB-STR-0001, isolated from a commercially available probiotic product (Glucose Control, Pendulum Therapeutics), which was genomically identified as a variant of MucT (used in this study as a reference assembly, **Supplementary Table S25**). Details of strain origin and experimental use are provided in **Supplementary Table S1**.

Isolation of *Akkermansia* spp. from fecal samples was based on the workflow described by Becken et al.^27^, with modifications to the culture media to improve recovery of fastidious bacteria. All operations were performed under anaerobic conditions in a type C anaerobic chamber (5% CO2, 5% H2, and 90% N2; Coy Laboratory Products). Fecal samples (∼20 mg) were initially enriched in modified mucin medium (MMM), based on the mucin medium described by Derrien et al.^59^ and supplemented with 0.5 mM L-cysteine. Cultures were incubated anaerobically for 72 h and subsequently passaged three times in the same medium by transferring 100 µl of the preceding culture followed by 72 h incubation. After enrichment, serial dilutions of the cultures were plated onto Brain Heart Infusion agar (BHI, Gibco) supplemented with 0.25% (v/v) porcine gastric mucin (Sigma-Aldrich), the same vitamin solution used in MMM, and 0.5 mM L-cysteine, and incubated anaerobically for up to 96 h. Colonies were inspected every 24 h, and up to five representatives of distinct colony morphologies appearing after 48 h were selected for isolation and identification using *Akkermansia*-specific 16S rRNA gene primers (forward, 5′-GGCGGGTTCCTGGACATTAA -3′ (this study); reverse, 5′-CCTTGCGGTTGGCTTCAGAT -3′^60^). Stocks of pure *in vitro* cultures were prepared in oxygen-reduced BHI+mucin containing 20% (v/v) glycerol and stored at -80°C.

Following isolation, strains were cultured under the conditions required for individual experiments, predominantly in BHIM+mucin, either as broth or agar. Additional experiments used mucin medium or synthetic medium as previously described^5,59^. All cultures were maintained under the anaerobic conditions described above.

### Nucleic acid extraction and sequencing

#### DNA extraction

DNA from most fecal contents was extracted using the QIAamp PowerFecal Pro DNA Kit (Qiagen), and DNA from fecal and cecal samples collected in the mouse genetic background experiment was extracted using the DNeasy PowerSoil Pro Kit (Qiagen). DNA from isolates and cultured experiments was extracted using the DNeasy Blood & Tissue Kit (Qiagen), according to the manufacturers’ instructions. GI tissue samples were pre-processed using adapted version of the Microbial Enrichment Method (MEM)^61^, and DNA was subsequently extracted with the DNeasy Blood & Tissue Kit (Qiagen).

For MEM, tissue samples were homogenized with 1.4-mm ceramic beads (Qiagen) using Retsch MM 400 Mixer Mill (at 5Hz s/min for small intestine fragments and 8Hz s/min for large intestine) to preferentially lyse host cells while maintaining bacterial cells intact. As described in the original MEM protocol, Benzonase Nuclease HC (Fisher Scientific) and Proteinase K (Qiagen) were subsequently used to remove released host nucleic acids and proteins. DNA concentrations were measured using a Qubit fluorometer (Thermo Fisher Scientific) with the Qubit dsDNA HS Assay Kit. Extracted DNA was stored at −20°C until further processing.

#### Long-read library preparation

All in-house DNA samples were prepared for long-read sequencing. Most samples were processed using the mEnrich-seq protocol as previously described^62^ (**Supplementary Table S1**), with minor modifications. The methylation-sensitive restriction enzyme XapI (Fisher Scientific, with compatible Tango Buffer) was used, which recognizes RAATTY, whose adenine is predominantly methylated (RA6mATTY) in *Akkermansia*^39,62^. The reactions were incubated for 30 min at 37 °C.

Following restriction digestion, DNA was size-selected, targeting molecules of approximately ≥3 kb. For most samples, size selection was performed by gel purification using the NucleoSpin Gel and PCR Clean-up Kit (Macherey-Nagel).

For *in vivo* samples, mEnrich-seq was used to enrich target bacterial DNA from microbiome samples and to enable assessment of XapI-associated patterns. We also applied the same restriction enzyme treatment to DNA extracted from pure and mixed *in vitro* cultures, enabling direct comparison of XapI-associated patterns between *in vitro* and *in vivo Akkermansia* sequencing datasets.

The published mEnrich-seq protocol was adjusted according to the DNA extraction method and DNA yield at different stages of library preparation. Initial DNA input ranged from 500 ng to 1 µg, depending on sample availability. For GI-tissue preparations, which had relatively low initial DNA concentrations, size selection was performed using BluePippin (Sage Science, Inc.) instead of gel purification to reduce the risk of further DNA loss during gel size selection. DNA shearing was performed for DNA extracted using the DNeasy Blood & Tissue Kit (column-based enzymatic extraction). For samples extracted using the bead-based QIAamp PowerFecal Pro DNA or DNeasy PowerSoil Pro kits, additional shearing was omitted for a subset of preparations as DNA was observed to be sufficiently fragmented following bead beating. Additionally, for samples with low *Akkermansia* abundance and/or <10 ng total DNA recovered following size selection, the adapter-ligation step was repeated before PCR amplification to increase library yield from low-input samples.

In addition to mEnrich-seq libraries, representative cultured strains were sequenced using native Oxford Nanopore Technologies (ONT) library preparation protocols. Libraries were generated using R9 or R10 sequencing chemistry between 2022 and 2026 and library preparation kits (SQK-LSK114, EXP-PBC096, SQK-RPB114.24, SQK-NBD114.24). A small subset of strains was additionally subjected to PacBio single-molecule real-time (SMRT) sequencing. Multiplexed HiFi SMRTbell libraries were prepared using the SMRTbell Express Template Prep Kit 2.0 (Pacific Biosciences) according to the manufacturer’s protocols.

#### Long-read sequencing and data processing

ONT sequencing was performed in house using Flongle, MinION, or PromethION flowcells with R9.4.1 or R10.4.1 chemistry, as appropriate and run on MinION, GridION or PromethION instruments. Raw R9.4.1 sequencing data (FAST5 format) was basecalled using Guppy v6.1.2 with the dna_r9.4.1_450bps_sup model, whereas R10.4.1 data (POD5 format) were basecalled using Dorado v0.3.4 (ONT) with the dna_r10.4.1_e8.2_400bps_sup model. For a small number of runs, high-accuracy FASTQ files generated directly by MinKNOW were used. Only reads that passed default basecaller quality filtering were retained for demultiplexing and downstream analyses.

PacBio SMRT sequencing was performed on the Revio instrument (PacBio). HiFi reads were generated by circular consensus sequencing (CCS) using SMRT Link v13 (PacBio) with default parameters. For supplementary single-site methylation analysis, PacBio HiFi data were processed using SMRT Link tools, including ccs-kinetics-bystrandify, pbmm2, ipdSummary, and MotifMaker, as previously described^39^.

#### RNA extraction

Bacterial cultures for RNA-seq were grown on agar for 72h to enable selection of distinct colony morphotypes. Three isolates, each represented by two colony phenotypes, were subjected to RNA-seq, resulting in six biological groups. Each biological group was prepared in three biological replicates.

RNase-free consumables were used throughout sample collection and RNA extraction. For cultures, a loopful of cells was collected from agar and immediately flash-frozen in liquid nitrogen, followed by storage in −80 °C until processing. Where sufficient biomass was available, a portion of cells from the colonies was collected separately for matched DNA analysis.

Total RNA was extracted using the RNeasy Mini Kit (Qiagen) according to the manufacturer’s protocol. On-column DNase treatment was performed (RNase-Free DNase Set, Qiagen). RNA concentration was measured using a Qubit fluorometer with the RNA HS Assay Kit, and RNA integrity was assessed using an Agilent High Sensitivity RNA ScreenTape Assay (4200 TapeStation System), including determination of the RNA integrity number equivalent (RINe). All RNA samples used for RNA-seq library preparation had RINe values ≥ 7. RNA was stored at −80 °C until library preparation.

For RNA extraction from fecal samples, the RNeasy PowerFecal Pro Kit (Qiagen) was used according to manufacturer’s instructions. The stool was prevented from thawing before mixing with indicated solutions at the initial steps of the protocol to decrease RNA degradation and bead beating (Retsch MM 400) was performed at 4 °C.

#### Illumina RNA-seq library preparation and sequencing

Total RNA was used for RNA-seq library preparation. Ribosomal RNA was depleted using NEBNext rRNA Depletion Kit (Bacteria; #E7860, New England Biolabs), according to the manufacturer’s instructions. Sequencing libraries were prepared using NEBNext Ultra II RNA Library Prep Kit for Illumina (#E7775, New England Biolabs) and barcoded using 6-bp single-index sequences. Libraries were quantified using Qubit dsDNA assay (Thermo Fisher Scientific) and library fragment size and quality were assessed using the Agilent TapeStation System with D1000 ScreenTape (Agilent).

Libraries were pooled at equal DNA mass (35 ng) and sequenced on an Illumina HiSeq using 2×150bp paired-end reads, yielding an average of approximately 21 million read pairs per sample.

#### RNA-seq data processing

Reads were subjected to adapter and quality trimming using Trimmomatic v0.39^63^ in paired-end mode with -phred33, ILLUMINACLIP:TruSeq3-PE.fa:2:30:10:8:keepBothReads, SLIDINGWINDOW:4:15, LEADING:20, TRAILING:20, and MINLEN:50. Remaining rRNA sequences were filtered using SortMeRNA v.2.1^64^ against the SILVA 16S and 23S rRNA databases and the Rfam 5S rRNA database. The remaining reads were mapped to the common Amuc reference genome using BWA-MEM v.0.7.17^65^. Gene-level read counts were generated using featureCounts v.1.6.4^66^, excluding multi-mapping reads and reads overlapping multiple features.

Raw gene counts were subsequently analyzed using DESeq2 v1.38.3^67^. Genes with zero counts across all libraries were excluded, and counts were normalized using DESeq2 size factors. A model containing a six-level biological-group factor representing the three Amuc strains/variants and two states per strain was fitted, and differential-expression estimates were extracted for all 15 pairwise comparisons among the six groups, with expression change represented as the DESeq2 log2 fold change for the numerator relative to the denominator.

### Data analysis

#### Reference genome assemblies and genome collection

The probiotic capsule containing Amuc and four other bacterial species (Glucose Control, Pendulum Therapeutics) was sequenced across two Sequel II runs (PacBio), as described previously^39^. The assemblies were created with metaFlye v2.9^68^ and binned with metaWRAP v1.3.2^69^, yielding Amuc strain WB-STR-0001 as a single contig used as the primary reference in this study (**Supplementary Table S25**). WB-STR-0001 is genomically nearly identical to the Amuc type strain ATCC BAA-835 (NCBI Accession GCF_000020225), with an average nucleotide identity (ANI) of 99.9992% between the two assemblies (fastANI v1.33^70^), two consistent SNPs and one 39-bp insertion identified using Snippy v4.0.2 (github.com/tseemann/snippy), and no additional structural variants other than inversions identified using Sniffles2 v2.0.7^71^. Throughout this manuscript, where corresponding annotations were available, ATCC BAA-835 Amuc_XXXX locus identifiers (CP001071.1) were used in figures to facilitate comparison with previous studies.

Genome assemblies for in-house isolates were generated *de novo* from native ONT reads using Flye v2.9^72^. Assemblies were subsequently polished using Racon v1.5.0^73^ and Medaka v1.7.2 (github.com/nanoporetech/medaka) using corresponding PCR-based mEnrich-seq ONT reads from the same strain, thereby minimizing native DNA methylation-associated basecalling errors during polishing. Polished assemblies were annotated using Prokka v1.13^74^.

For comparative genomic analyses of gPV-associated genes and motifs prevalence and conservation across *Akkermansia* lineages, a collection of representative publicly available genomes was retrieved from NCBI RefSeq on May 2, 2025. Only RefSeq-annotated assemblies with complete chromosome assembly level and species-level taxonomic assignment to human-associated *Akkermansia* species were retained, resulting in 107 genomes obtained mostly from human feces and to a lesser extent from mice. For CDS and motif conservation analyses, this collection was combined with assemblies from 14 in-house isolates cultured from human fecal samples. Of note, redundancy among highly related or near-identical strains (e.g., replicate assemblies of the type strain) was not removed; consequently, these strains may be overrepresented in the NCBI genome collection. Genome accessions and associated metadata are provided in **Supplementary Table S25**.

#### Phylogroup and/or species assignment

Phylogroup assignment from in-house samples was based on ANI performed with fastANI v1.33^70^. The NCBI assemblies used as phylogroup/species references are indicated in **Supplementary Table S25**. Phylogroups were assigned based on the reference genome with the highest ANI. Assignment of public human metagenomes is described below.

#### *Akkermansia* read extraction from microbiome samples

For microbiome-derived long- and short-read datasets, reads were taxonomically classified using Kraken2 v2.0.8^75^ with the k2_pluspf_20200919 database. Reads assigned to the genus *Akkermansia* (NCBI taxonomy ID 239934, including descendant taxa) were extracted using extract_kraken_reads.py and used for subsequent *Akkermansia*-specific analyses, including preliminary *de novo* assembly or reference-based mapping, as described below.

#### Structural variant discovery from Amuc long reads

To identify recurrent structural variants (SVs) in Amuc, long-read sequencing datasets generated from the Type Strain and its isogenic variants across multiple *in vitro* and *in vivo* conditions were mapped to the in-house reference genome assembly using NGMLR v0.2.6^76^, and SVs were called with Sniffles2 v2.0.7^71^. Given near-identical strain genomic background, only inversions were detected in addition to expected fixed genomic differences between strain variants.

Considering the relatively high error rate of ONT reads and the non-native mEnrich-seq library preparation used for most samples, which involves restriction-enzyme digestion and PCR amplification, candidate inversion calls were subjected to additional validation to exclude false-positive detection. A two-step validation procedure was applied.

First, candidate inversions were evaluated for direct read support of the alternative orientation using the competitive genotype (g1/g2) mapping approach described below. Briefly, alternative reference sequences representing the inverted orientation were generated *in silico*, and reads were mapped against references representing both orientations under stringent alignment criteria. Candidate inversions supported by at least 5 orientation-specific reads in at least one sample were retained for further validation.

Second, retained candidate inversions were manually validated based on (i) visual evidence of inversion breakpoints in Integrative Genomics Viewer (IGV)^77^ and (ii) the presence of flanking inverted repeats (IRs). IRs were identified using einverted from EMBOSS v6.6.0^78^ and also checked by the Find Repeats function in Unipro UGENE v49.1^79^ (**Supplementary Table S26**). The two approaches were used complementarily to facilitate detection of IRs that could be missed under a single set of search parameters. Only inversions supported by these validation criteria were retained in the final curated inversion catalogue and defined as genomic phase variation (gPV) loci.

#### gPV orientation quantification from long reads

For quantitative orientation analysis, validated inversions were distributed across combined reference sets containing sequences representing both alternative orientations (g1 and g2) of each locus. Within each reference set, inversion loci were separated by >10 kb, substantially exceeding the typical sample-level average read length of the *Akkermansia*-assigned reads (∼3.2 kb median across samples), thus minimizing the chances that individual reads spanned more than one inversion locus. The paired g1 and g2 sequences were otherwise identical outside the inversion-associated regions, enabling competitive mapping of reads supporting the alternative orientations.

Reads were mapped to the corresponding combined reference set using minimap2 v2.24^80^ with secondary alignments disabled (--secondary=no). Alignments were restricted to MAPQ = 60 using SAMtools v1.21^81^, supplementary alignments were removed, and alignments with >300 bp clipping were excluded using samclip v0.4.0 (github.com/tseemann/samclip). Under this mapping strategy, reads originating from sequence shared between g1 and g2 were excluded by stringent mapping-quality filtering, while reads uniquely supporting either orientation were retained for quantification.

Read support for each orientation was determined by counting retained reads overlapping the corresponding inversion region. The relative abundance of each orientation was calculated as the percentage of orientation-specific reads among the total orientation-informative reads [g1/(g1 + g2) × 100 or g2/(g1 + g2) × 100]. Samples with ≥20× *Akkermansia* coverage were retained for analysis, and locus-specific orientation estimates required ≥10 orientation-informative reads per sample.

The robustness of long-read gPV orientation estimates was evaluated using matched samples sequenced with alternative sequencing and library-preparation approaches. These included four biological samples sequenced using ONT mEnrich-seq and SMRT sequencing and compared across gPV loci quantified by both approaches, as well as ten biological samples sequenced using ONT mEnrich-seq and native ONT sequencing to specifically assess whether restriction-enzyme-based enrichment affected orientation estimates. All of these samples represented fecal sequencing datasets, and *Akkermansia*-assigned reads were extracted using Kraken2^75^ as described above. For cross-platform validation, we additionally used publicly available matched ONT and Illumina metagenomic sequencing data from Chen et al.^82^. Eighteen matched samples with sufficient *Akkermansia* coverage for gPV quantification were retained and used for comparisons between long-read and short-read orientation estimates and for subsequent benchmarking of the short-read quantification approaches. The SMRT–ONT mEnrich-seq and native ONT–ONT mEnrich-seq comparisons used the same ≥10 orientation-informative-read threshold described above; the cross-platform benchmark used a minimum of five orientation-informative reads per estimate, matching the short-read benchmarking threshold described below. Agreement across sequencing technologies, library-preparation approaches and quantification methods was assessed using Pearson correlation, mean bias, 95% limits of agreement, absolute differences and concordance of orientation classifications. Long-read orientation estimates showed high agreement between SMRT and ONT mEnrich-seq (Pearson r = 0.994) and between native ONT and ONT mEnrich-seq (r = 0.990), with strong agreement also observed across long-read and short-read platforms and between alternative short-read quantification approaches (**Supplementary Fig. S32; Supplementary Table S27**).

#### Functional annotation and similarity analysis of gPV-associated genes

Genes potentially affected by gPV were defined as protein-coding genes immediately downstream of an identified inversion (proximal genes), together with additional downstream genes separated by an intergenic region of <100 bp, reflecting their potential co-transcription. Non-coding annotated features located within these regions were also retained. Protein-based functional annotation and similarity analyses were restricted to protein-coding genes. Existing annotations were obtained from the corresponding Amuc MucT NCBI genome annotation. Protein sequences were additionally annotated using eggNOG-mapper v2.1.12^83^ with DIAMOND in more-sensitive mode against the eggNOG database v5.0.2. Signal-peptide annotations were extracted from the NCBI annotation and independently assessed using SignalP v6.0^84^. For proteins with limited functional annotation, additional functional and domain information was examined using UniProt^85^ and SMART^86^.

To identify broader protein families represented among inversion-associated proteins, an iterative protein-similarity search was performed using jackhmmer (HMMER v3.3.2)^87^. Each protein was independently searched against the complete Amuc reference proteome for up to five iterations (-N 5), using E-value and inclusion thresholds of 1 × 10⁻ (-E 1e-5, --incE 1e-5). Significant protein–protein similarity associations were used to construct an undirected similarity network, in which proteins represented nodes and detected similarity relationships represented edges. Connected components of this network were used to identify groups of related proteins.

Protein domains were independently annotated across the complete reference proteome using HMMER v3.3.2 hmmscan against Pfam-A profile HMM database, using Pfam gathering thresholds (--cut_ga)^88^. Network components were functionally interpreted based primarily on their Pfam-domain composition. Enrichment of inversion-associated proteins within individual protein-similarity components was assessed relative to the complete reference proteome using one-sided Fisher’s exact tests, with Benjamini–Hochberg correction for multiple testing.

#### Promoter architecture across gPV orientations

For each proximal gene associated with a gPV locus, the complete intergenic region extending to the nearest coding sequence was analyzed for predicted promoter architecture using BPROM (Softberry, softberry.com) in both gPV orientations. Predicted promoter features, including the −10 and −35 elements and top predicted transcription-factor binding sites, were compared between orientations. When multiple promoters were predicted, promoters located within the invertible region were prioritized; when no promoter was predicted within the inversion, the promoter closest to the proximal gene was selected.

#### Integration of gPV orientation and gene expression

To assess the relationship between gPV orientation and expression of associated genes, analyses were performed primarily at the biological-group level. For RNA-seq, expression differences were represented by DESeq2 log2 fold changes estimated from three biological replicates per group. For DNA measurements, g1- and g2-supporting reads were pooled within each biological group before calculating g1 orientation percentages. All 15 pairwise comparisons among the six groups were generated, and changes in g1 orientation were matched to the corresponding DESeq2 log2 fold changes for genes associated with each gPV locus.

For each gPV-associated gene, the relationship between changes in gPV orientation and gene expression was assessed using Spearman correlation. Correlations were calculated only for genes with sufficient pairwise comparisons and variation in gPV orientation and gene expression. Because pairwise comparisons were derived from six underlying biological groups and were not independent, statistical significance was assessed using 5,000 permutations of the underlying group-level DNA orientation values, reconstructing the complete set of pairwise comparisons after each permutation.

As a sensitivity analysis, the analysis was repeated using eight samples with directly matched DNA and RNA measurements. RNA differences were calculated from variance-stabilized expression values and DNA differences from g1 orientation percentages across up to 28 pairwise sample comparisons, with permutation performed at the underlying sample level. Of the 28 genes showing strong associations in the primary analysis (|Spearman ρ| ≥ 0.7), 27 (96.4%) retained the same direction of association in the matched-sample analysis, with a median |ρ| of 0.687 (**Supplementary Table S28**).

#### Conservation of gPV-associated genes and inversion architecture

Conservation of proximal gPV-associated genes was assessed across the *Akkermansia* genome collection described above. Nucleotide sequences of the proximal genes were queried against each genome using BLASTN (megablast, BLAST+ v2.2.26+)^89^. For each gene–genome pair, the longest alignment was retained, with percentage identity used to resolve ties, and gene prevalence and sequence identity were summarized by *Akkermansia* phylogroup.

To assess conservation of the associated inversion architecture, the 1-kb region upstream of each identified proximal-gene homolog was extracted in a strand-aware manner and screened for inverted repeats using einverted from EMBOSS v6.6.0^78^ at thresholds of 50, 40 and 30, retaining the repeat detected at the highest threshold when one was identified. Inverted repeats were additionally screened for the inversion-associated CGGATT motif, allowing one mismatch, and the prevalence of inverted repeats and motif-containing repeats was summarized across *Akkermansia* phylogroups.

#### Survey of *de novo* inversions in *A. massiliensis*

All in-house *A. massiliensis* samples were included in the analysis. For isolates and human samples with an available in-house reference genome, reads were mapped to the corresponding reference; for samples without an in-house reference, the closest reference genome from the complete NCBI *Akkermansia* genome collection was selected based on ANI, as described above. *De novo* inversions were identified from long-read alignments using Sniffles2^71^. When the same strain was sequenced under multiple conditions, structural variants were called separately at the SNF level and jointly in the multisample VCF, with detections across these conditions considered to represent the same strain. Nucleotide sequences of inversion-associated genes were compared by all-versus-all BLASTN^89^, and loci sharing ≥80% sequence identity were provisionally grouped into clusters, followed by manual inspection. Functional and domain annotations reported in **Supplementary Table S6** were compiled from existing genome annotations and protein-domain searches as described above.

#### Human gPV orientation patterns and effects of cultivation

Human-associated gPV orientation patterns in the discovery cohort were characterized using the long-read dataset. Analyses were restricted to Amuc gPV measurements supported by at least 10 orientation-informative reads. Loci detected in at least 40% of human samples (discovery cohort) were classified as constrained when their orientations showed either a narrow distribution (central 80% range and total observed range ≤20 percentage points) or strong enrichment toward a single extreme orientation, with ≥80% of samples showing g1 ≤20% or ≥80%. All remaining loci were classified as variable. Loci detected in <40% of samples were excluded from this classification due to too sparse sampling. This classification was used descriptively to summarize human gPV orientation patterns rather than as a formal statistical model.

To assess changes associated with cultivation, matched *in vivo* and cultured samples were identified based on sample origin and sampling timepoint (only the first direct culture derived from each fecal sample was considered representative of the *in vivo*-to-*in vitro* transition). For locus-level paired comparisons, only gPV loci quantified in both the corresponding human and cultured sample were retained. Matched human-to-culture profiles were visualized using all jointly detected gPV loci rather than restricting the analysis to loci showing a change.

Culture-associated changes in population-level orientation structure were further assessed for gPV loci classified as variable in human samples. For each locus, orientations were categorized as dominant (g1 ≤20% or ≥80%) or intermediate (20% < g1 <80%), and the proportion of intermediate observations was calculated independently across human samples and cultured isolates. The proportions of intermediate states in human and cultured samples were compared across gPV loci using a two-sided paired Wilcoxon signed-rank test.

#### Public human gut metagenome collection

Candidate studies were identified from curatedMetagenomicData^90^ and from additional publicly available human gut metagenomic datasets with corresponding sample-level metadata. In total, 29,537 metagenomic samples from 74 studies/cohorts were screened for inclusion (**Supplementary Table S8**). For studies represented in curatedMetagenomicData, the available precomputed *Akkermansia* relative-abundance estimates together with sample sequencing yields were used to approximate *Akkermansia* sequencing depth. Because these estimates provided only an approximate measure of organism-specific coverage, studies expected to provide at least 20 samples with estimated coverage ≥5× and basic metadata were prioritized for retrieval of raw sequencing data and further reassessment. Selected cohorts with smaller sample numbers were also included for prescreening to improve representation across age groups.

Raw sequencing data were retrieved from the NCBI Sequence Read Archive (SRA) using prefetch from the SRA Toolkit v3.0.3 and converted to FASTQ format using fasterq-dump, with paired-end reads separated using the --split-files option. Corresponding sample metadata were obtained from the corresponding studies, curatedMetagenomicData, and/or NCBI BioSample records, with NCBI metadata retrieved using Entrez Direct (EDirect) v20.1.20230731.

#### Processing of public human gut metagenomes

The *Akkermansia*-assigned reads extracted with Kraken2^75^ as described above were used to estimate organism-specific sequencing coverage from the total number of assigned bases, normalized to an *Akkermansia* genome size of 2.8Mb. Samples with ≥10× estimated *Akkermansia* coverage were retained for further analysis. In parallel, complete metagenomic datasets were profiled using MetaPhlAn4 v4.1.1^91^ to generate standardized taxonomic profiles for downstream microbiome-level analyses. MetaPhlAn4 profiles were additionally used to assess the presence of multiple *Akkermansia* species within individual samples. Samples with more than one *Akkermansia* species detected at a relative abundance >0.001 were further evaluated for species dominance. Samples were retained when the dominant species was at least 1,000-fold more abundant; all remaining samples with evidence of possible multiple *Akkermansia* species were excluded from subsequent gPV analyses.

For species and Amuc phylogroup assignment, *Akkermansia*-assigned reads from each sample were assembled *de novo* using SPAdes v3.13.0^92^ for single-end datasets, and metaSPAdes v3.13.0^93^ for paired-end datasets. Metagenomic assembled genomes (MAGs) were compared using fastANI v1.33^70^ against six representative reference genomes corresponding to Amuc phylogroups Ia and Ib and the *Akkermansia* species *A. massiliensis*, *A. biwaensis,* proposed *A. ignis* (AmV), and proposed *A. durhamii* (AmVI) (**Supplementary Table S25**). Each sample was assigned according to the reference genome yielding the highest ANI. As a final verification, species assignments based on ANI were compared with those obtained using MetaPhlAn4^91^, and only samples with concordant species assignments were retained for further analysis.

#### gPV orientation quantification from short-read metagenomes

For quantitative analysis of gPV orientation in public short-read metagenomes, *Akkermansia*-assigned reads were competitively mapped to the same combined reference sets representing both alternative orientations (g1 and g2) of the validated gPV loci described above. Paired- and single-end reads were mapped using BWA-MEM v0.7.15^65^, and alignments were restricted to MAPQ ≥60 using SAMtools v1.21^81^. Secondary and supplementary alignments were excluded (-F 0x900), and only primary alignments passing the MAPQ ≥60 threshold were retained for orientation quantification.

For each validated inversion locus, unique reads overlapping the corresponding g1 and g2 intervals were counted separately using SAMtools^81^. Orientation abundance was calculated as the proportion of orientation-specific reads among all orientation-informative reads, i.e. g1/(g1 + g2) × 100 or g2/(g1 + g2) × 100. Locus-specific orientation estimates were retained when supported by at least 5 orientation-informative reads.

The competitive-mapping approach was benchmarked against PhaseFinder^29^ using 18 short-read datasets with ≥10× estimated *Akkermansia* coverage. PhaseFinder-detected regions were matched to the curated gPV catalogue when both inversion boundaries were within 50 bp of the corresponding gPV coordinates; when multiple matches were present, the closest match based on the summed boundary distance was retained. PhaseFinder gPV orientation was quantified from paired-end orientation-supporting reads, with Pe_F and Pe_R denoting reads supporting the forward and reverse orientations, respectively, as Pe_F/(Pe_F + Pe_R) × 100 for the forward (g1) orientation. For direct comparison between methods, estimates from each method were retained when supported by at least five orientation-informative reads, resulting in 262 paired estimates across 36 gPV loci and 18 samples. Agreement between BWA- and PhaseFinder-derived g1 proportions was assessed using Pearson and Spearman correlations and Bland–Altman analysis. Concordance of orientation states was additionally evaluated using the same thresholds applied throughout the study (g2-dominant, ≤20% g1; intermediate, >20–<80%; g1-dominant, ≥80% g1). Sensitivity analyses repeated the comparison at minimum PhaseFinder read-support thresholds of 10 and 20 reads (**Supplementary Fig. S33**; **Supplementary Table S27**).

#### *De novo* inversion discovery from public metagenomes

To assess the prevalence of genomic inversions across the *Akkermansia* genus independently of the predefined Amuc gPV catalogue, *de novo* MAGs generated from public human gut metagenomes were subjected to additional quality filtering. *Akkermansia* MAGs with ≥90% completeness and <5% contamination, assessed using CheckM v1.2.5^94^, were retained. For this *de novo* PhaseFinder analysis, samples were additionally required to have ≥30× mean *Akkermansia* sequencing depth as recommended by the tool as minimal required threshold^29^.

To reconstruct phylogenetic relationships among the retained *Akkermansia* genomes, rpoB sequences were extracted from each assembly using a 3,940-bp reference sequence. The highest-scoring BLAST hit was retained, with ties resolved by query coverage and nucleotide identity, and sequences were required to cover ≥98% of the reference at ≥90% nucleotide identity. Strand-corrected rpoB sequences passing these criteria were aligned using MAFFT v7.515^95^ with the --auto strategy, and a nucleotide phylogeny was inferred using FastTree v2.1.11^96^ with the GTR model and gamma correction (-nt -gtr -gamma).

*De novo* inversion discovery was performed independently for each sample using PhaseFinder^29^ against its corresponding *de novo* assembly. Candidate invertible regions were identified using the locate step (-g 15 85 -p), and alternative-orientation references were generated using create with a 1-kb flanking sequence (-s 1000). Corresponding paired-end metagenomic reads were then used to quantify orientation support with the PhaseFinder ratio procedure. The number and prevalence of detected inversions were summarized across *Akkermansia* lineages.

#### Same-strain classification

To identify samples representing the same Amuc strain, strain-level similarity was assessed using inStrain v1.10.0^97^ among repeated samples from the same individual and among samples from individuals with defined family relationships. Samples were analyzed in comparison groups defined by subject or family, respectively. For each group, the assembly corresponding to the first sample in the group-specific sample list was used as a common reference (median completeness, 97.96%, median contamination, 1.13%; assessed using CheckM v1.2.5^94^). *Akkermansia*-assigned reads from all samples in the group were mapped to this reference using Bowtie2 v2.4.1^98^, and individual samples were profiled using inStrain profile with the --pairing_filter non_discordant option. Valid profiles were subsequently compared pairwise using inStrain compare.

Pairwise comparisons spanning <5 × 10 compared nucleotide positions were excluded (median among retained same-strain comparisons, 2.73 × 10 positions). Among the remaining comparisons, pairs with population average nucleotide identity (popANI)^97^ ≥0.99999 were considered directly strain-matched. Samples were represented as an undirected graph in which directly strain-matched pairs formed edges, and connected components were assigned as strain clusters. Samples belonging to the same connected component were considered to represent the same strain, including pairs linked transitively through other directly matched samples. Pairwise popANI, number of compared nucleotide positions, and direct versus transitive strain-cluster relationships for all sample pairs included in downstream same-strain analyses are reported in **Supplementary Table S29**.

The classification framework was additionally evaluated using two densely sampled families from the Ricci et al. cohort for which within-family Amuc strain-sharing patterns had previously been characterized^52^. The independently derived inStrain strain clusters reproduced the previously reported patterns of shared and distinct strains among family members and across sampling timepoints (**Supplementary Fig. S34**).

As an additional quality-control step, reads from samples included in same-strain analyses were mapped to the common Amuc reference genome, and within-sample nucleotide heterogeneity was quantified from pileups (samtools mpileup)^81^ using reads with mapping quality ≥30 and bases with quality ≥30. Samples were excluded if >0.1% of positions covered by ≥10 high-quality nucleotide reads had a secondary nucleotide frequency ≥10%.

#### Human validation cohort and metadata harmonization

Sample-level metadata from public human gut metagenomic studies were harmonized into a common metadata framework. Primary variables included age and sex, while additional covariates, including country of origin, health status, antibiotic exposure, delivery mode, birth-term status, infant feeding and diet, were available for more limited subsets of cohorts and were unevenly distributed. Disease annotations were simplified and harmonized across studies to standardize differences in terminology and reporting. Age was represented both as a continuous variable and using standardized categories: infant (<2 years), child (2–<12 years), teenager (12–<18 years), adult (18–<65 years), senior (65–<100 years), and centenarian (≥100 years); when numeric age was unavailable but infant age in days was provided, age in years was calculated as days/365.25; where numeric age was unavailable, the age category reported by the original study was retained. Duplicate datasets and samples identified based on SRA accession were excluded prior to downstream analyses.

For comparable microbiome composition analyses, all metagenomic samples were profiled using MetaPhlAn4 (v4.1.1) with the mpa_vJan25_CHOCOPhlAnSGB_202503 database^91^ and genus-level relative-abundance profiles were analyzed. Samples for which <30% of the microbial community could be assigned at the genus level were excluded. Genera detected in <5% of retained samples were removed prior to compositional analysis. Following prevalence filtering, relative-abundance profiles were re-closed to unit sum, and zeros were replaced using multiplicative replacement implemented in multRepl from the zCompositions R package v1.6.2^99^, using genus-specific detection limits defined from the minimum observed non-zero relative abundance and a replacement fraction of 0.65. The resulting compositions were centered-log-ratio (CLR) transformed. Euclidean distances between CLR-transformed profiles, corresponding to Aitchison distances, were used for principal coordinate analysis (PCoA). CLR-transformed *Akkermansia* abundance was extracted from the same transformed microbiome matrix for use as an additional covariate.

The final human validation cohort comprised 2,940 samples from 2,447 subjects with matched gPV, basic metadata and microbiome information (**Supplementary Table S9**). For global association analyses, individual gPV loci were retained when orientation could be quantified in at least 1% of samples and the standard deviation of g1 orientation abundance exceeded 10 percentage points, thereby excluding loci with insufficient representation or variation for robust statistical modelling. Of the 43 gPVs evaluated, three were excluded based on these criteria leaving 40 gPVs for downstream analyses (**Supplementary Table S10**).

#### Host and microbiome factors associated with gPV orientation

Associations between gPV orientation and host and microbiome factors were assessed using linear mixed-effects models, with the percentage of reads supporting the g1 orientation at each gPV locus as the response variable. The primary model included numeric age, sex, Amuc phylogroup, the first two microbiome principal coordinate axes (PCo1 and PCo2), and CLR-transformed *Akkermansia* abundance as fixed effects, with a subject-specific random intercept to account for repeated sampling:

g1% ∼ age + sex + phylogroup + PCo1 + PCo2 + Akkermansia CLR abundance + (1 | subject).

Subject identifiers were defined within study to prevent identical subject identifiers from different cohorts from being treated as the same individual. Models were fitted using lmer from lmerTest v3.2.0, which extends lme4 v1.1.38, with maximum-likelihood estimation^100,101^. Only complete observations for all model variables were included, and models were fitted when at least 20 observations were available and both sex and phylogroup were represented by at least two levels. One additional locus did not meet the phylogroup representation requirement and was excluded from the primary multivariable model, leaving 39 gPVs for analysis (**Supplementary Table S10**). Fixed-effect significance was assessed using Type II analysis of variance (ANOVA) with Satterthwaite approximation of denominator degrees of freedom. P values were corrected for multiple testing across gPV loci separately for each covariate using the Benjamini–Hochberg false-discovery rate (FDR) procedure. The relative contributions of host, phylogroup, microbiome-composition and *Akkermansia*-abundance covariates were additionally evaluated using nested models and changes in marginal R² (△R^2^).

To assess the robustness of age associations across studies, leave-one-study-out sensitivity analyses were performed by individually excluding four studies selected to represent different age distributions: RicciL_2026 (mixed infant and adult population), VatanenT_2016 (predominantly infants), AsnicarF_2021 (predominantly adults) and WallenZD_2022 (predominantly seniors) (**Supplementary Table S8**). The primary multivariable model was refitted after each exclusion using the same approach. Age-effect estimates, direction and FDR-adjusted significance were compared with the full cohort results.

The contribution of Amuc phylogroup to gPV orientation was further quantified by comparing the full mixed-effects model with an otherwise equivalent model excluding phylogroup. The additional variance explained by phylogroup was estimated from the change in marginal R² (△R^2^).

Microbiome-associated variation in gPV orientation was additionally examined using several complementary approaches. The joint contribution of overall microbiome composition was assessed by comparing mixed-effects models with and without PCo1 and PCo2, while retaining age, sex, phylogroup, CLR-transformed *Akkermansia* abundance and subject as covariates; the additional variance explained by microbiome composition was quantified using the change in marginal R². The major microbiome axes, PCo1 and PCo2 were correlated with genus richness, Shannon diversity, Simpson diversity, age and CLR-transformed *Akkermansia* abundance using Spearman correlations.

Richness, Shannon diversity and Simpson diversity were additionally tested individually for association with gPV orientation using subject-adjusted mixed-effects models including age, sex, phylogroup and CLR-transformed *Akkermansia* abundance. PCo1 and PCo2 were intentionally omitted from these models to test whether alpha-diversity metrics independently recapitulated part of the broader microbiome association. FDR correction was applied separately across gPV loci for each diversity metric.

For gPV loci significantly associated with either PCo1 or PCo2 after FDR correction, genus-specific associations were evaluated using CLR-transformed genus abundances in mixed-effects models adjusted for age, sex, phylogroup, CLR-transformed *Akkermansia* abundance and subject. *Akkermansia* itself was excluded from this screen because its CLR abundance was already included as a covariate. Multiple testing was controlled globally across all tested genus–gPV pairs. Significant pairs were subsequently refitted with PCo1 and PCo2 included to determine whether genus-level associations persisted after accounting for broad microbiome community structure.

#### Additional host, clinical and environmental covariates

Additional host, clinical and environmental variables were evaluated in covariate-specific mixed-effects models. These included BMI, health status, antibiotic exposure, delivery mode, birth-term status, infant feeding practice and diet, together with focused disease comparisons. For each covariate, g1 orientation percentage was modeled while adjusting for numeric age, sex, Amuc phylogroup, CLR-transformed *Akkermansia* abundance, PCo1 and PCo2, with a subject-specific random intercept. Analyses were restricted to complete observations for the tested variable and adjustment covariates. Numeric covariates required at least 30 observations, whereas categorical analyses additionally required at least 10 observations per retained category and at least two represented categories. Fixed effects were assessed using Type II ANOVA with Satterthwaite denominator degrees of freedom, and Benjamini–Hochberg FDR correction was applied across gPV loci separately for each tested covariate.

Disease-associated gPV patterns were examined in additional comparisons including healthy versus Parkinson’s disease, healthy versus gastrointestinal disease groups (CRC and IBD), and cancer-context comparisons. Samples not belonging to the relevant comparison were excluded from that analysis. The same subject-adjusted mixed-model framework and core covariates were used, with a minimum of 30 samples overall and 10 samples per disease group. Disease effects were tested using Type II Satterthwaite tests, with FDR correction across gPV loci within each disease comparison. For FDR-significant associations, adjusted marginal means and Tukey-adjusted pairwise contrasts were obtained using emmeans v2.0.1^102^.

#### Host genetic association with gPV profiles

Genotype data were available for 482 500FG participants, of whom 131 were Amuc-positive with enough coverage (**Supplementary Table S9**) and paired metagenomes. Genotypes were quality-controlled in PLINK v1.90b6.21^103^: minor allele frequency ≥ 0.05, variant missingness ≤ 0.05, sample missingness ≤ 0.05, Hardy–Weinberg equilibrium P ≥ 1×10⁻, autosomes only, and removal of heterozygosity outliers more than 3 SD from the cohort mean F statistic, leaving 245,038 SNPs in 472 individuals. Host genetic principal components (PCs) were computed from 61,527 LD-pruned SNPs (--indep-pairwise 50 5 0.2).

gPV values (percentage of g1 supporting reads, 0–100%) were treated as quantitative traits. Regions with fewer than 50 non-missing samples or zero variance were excluded, retaining 34 regions (non-missing n = 53–131, median 98). Values were inverse normal rank-transformed as Φ⁻¹((rank − 0.5)/N), with N the number of non-missing samples. Regions that could not be reliably called were encoded as missing.

Each region was tested against all autosomal SNPs under an additive model by linear regression model (PLINK --linear), adjusting for sex, *Akkermansia* genome coverage, log₁₀-transformed *Akkermansia* relative abundance, and host genetic PCs 1–10. Linear regression was preferred because at the fastGWA REML failed to converge for 15 of 34 regions, and Vg estimated at ≈ 0 for 17 of the 19 that converged; where fastGWA did converged, effect estimates were highly correlated with linear regression (r = 0.999). Excluding one individual from each of four related pairs (GRM ≥ 0.2) did not materially change any result. The genome-wide significance threshold was Bonferroni-adjusted for the number of gPV regions tested (5×10⁻ / 34 = 1.47×10⁻).

Robustness was assessed across ten model specifications varying covariates, PC numbers, coverage thresholds (≥ 20×, n = 87), a binary presence/absence recoding of gPV, removal of phenotype outliers beyond 3 SD, and relatedness exclusion. Leading associations were additionally tested using Fisher’s exact test on a median split of the untransformed gPV proportion; the number of distinct gPV values and the proportion of samples at the modal value are reported per region. Genomic inflation was assessed per region (λ_GC 0.982–1.055, median 1.003). Variants were annotated with Ensembl VEP v112^104^ (GRCh37) and cross- the GWAS Catalog.

#### Longitudinal and same-strain gPV dynamics

Pairwise differences in gPV configuration were quantified as the mean absolute difference in g1 orientation abundance across gPV loci observed in both samples. Pairwise distances were calculated only when at least 10 gPV loci were jointly quantified. To distinguish within-host temporal variation from differences between hosts independently of bacterial strain identity, comparisons were restricted to sample pairs classified as carrying the same strain as described above. gPV-profile differences were compared between within-subject and between-subject same-strain pairs using a linear mixed-effects model, with comparison type as a fixed effect and random intercepts for each subject in the pair to account for repeated participation of individuals across pairwise comparisons. An unadjusted Wilcoxon rank-sum test was also performed as a sensitivity analysis.

Longitudinal gPV remodeling was assessed using consecutive samples collected from the same individual carrying the same *Akkermansia* strain. For subjects with more than two longitudinal samples, only consecutive intervals were compared (for example, T1–T2, T2–T3 and T3–T4). For each interval, absolute changes in g1 orientation abundance were calculated for individual gPV loci, and overall gPV-profile remodeling was summarized as the mean absolute difference across jointly observed loci. For analyses at the subject level, consecutive-pair values were averaged to give one remodeling estimate per subject.

Age-associated differences in longitudinal remodeling were evaluated by comparing early-life (<3 years) and adult (≥18 years) subjects; individuals aged 3–<18 years were underrepresented and were only included in the supplementary material. The primary analysis used a linear model with subject-level mean gPV-profile remodeling as the response and age group as the predictor, adjusting for total follow-up duration and the number of consecutive sample pairs using log1p-transformed terms. An unadjusted Wilcoxon rank-sum test and a Spearman correlation between continuous age and subject-level remodeling were also performed as sensitivity analyses.

#### Mouse gPV dynamics and host-background analyses

Changes in gPV orientation following experimental colonization were assessed by comparing gPV profiles in mouse samples with the corresponding inoculum used in each experiment. Long-read mouse datasets and corresponding inocula were processed and gPV orientations quantified using the long-read mapping and orientation-quantification workflow described above. For the germ-free C57BL/6 experiment, gPV orientations across gastrointestinal sites were compared with those measured in the administered probiotic formulation. For the additional colonization experiments, mouse samples were compared with their corresponding cultured bacterial inocula. Only gPV loci meeting the long-read coverage and orientation-informative read thresholds described above were included in these analyses.

Longitudinal gPV dynamics were examined in Trial 1 using samples collected from the same animals at days 3, 12 and 24 after colonization. For each gPV locus and animal, changes in g1 orientation abundance were quantified across the three sampling timepoints. Loci showing the largest temporal changes were used to visualize representative longitudinal trajectories across host genetic backgrounds.

To assess factors associated with gPV configuration under controlled colonization conditions, the host-genetic-background analysis combined the terminal sampling timepoints from Trial 1 and Trial 2. Only one terminal sample per animal was included. Global differences in gPV configuration were assessed using PERMANOVA implemented with adonis2 in the vegan R package v2.7.2^105^. Euclidean distances were calculated from the matrix of g1 orientation abundances, and the primary additive model included mouse genetic background, sex, experimental trial, CLR-transformed *Akkermansia* abundance, and the first two principal coordinate axes of microbiome composition (PCo1 and PCo2). Statistical significance was assessed using marginal tests (by = "margin") with 999 permutations.

Associations with individual gPV loci were assessed using linear models with g1 orientation percentage as the response and mouse genetic background, sex, experimental trial, CLR-transformed *Akkermansia* abundance, PCo1 and PCo2 as predictors. Analyses were restricted to gPV loci showing sufficient variation across terminal samples (standard deviation in g1 orientation abundance >5 percentage points). The effect of mouse genetic background was assessed for each locus, and P values were corrected across tested gPV loci using the Benjamini–Hochberg FDR procedure.

For microbiome covariates, bacterial community composition was characterized by 16S rRNA gene amplicon sequencing targeting the V4 region using custom barcoded primers as previously described^106^. Libraries were sequenced on an Illumina MiniSeq using a Mid Output Kit (300 cycles), with a 151-bp paired-end reads and a 12-bp index read. Raw sequencing data were converted to FASTQ files using bcl2fastq v2.20 (Illumina), and primers were removed using Trimmomatic v0.39^63^. Barcodes were synchronized and reads were demultiplexed using QIIME 2^107^, followed by sequence processing with DADA2^108^. Taxonomic classification was performed against the SILVA database^109^. Family-level taxonomic profiles were used to represent overall microbiome composition, as taxonomic assignment was substantially more complete at the family than genus level. Taxa absent from all samples were removed, and taxa present in ≥10% of samples were retained. Relative abundances were re-closed to sum to one, and zero values were replaced using multiplicative replacement (zCompositions::multRepl), using the minimum non-zero abundance of each taxon as its detection-limit estimate and a replacement fraction of 0.65 (z.delete = FALSE). Family-level compositions were then CLR transformed. Euclidean distances between CLR-transformed profiles (Aitchison distances) were used for principal coordinate analysis, and PCo1 and PCo2 were included as covariates in the gPV models. CLR-transformed *Akkermansia* abundance was calculated separately from genus-level taxonomic profiles using the same compositional transformation framework.

#### Recombinant protein production

Amuc_0688, Amuc_0991 and Amuc_1333 were selected for functional characterization as representative PEP-CTERM proteins encoded by genes associated with gPV loci that were broadly conserved across Amuc strains but showed variable orientation patterns across datasets, host-context-dependent associations, and concordant changes in gPV orientation and gene expression. Recombinant Amuc_0688, Amuc_0991 and Amuc_1333 proteins were produced commercially by GenScript (Piscataway, NJ, USA). For each protein, the predicted N-terminal signal peptide was removed, while the C-terminal domain was retained, and the corresponding coding sequence was codon-optimized for expression in Escherichia coli. A C-terminal hexahistidine (His₆) tag was included for purification **(Supplementary Fig. S35)**. Recombinant constructs were verified by Sanger sequencing across the complete coding sequence and construct junctions following plasmid transformation, confirming sequence identity and the absence of spontaneous mutations.

Proteins were expressed from pET30a constructs in E. coli BL21(DE3)-ClearBack cells **(Supplementary Fig. S35)**. Expression was induced with 0.5 mM IPTG, and recombinant protein production was evaluated by SDS–PAGE and anti-His western blotting. Proteins were recovered from the soluble fraction and purified by Ni-affinity chromatography, with additional purification performed as required to obtain low-endotoxin preparations. Final protein preparations were formulated in 50 mM HEPES containing 10% glycerol (pH 7.4) and stored at −80 °C. Protein purity was assessed by reducing SDS–PAGE and recombinant protein identity was confirmed by anti-His western blotting **(Supplementary Fig. S35)**. Final preparations of Amuc_0688, Amuc_0991 and Amuc_1333 had purities of ≥95%, ≥90% and ≥95%, respectively, with endotoxin levels of <1.6, <3.1 and ≤2.5 EU/mg, respectively.

#### Intestinal epithelial cell culture and recombinant protein treatment

Caco-2 and HT-29 human intestinal epithelial cells were used to evaluate cellular responses to recombinant phase-variable proteins. For protein-treatment experiments, cells were seeded in 6-well plates at 2–3 × 10 cells per well in 2 mL medium and incubated at 37 °C with 5% CO₂ with recombinant proteins for 24 h. Polymyxin B sulfate (PMB; Sigma-Aldrich, P4932) was included at 10 µg/mL in all conditions, including vehicle controls, during protein treatment to minimize potential effects of residual endotoxin.

For initial characterization of Amuc_0688, Caco-2 and HT-29 cells were treated in RPMI-1640 supplemented with 10% FBS and 1× penicillin–streptomycin. Amuc_0688 was initially evaluated across a concentration range of 0.05, 0.5, 1, 2.5 and 5 µg/mL in Caco-2 and HT-29 cells by RT-qPCR analyses. For ELISA validation, cells were treated with 5 µg/mL Amuc_0688 or vehicle control. Vehicle controls received the corresponding volume of protein formulation buffer (50 mM HEPES, 10% glycerol, pH 7.4).

For transcriptome profiling of the response to Amuc_0688 in Caco-2 cells, cells were treated with 1 or 5 µg/mL Amuc_0688 for 24 h, with PMB included at 10 µg/mL. Four biological replicates were analyzed per condition, including vehicle controls.

For comparative transcriptome profiling in HT-29 cells, Amuc_0688, Amuc_0991 and Amuc_1333 were each tested at 1 µg/mL for 24 h. HT-29 cells were cultured for this experiment in DMEM containing 4.5 g/L glucose, L-glutamine and sodium pyruvate, supplemented with 10% FBS and 1× penicillin–streptomycin; PMB was included during protein treatment at 10 µg/mL.

#### Targeted epithelial-response assays

Following treatment, total RNA was extracted using the Quick-RNA Miniprep Plus Kit (Zymo Research, cat. no. R1057) according to the manufacturer’s instructions. cDNA was synthesized from the total RNA samples using the Verso cDNA synthesis kit (Thermo Fisher Scientific, Waltham MA; cat. no. AB-1453/B) according to the manufacturers’ instructions. qPCR was performed on a LightCycler 480 system (Roche, Branchburg NJ) with target gene-specific primer pairs (**Supplementary Table S30**), and Power SYBR Green PCR Master mix (Roche). Target mRNA levels were normalized to 18S rRNA as internal controls for each sample. Initial dose-response experiments were performed using four biological replicates per condition, with technical duplicate measurements.

CXCL8/IL-8 expression was additionally assessed in an independent experiment using six biological replicates per condition, with technical duplicate measurements. Secreted IL-8 was measured in culture supernatants collected following 24-h treatment with 5 µg/mL Amuc_0688 or vehicle control, using the Human IL-8 ELISA Kit (Thermo Fisher Scientific, cat. no. KHC0081) according to the manufacturer’s instructions. Six biological replicates were analyzed per condition for each cell line. Absorbance was measured at 450 nm, and IL-8 concentrations were determined from a standard curve spanning 15.6–1,000 pg/mL and expressed as pg/mL.

#### Epithelial-cell RNA-seq and transcriptomic analysis

RNA-seq was performed on Caco-2 cells treated with Amuc_0688 at 1 or 5 µg/mL and on HT-29 cells treated with Amuc_0688, Amuc_0991 or Amuc_1333 at 1 µg/mL, together with corresponding vehicle controls. Four biological replicates were analyzed per condition, yielding 12 Caco-2 and 16 HT-29 libraries.

The epithelial cells co-cultured with Amuc proteins or vehicle alone were collected into DNA/RNA shield reagent (Zymo Research, Irvine, CA) and submitted to Plasmidsaurus (Eugene, OR) for total RNA extraction, library preparation, and RNA-seq according to the company’s standard procedures. Briefly, total RNA was extracted by the company using a bead-based method. Poly(A)+ mRNA was captured using oligo-dT primers and reverse-transcribed to generate cDNA. The primers incorporated sample barcodes, unique molecular identifiers (UMIs), and Read 1 sequences. Following second-strand synthesis to generate double-stranded cDNA, tagmentation was performed to fragment the cDNA and incorporate Read 2 sequences. The resulting libraries were amplified by PCR to incorporate unique dual indices (i5 and i7) and the P5/P7 sequencing adapter sequences. Libraries were sequenced on an Illumina NovaSeq X Plus platform using asymmetric paired-end sequencing. Raw sequencing reads were assessed using FastQC v0.12.1 (Babraham Bioinformatics) and quality-filtered using fastp v0.24.0 with poly-X tail trimming, 3′ quality-based tail trimming, a minimum Phred quality score of 15 and a minimum read length of 50 bp. Filtered reads were aligned to the human reference genome using STAR v2.7.11^110^, with non-canonical splice-junction alignments removed. Alignments were coordinate-sorted using SAMtools v1.22.1^81^ and PCR and optical duplicates were removed by UMI-based deduplication using UMIcollapse v1.1.0^111^. Alignment quality, strand specificity and genomic read distribution were assessed using RSeQC v5.0.4 and Qualimap v2.3, with quality-control metrics summarized using MultiQC v1.32. Gene-level counts were generated using featureCounts^66^ (Subread v2.1.1) with strand-specific counting and fractional assignment of multi-mapping reads, using exons and 3′ UTRs as features and grouping counts by gene_id.

For the Caco-2 dataset, differential expression between each Amuc_0688 treatment and the vehicle control was determined using the provider’s edgeR v4.0.16^112^ pipeline. Lowly expressed genes were filtered using filterByExpr with default settings, followed by TMM normalization and fitting of negative-binomial generalized linear models with quasi-likelihood F-tests. P values were adjusted for multiple testing using the Benjamini–Hochberg method. The complete four-versus-four replicate design was used for each treatment-versus-control comparison. To directly compare the transcriptional responses to the two Amuc_0688 concentrations, raw counts from all 12 libraries were additionally fitted in a single three-group model using PyDESeq2 v0.5.4^67^ (∼condition), and the 5 versus 1 µg/mL contrast was evaluated using a Wald test with Benjamini–Hochberg correction. DESeq2 independent filtering was disabled, and multiple-testing correction was applied across all tested genes.

For the HT-29 dataset, gene counts were re-analyzed using PyDESeq2 v0.5.4^67^ in a single model containing all 16 libraries (∼group), with the vehicle-control group as the reference. Genes with CPM >1 in at least four samples were retained, and fractional featureCounts values were rounded to integers before analysis. Wald tests were used to compare each protein treatment with the control, and P values were adjusted across the pre-filtered gene set using the Benjamini–Hochberg method. DESeq2 independent filtering was disabled. Differentially expressed genes were defined as FDR <0.05 and an absolute fold change >1.2.

For exploratory transcriptome analysis, genes with CPM >1 in at least four samples were retained and CPM values were log₂-transformed after addition of a pseudocount of 1. Principal component analysis was performed using the 2,000 most variable expressed genes, and sample similarity was assessed using Spearman correlations.

Functional enrichment was evaluated by preranked gene set enrichment analysis (GSEA) using gseapy^113^. For Caco-2, genes were ranked by sign(logFC) × −log10(P) from the provider differential-expression analysis for each treatment-versus-control contrast; the same procedure was applied to statistics from the direct 5 versus 1 µg/mL comparison. For HT-29, genes were ranked by the DESeq2 Wald statistic. Analyses used 1,000 permutations and gene sets containing 10–500 genes. Enrichment was evaluated against MSigDB Hallmark 2020^114^, KEGG 2021 Human^115^, Reactome 2022^116^, GO Biological Process 2023^117^ and TRRUST transcription-factor target collections^118^, with FDR q <0.05 considered significant.

For descriptive visualization of selected transcriptional responses, manually curated gene panels representing ISR/ATF4, NF-κB/chemokine and proliferation/ribosome-biogenesis programs were assembled following review of the differential-expression, pathway-enrichment and transcription-factor analyses. The NF-κB/chemokine panel included genes showing the strongest differential responses together with related response genes, whereas the ISR/ATF4 and proliferation/ribosome-biogenesis panels comprised representative genes associated with the major stress- and growth-related responses. Expression values were standardized by gene and summarized across treatment groups. The complete gene lists are provided in **Supplementary Table S31**. These panels were used for descriptive visualization and were not used as independent tests of pathway enrichment.

#### Data visualization and software

Statistical analyses and data visualization were performed in R (v4.2.2)^119^. Phylogenetic tree was visualized and annotated using iTOL (Interactive Tree Of Life; v7.6)^120^, and circular genomic visualizations were generated using Circos (v0.69-9)^121^. Genome-browser visualizations were generated using Integrative Genomics Viewer (IGV; v2.16.0)^77^. Schematics were created using BioRender (BioRender.com). Figures were assembled and finalized using Inkscape (v1.4.2) (Inkscape Project, inkscape.org) and Microsoft PowerPoint. R packages used for statistical analysis and visualization included tidyverse v2.0.0, ggplot2 v4.0.2, data.table v1.17.4, lme4 v1.1.38, lmerTest v3.2.0, vegan v2.7.2, car v.3.1.5, emmeans v2.0.1, compositions v2.0.6, zCompositions v1.6.2, ape v5.8.1, pheatmap v1.0.13, patchwork v1.3.2, ggpubr v0.6.2, ggrepel v0.9.6, ggtext v0.1.2, readr v2.1.4, readxl v1.4.5, purrr v1.0.2, dplyr v1.1.3, tibble v3.2.1, broom v1.0.12, rstatix v0.7.3, effectsize v1.0.1, performance v0.16.0, circlize v0.4.17, ComplexHeatmap v2.14.0, grid v4.2.2, svglite v2.1.3, vcfR v1.15.0, igraph v2.2.2, ggraph v2.2.2, scales v1.4.0, and zoo v1.8.15^99–102,105,122–126^.

#### Use of generative artificial intelligence

OpenAI ChatGPT (GPT-5.6 Sol) was used to assist with code validation, refinement and troubleshooting and with language editing of the manuscript. All AI-assisted suggestions were reviewed and verified by the authors.

## Materials availability

Bacterial strains described in this study are available upon request from the corresponding author.

## Data and code availability

- All sequencing data generated in this study have been submitted to NCBI SRA with the BioProject accession number PRJNA1541837.
- Primary sequence data analysis was done using open-source software tools as described in the Methods. Additional custom scripts used in this work are publicly available on Zenodo (https://doi.org/10.5281/zenodo.24326228).
- Any additional information required to reanalyze the data reported in this paper is available from the corresponding author upon request.

## Acknowledgements

We thank our colleagues at the Icahn School of Medicine at Mount Sinai, Lei Cao for helpful discussions regarding mEnrich-seq technology and Lauren Peters for providing additional samples for screening. We thank the Fischbach and Huang laboratories for sharing the hCom2 complex microbial community, and the 500FG consortium for data sharing. This work was supported by grant no. R35 GM139655 (G.F.) from the National Institutes of Health, seed funding (G.F.) from the Icahn School of Medicine at Mount Sinai, and Kenneth Rainin Foundation Innovator Award (G.F.). This work was also supported in part through the computational resources and staff expertise provided by the Department of Scientific Computing at the Icahn School of Medicine at Mount Sinai.

## Author contributions

M.K. and G.F. designed the methods. M.K. performed most computational analysis, strain isolation, experiments, libraries and sequencing. M.N. assisted with computational analysis. Y.F. assisted with computational analysis of human data. J.A.P., M.Z. and X-S.Z. performed animal experiments. M.N., W.Q., E.A.M. and Y.L. assisted with experiments. A.D., M.P., T.M., J.J.F., S.B., R.S-P. and I.P. provided human fecal samples for discovery cohort. X-S.Z. performed cell line experiments. M.K., M.N., Y.F., W.Q., E.A.M., J.J.F., X-S.Z., M.J.B., L.E.D., R.H.V., and G.F. contributed to data interpretation. M.K. and G.F. wrote the manuscript with input and comments from all co-authors. G.F. supervised the project.

