## Supplementary Figs. S1 - S35 for "*Akkermansia* genomic phase variation shapes context-dependent host interactions"

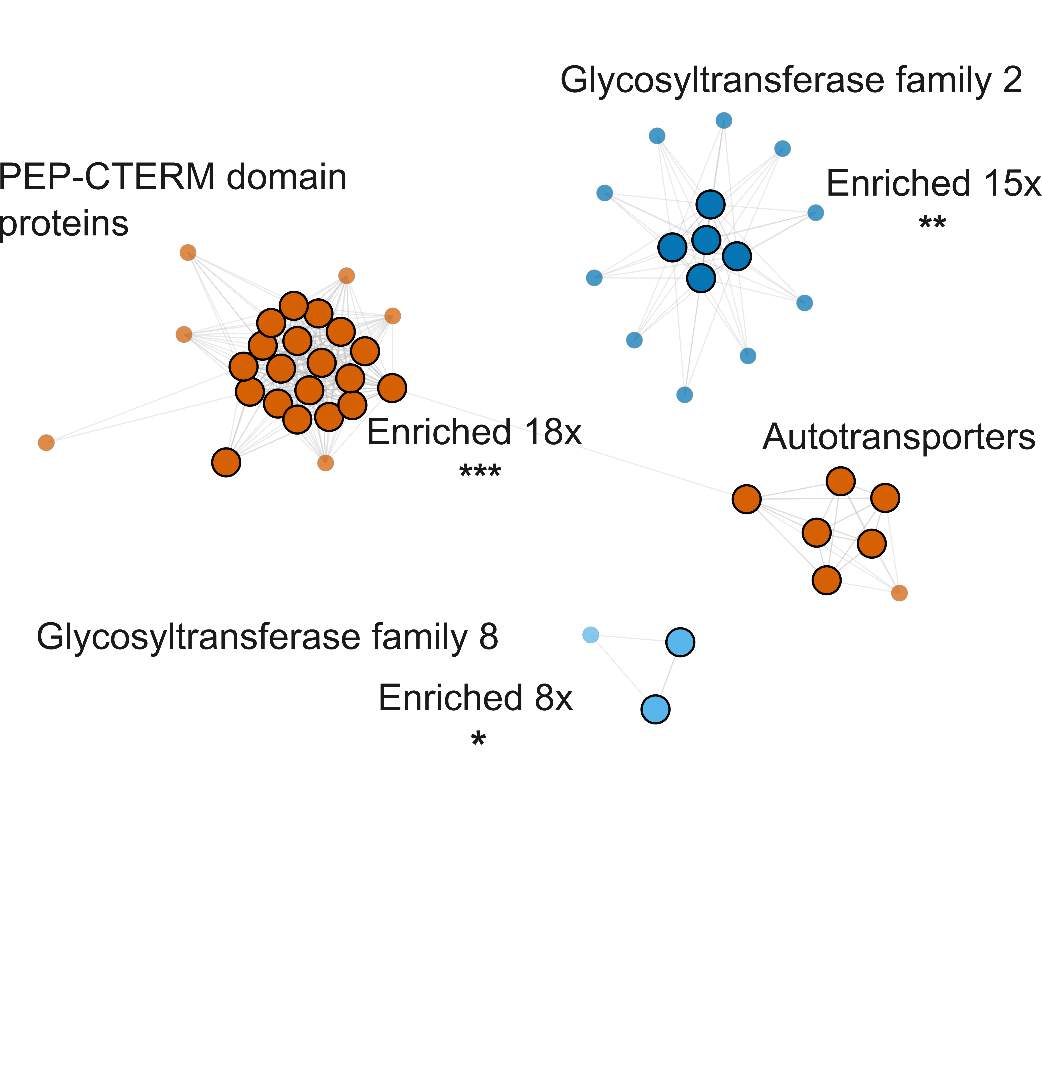

**Supplementary Fig. S1 | Functional modules enriched for phase-variable genes.**

Network analysis based on shared HMM protein-domain similarity identifies functional modules containing phase-variable genes (large nodes) and homologous genes (small nodes). Edges indicate retained non-self domain-similarity links. Only modules significantly enriched for phase-variable genes are displayed. Each module is assigned a unique color and labeled according to the most common Pfam protein domain represented within the module. Fold enrichment is indicated by text labels. Enrichment was assessed using one-sided Fisher's exact tests with Benjamini–Hochberg correction for multiple testing. Significance levels are indicated as *FDR < 0.05, **FDR < 0.01, and ***FDR < 0.001.

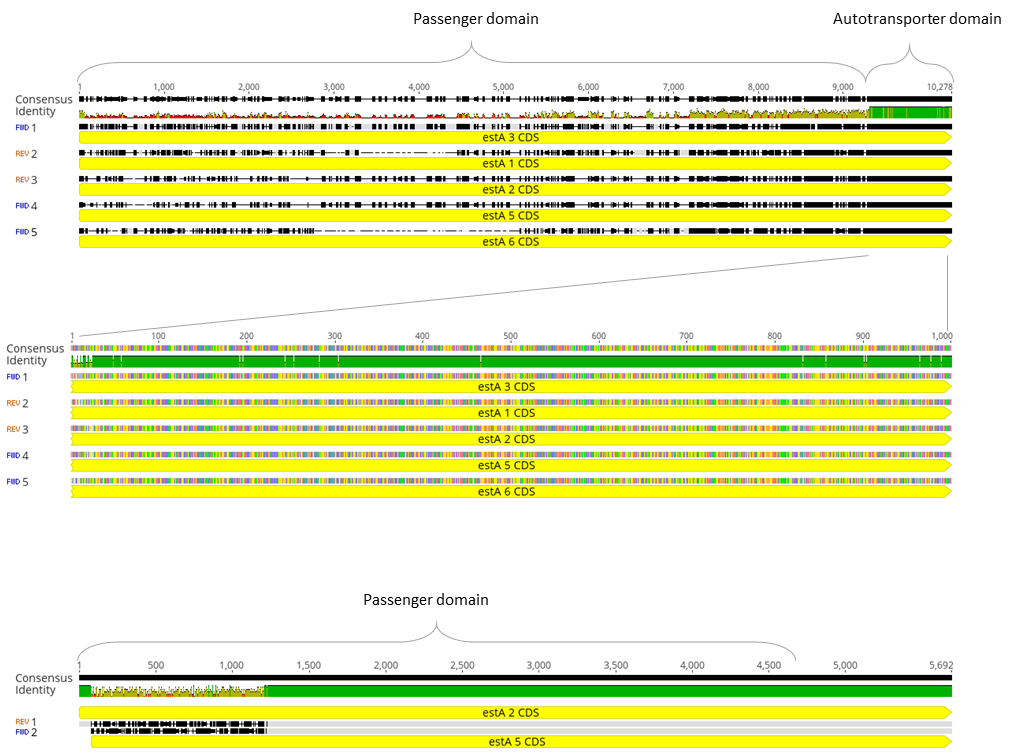

**Supplementary Fig. S2 | Conservation and sequence diversity of phase-variable estA autotransporters in *A. muciniphila*.**

Representative sequence alignments of phase-variable autotransporter proteins, illustrating conservation across the passenger and highly conserved in sequence autotransporter domains. The lower panel illustrates two estA genes that also showed highly conserved passenger domain, with except of N-terminus.

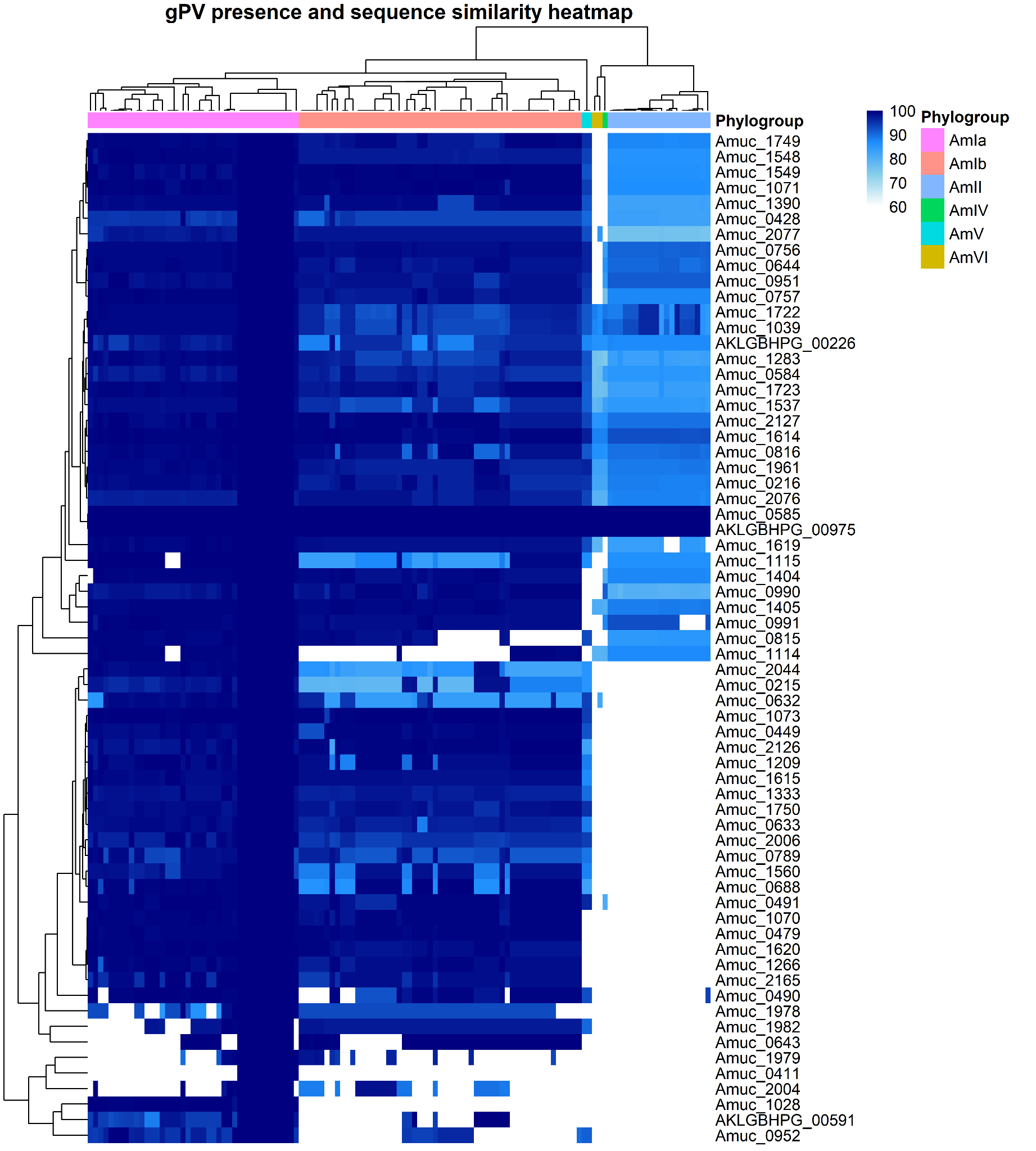

**Supplementary Fig. S3 | Presence and sequence similarity of gPV-associated proximal genes across *Akkermansia* phylogroups.**

Colors indicate sequence similarity and white indicates sequence similarit below the threshold of 60%, suggesting divergence in gene sequences and potentially in function.

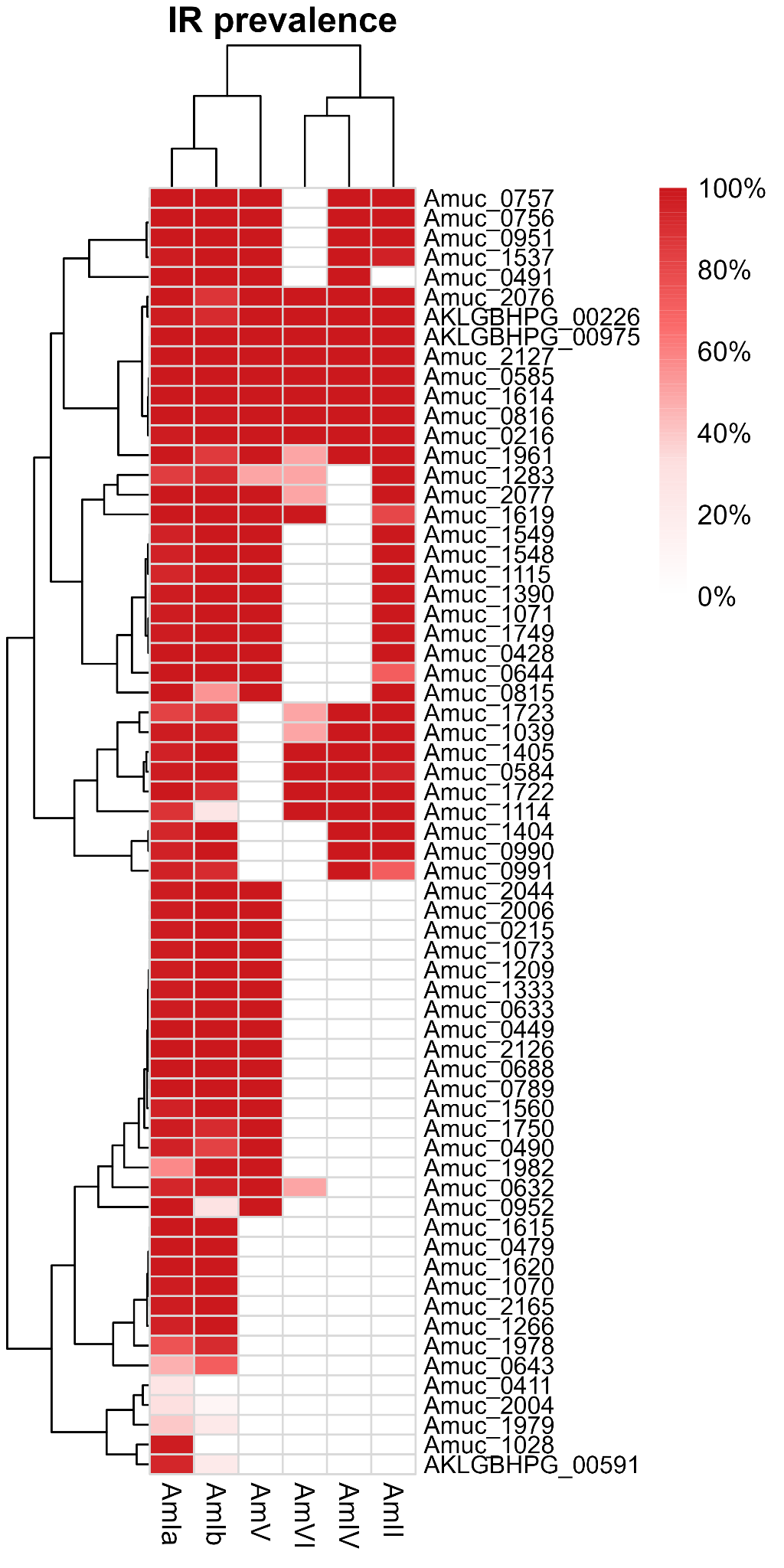

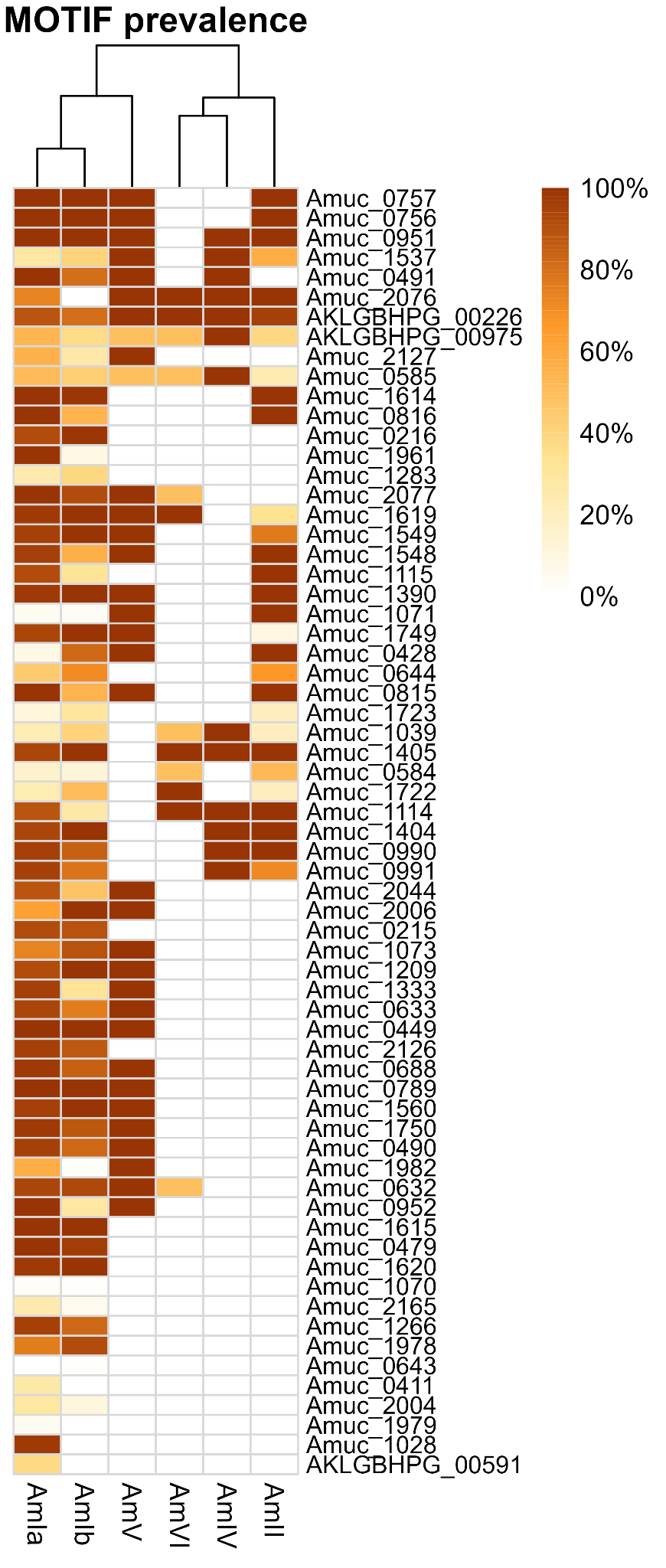

**Supplementary Fig. S4 | Presence of inverted-repeat (IR) sequences and associated motifs across *Akkermansia* phylogroups.**

Rows represent gPV-associated loci and columns represent phylogroups; color intensity indicates prevalence. Only proximal genes are shown.

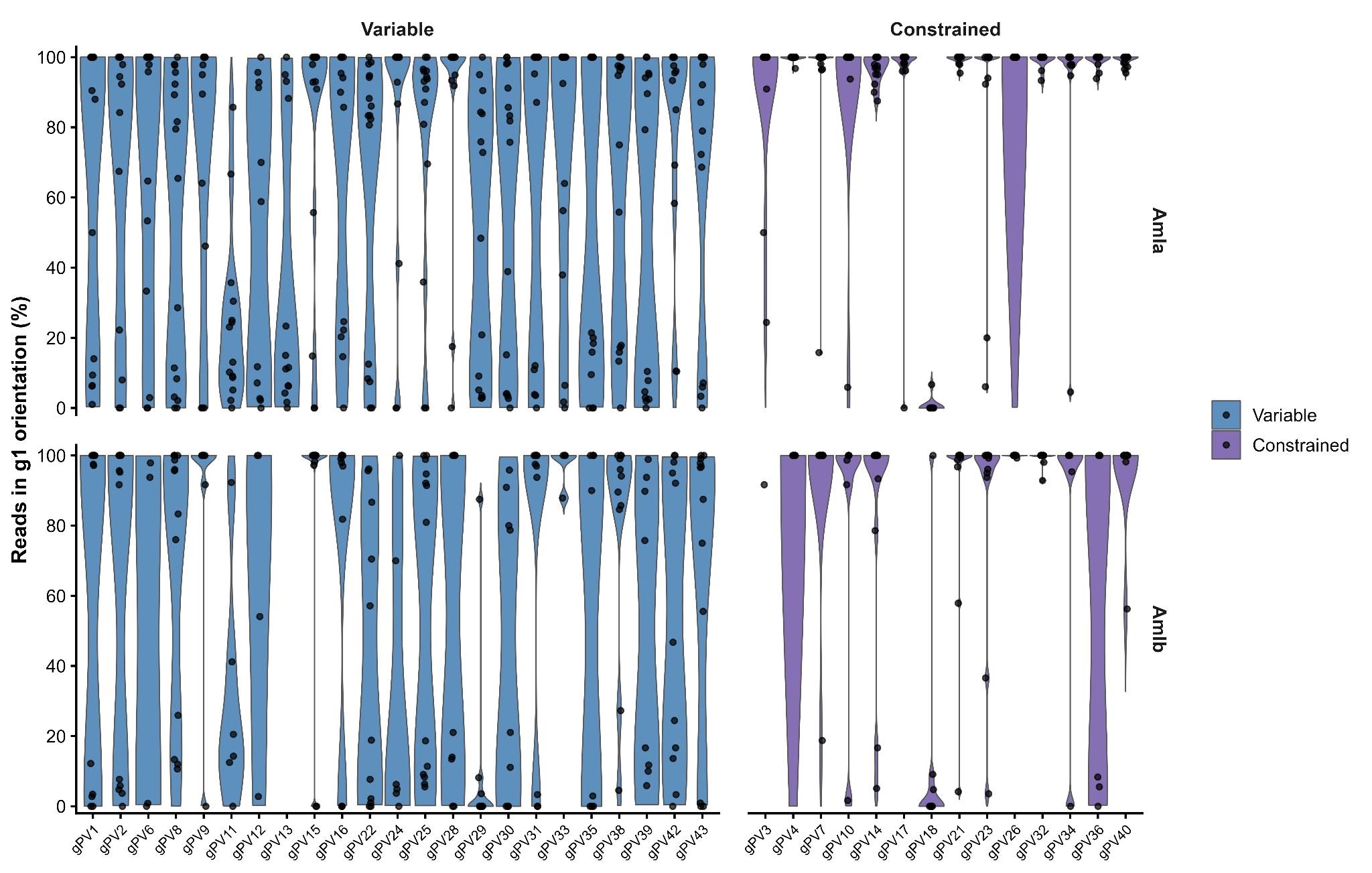

**Supplementary Fig. S5 | gPV orientations in *A. muciniphila* human samples stratified by AmIa and AmIb phylogroups.**

Distribution of gPV orientations for loci classified as variable (blue) or constrained (purple) in human samples. Points represent individual observations and distributions are shown as violin plots.

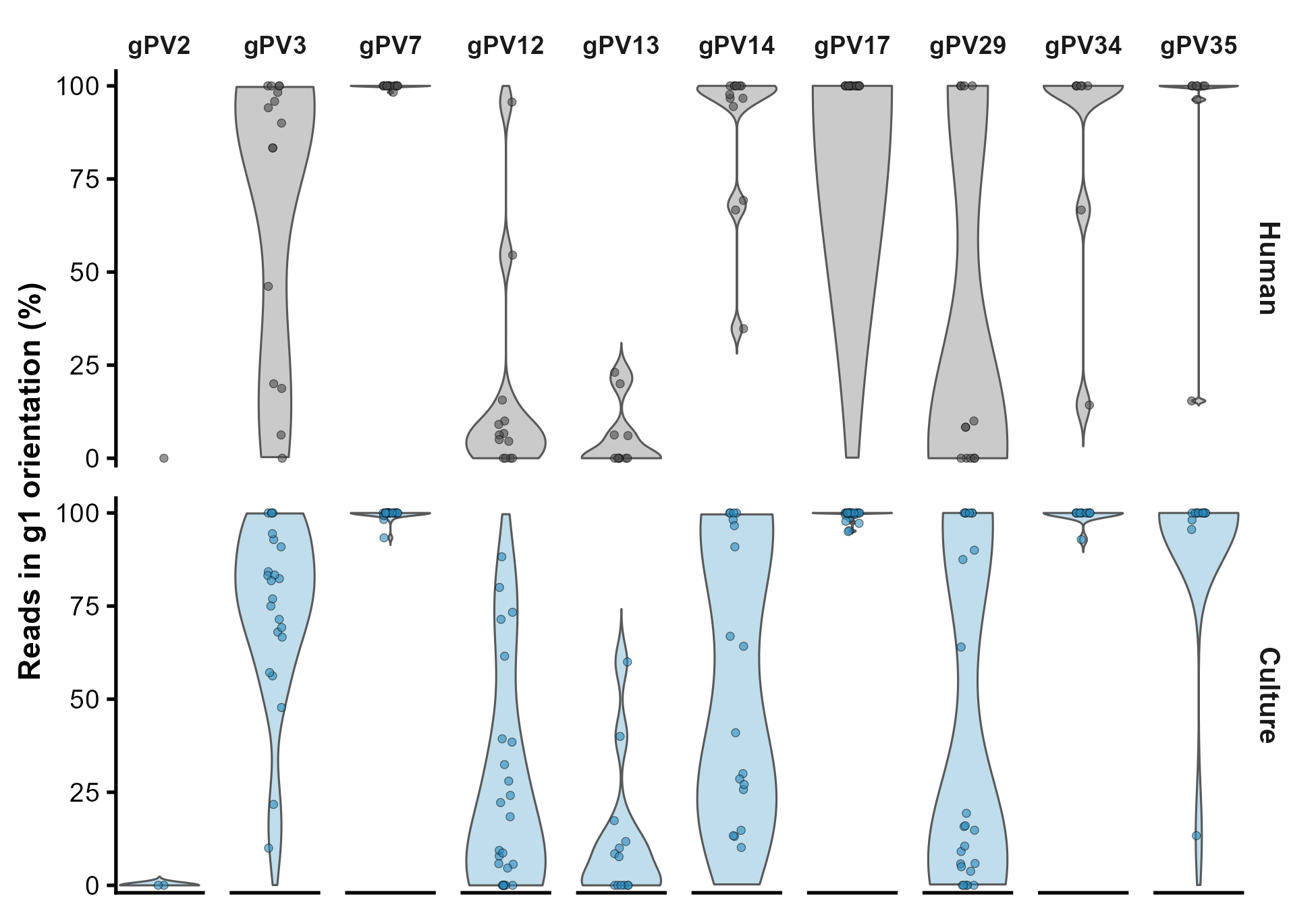

**Supplementary Fig. S6 | gPV orientations in human samples and cultured *Akkermansia massiliensis* isolates.**

The upper row shows human samples (grey) and the lower row shows cultured isolates (light blue). Points represent individual observations and distributions are shown as violin plots.

**A	B**

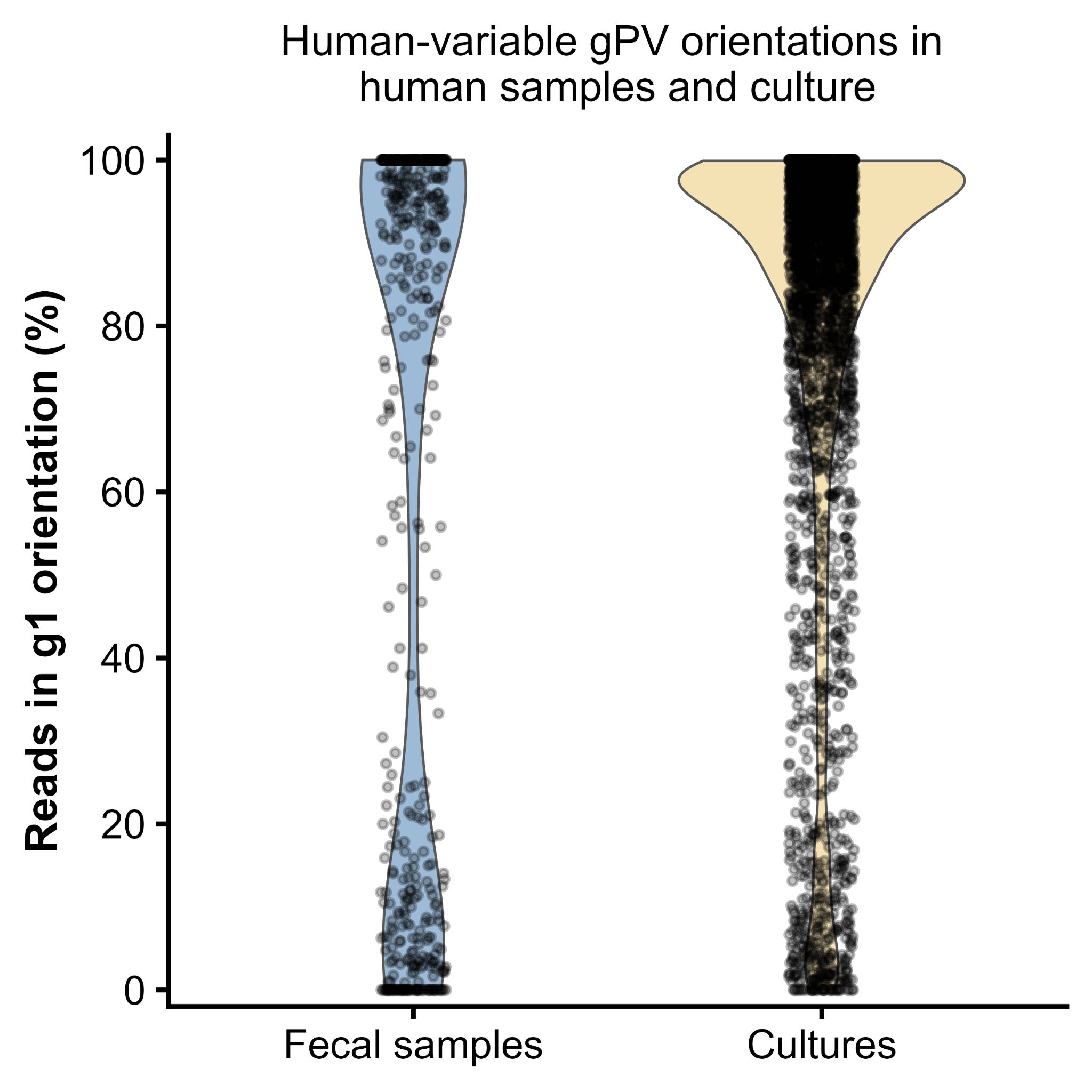

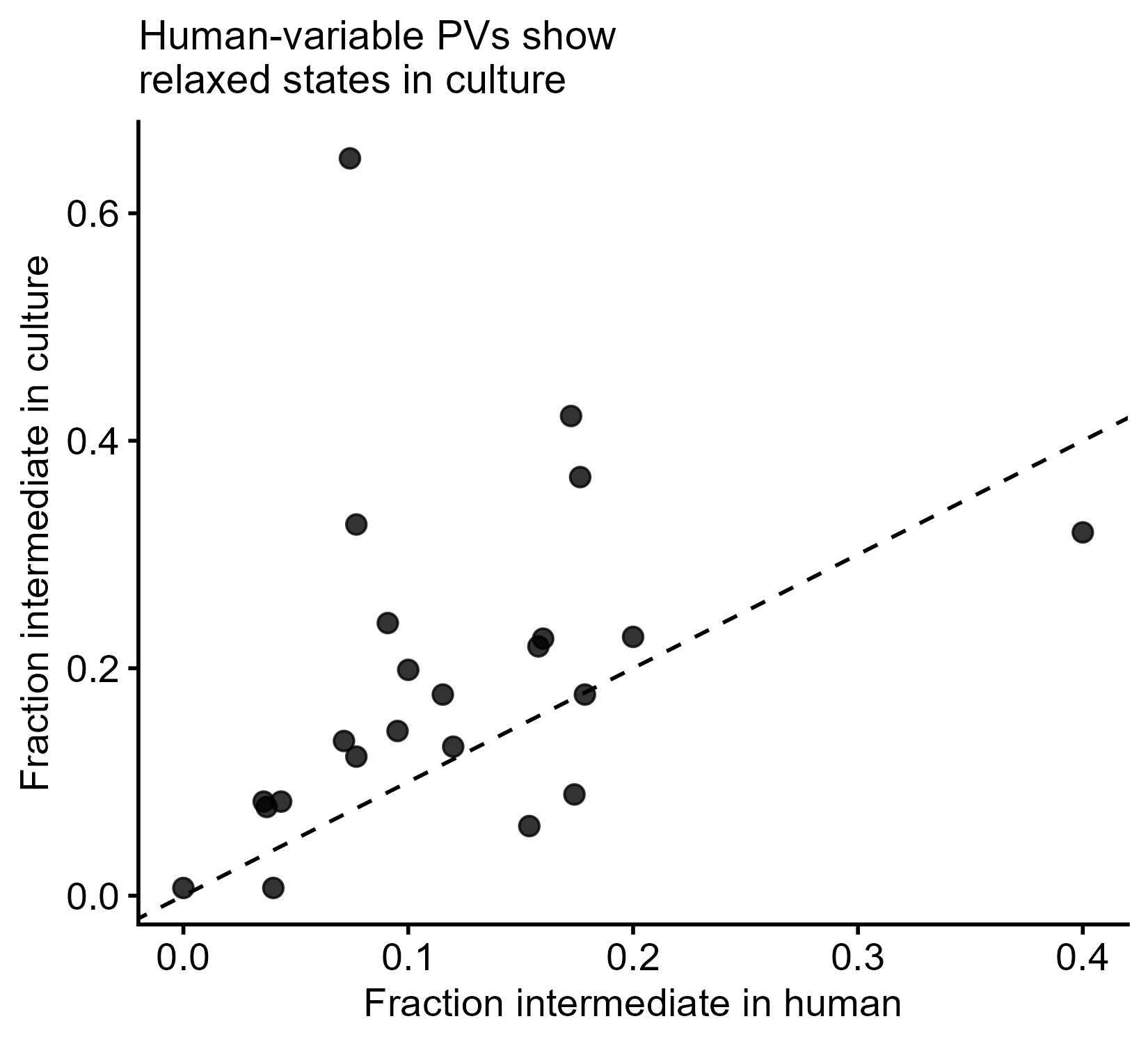

**Supplementary Fig. S7 | Human-variable gPV loci show less organized orientation states following cultivation.**

**(A)** Distribution of g1 orientation frequencies across human-variable gPV loci in fecal samples and cultured isolates, showing increased representation of intermediate orientation states in culture. **(B)** Fraction of samples with intermediate orientations (20–80% reads in g1 orientation) for each human-variable gPV locus in human samples and cultures. The dashed line indicates equality between the two conditions; points above the line indicate a higher fraction of intermediate states in culture. Across loci, intermediate states were more frequent in culture (two-sided paired Wilcoxon signed-rank test, P = 0.011).

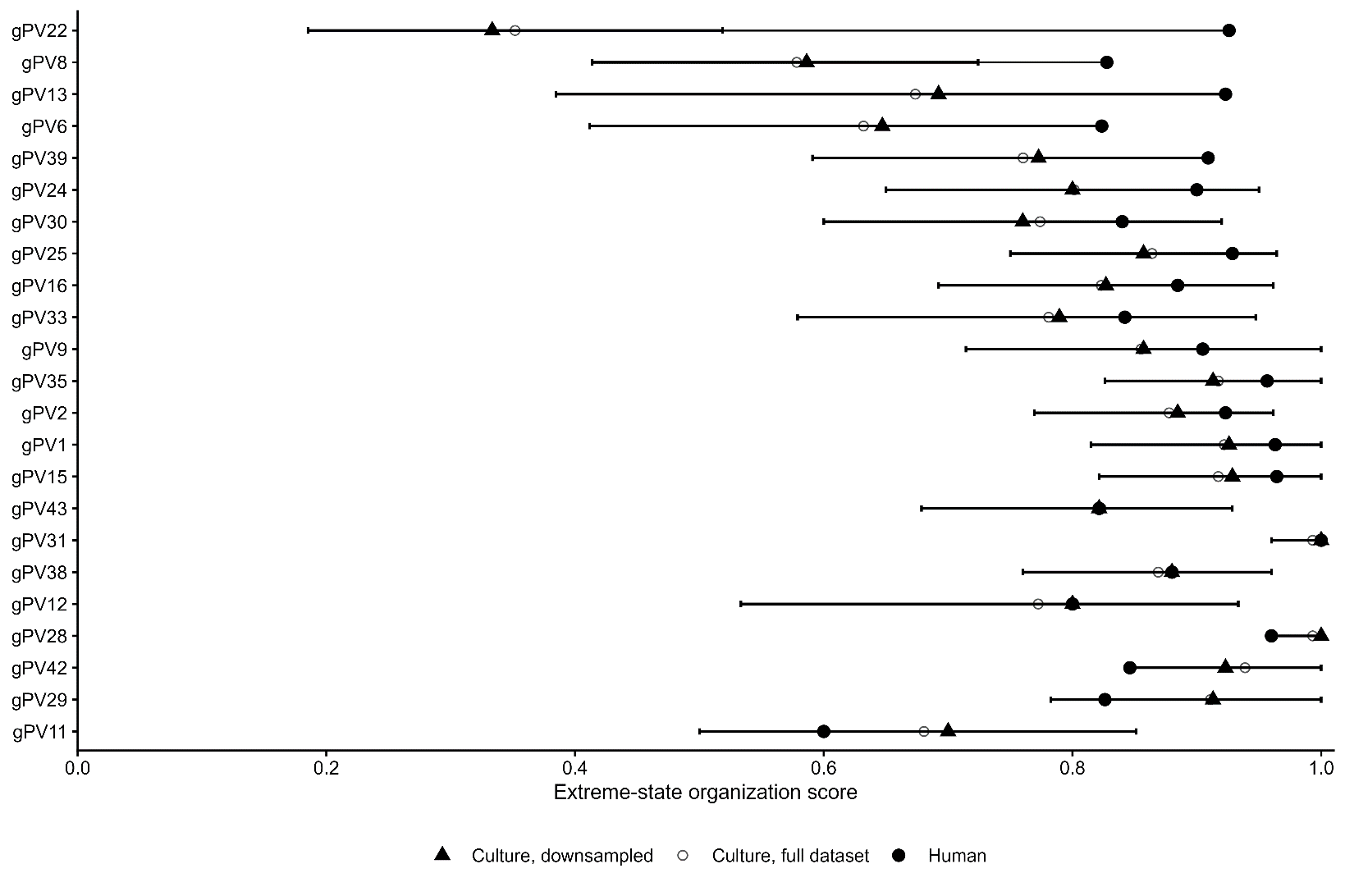

**Supplementary Fig. S8 | Reduced extreme-state organization of gPV loci in culture is robust to differences in sample size.**

Extreme-state organization scores for individual human-variable gPV loci in human samples (filled circles), the full cultured-isolate dataset (open circles), and cultured isolates after downsampling to match the number of human samples (triangles). Downsampled culture estimates remain generally lower than those observed in human samples, indicating that the reduced organization of gPV states in culture is not explained by the larger number of cultured isolates.

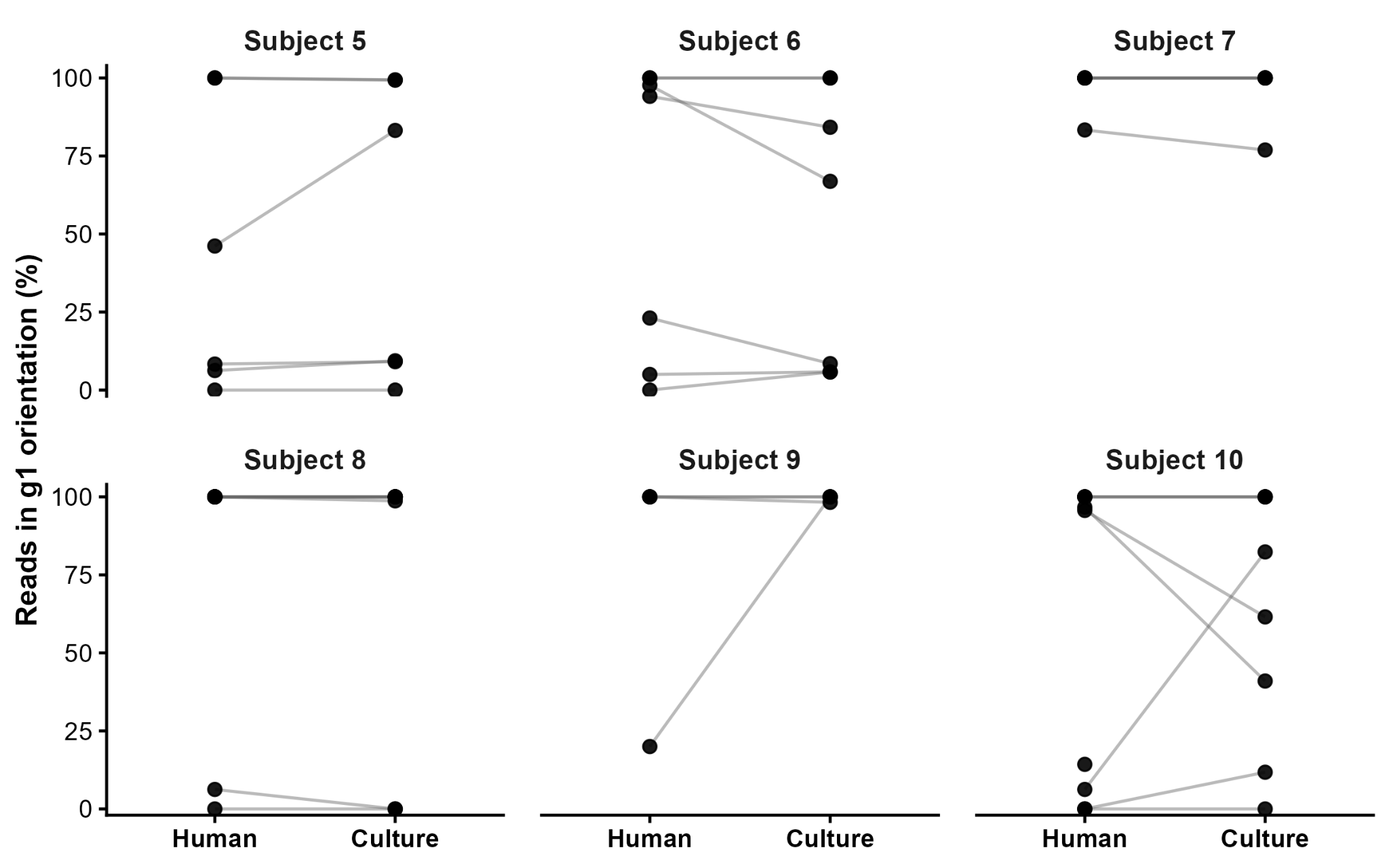

**Supplementary Fig. S9 | Changes in gPV orientation following isolation and cultivation in *A. massiliensis* strains.**

gPV orientations measured directly in human samples and after cultivation of matched isolates from six subjects. Lines connect measurements of the same gPV locus before and after cultivation.

**A**

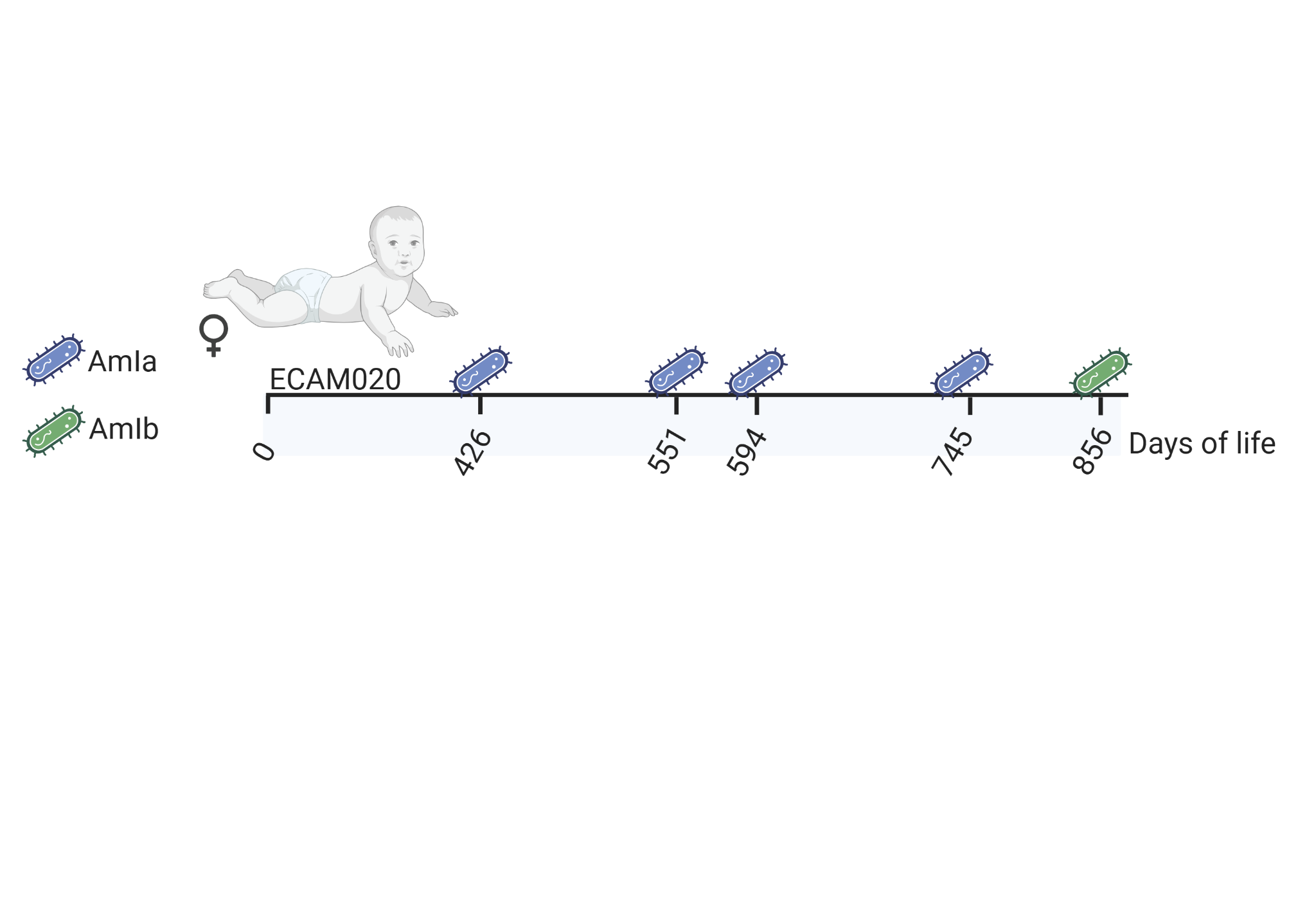

**B**

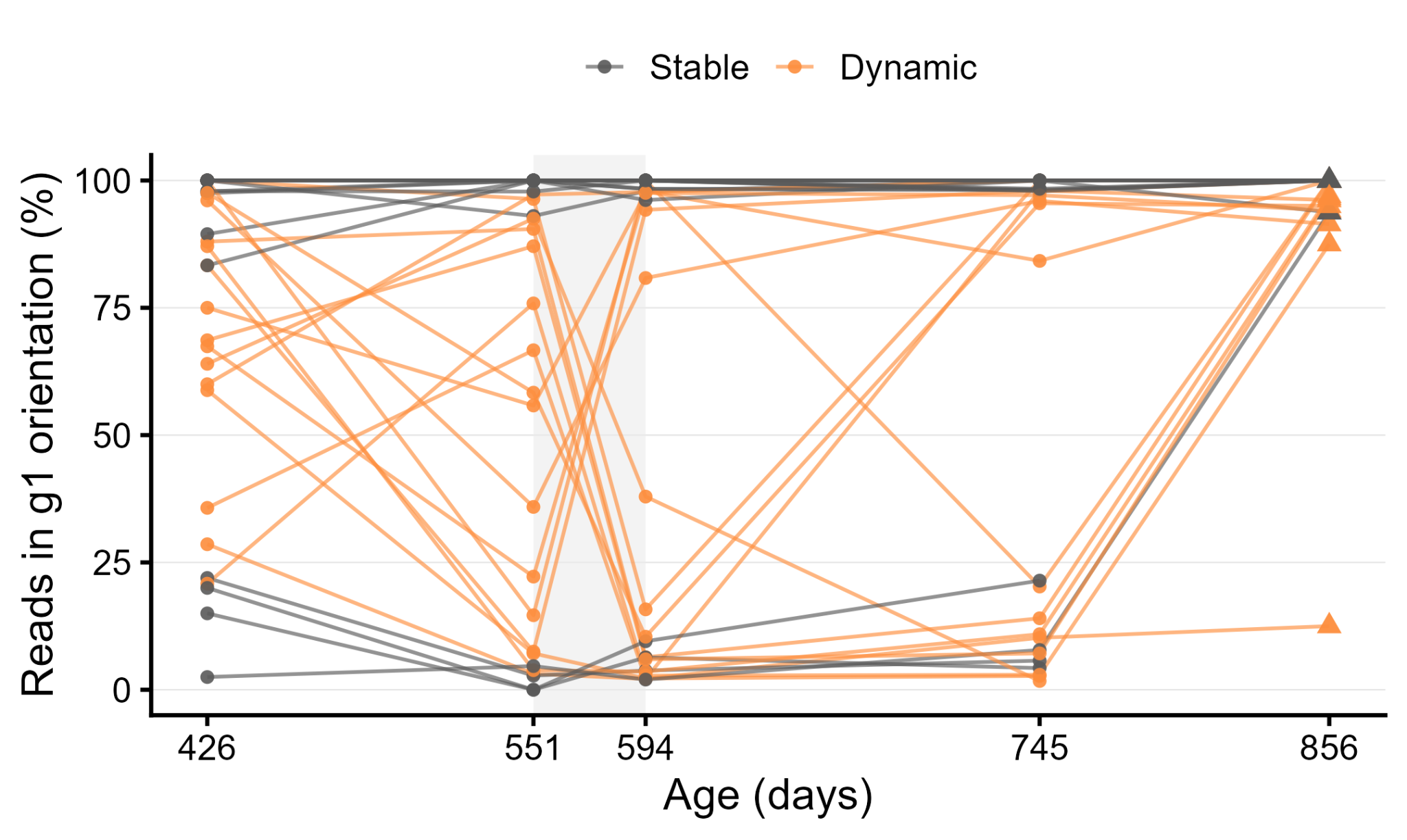

**Supplementary Fig. S10 | Longitudinal sampling of infant ECAM20.**

**(A)** Schematic representation of longitudinal sampling of subject ECAM20^44^ from 426 to 856 days of life. Colors indicate the detected *A. muciniphila* phylogroup (AmIa or AmIb) at each sampled timepoint. **(B)** Trajectories of individual gPV loci in ECAM20 across five longitudinal timepoints spanning 426–856 days of life. Lines connect measurements of the same gPV locus across consecutive samples. Loci are classified as stable or dynamic if there was more than 30% difference in gPV orientation at any timepoint. Colors indicate classification as stated in the legend. Shape indicates strain identity, with a different strain detected at the final timepoint.

**A**

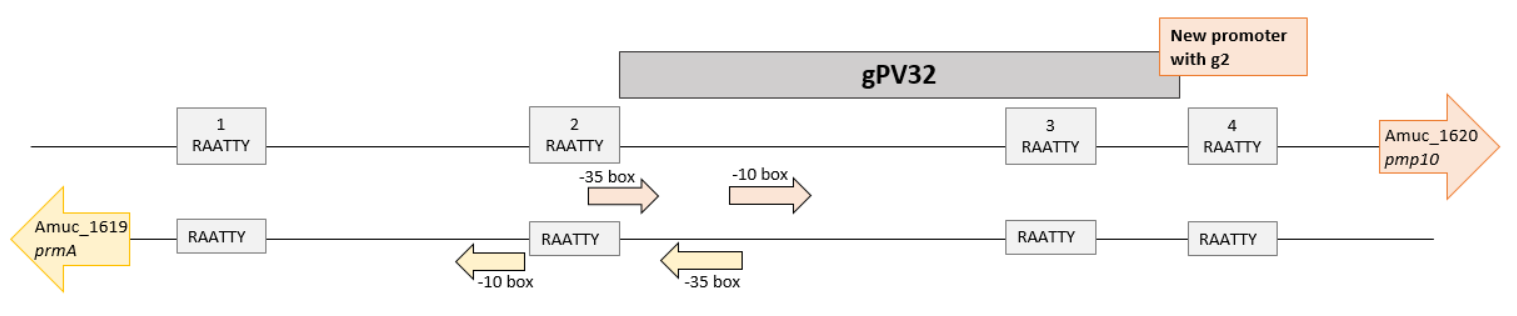

**B**

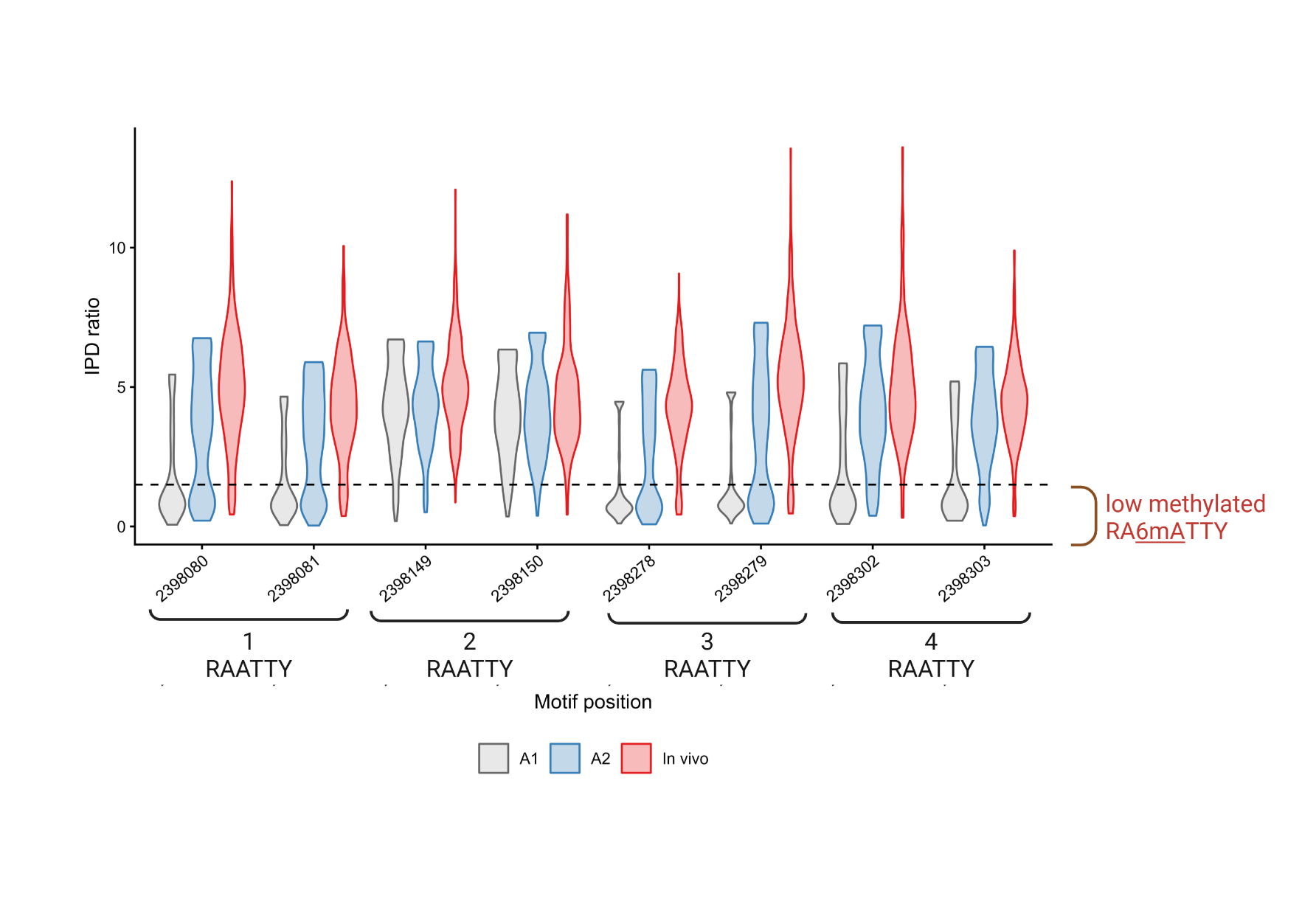

**Supplementary Fig. S11 | Differential single-site RA6mATTY methylation at a highly constrained gPV locus.**

**(A)** Schematic representation of the intergenic region containing gPV32, one of the highly constrained gPV loci identified in the human metagenomic analysis. The regulatory region between Amuc_1619 and Amuc_1620 contains four RA6mATTY motifs showing differential methylation. Two RA6mATTY motifs flank the inverted repeats, suggesting a potential link between methylation and regulation of gPV32 orientation. **(B)** Violin plots showing single-read IPD ratios at the four RA6mATTY motifs surrounding gPV32 in A1, A2 and in vivo samples. The dashed line indicates the IPD ratio threshold used to distinguish low-methylation signals.

**A	B**

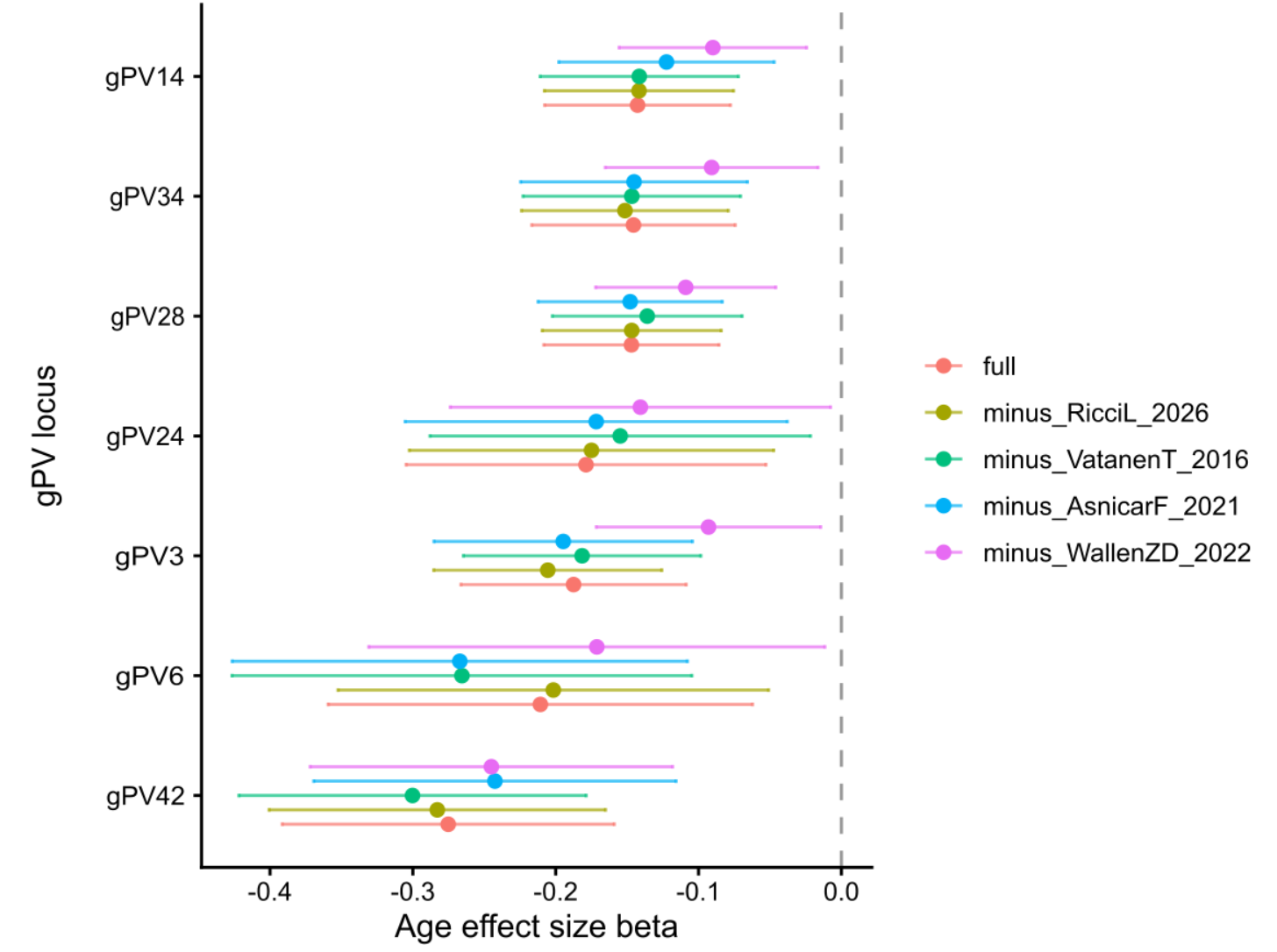

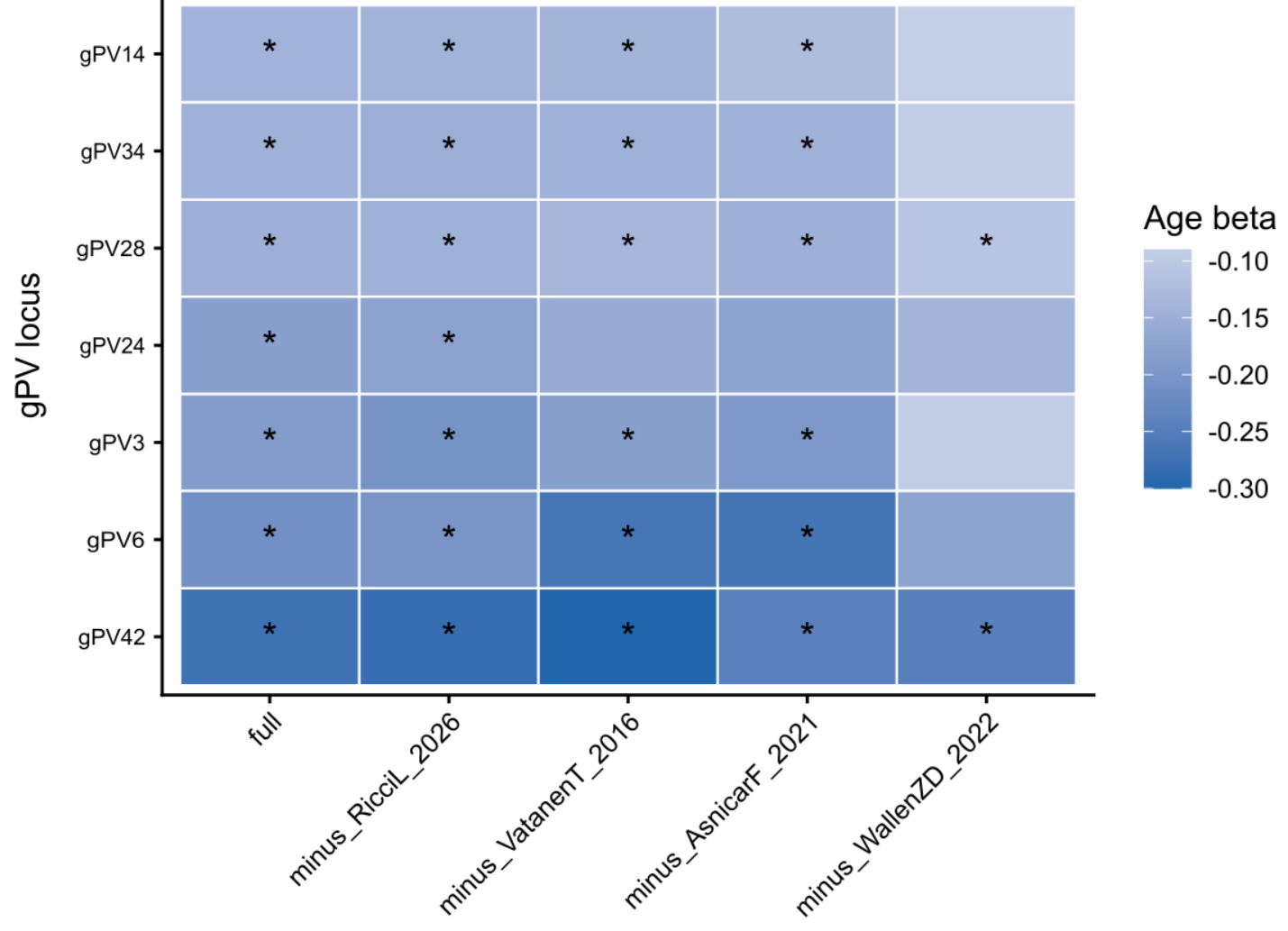

**Supplementary Fig. S12 | Robustness of age-associated gPV orientations across cohorts.**

Leave-one-study-out analysis of the seven gPV loci significantly associated with age in the full multivariable model. **(A)** Estimated age-effect coefficients (β) and 95% confidence intervals for the full dataset and after sequential exclusion of each study. **(B)** Corresponding age-effect coefficients across analyses; asterisks indicate FDR-significant associations (FDR < 0.05). All seven gPVs retained negative age-effect estimates across leave-one-study-out analyses, with 6/7 remaining FDR-significant in at least four of five analyses.

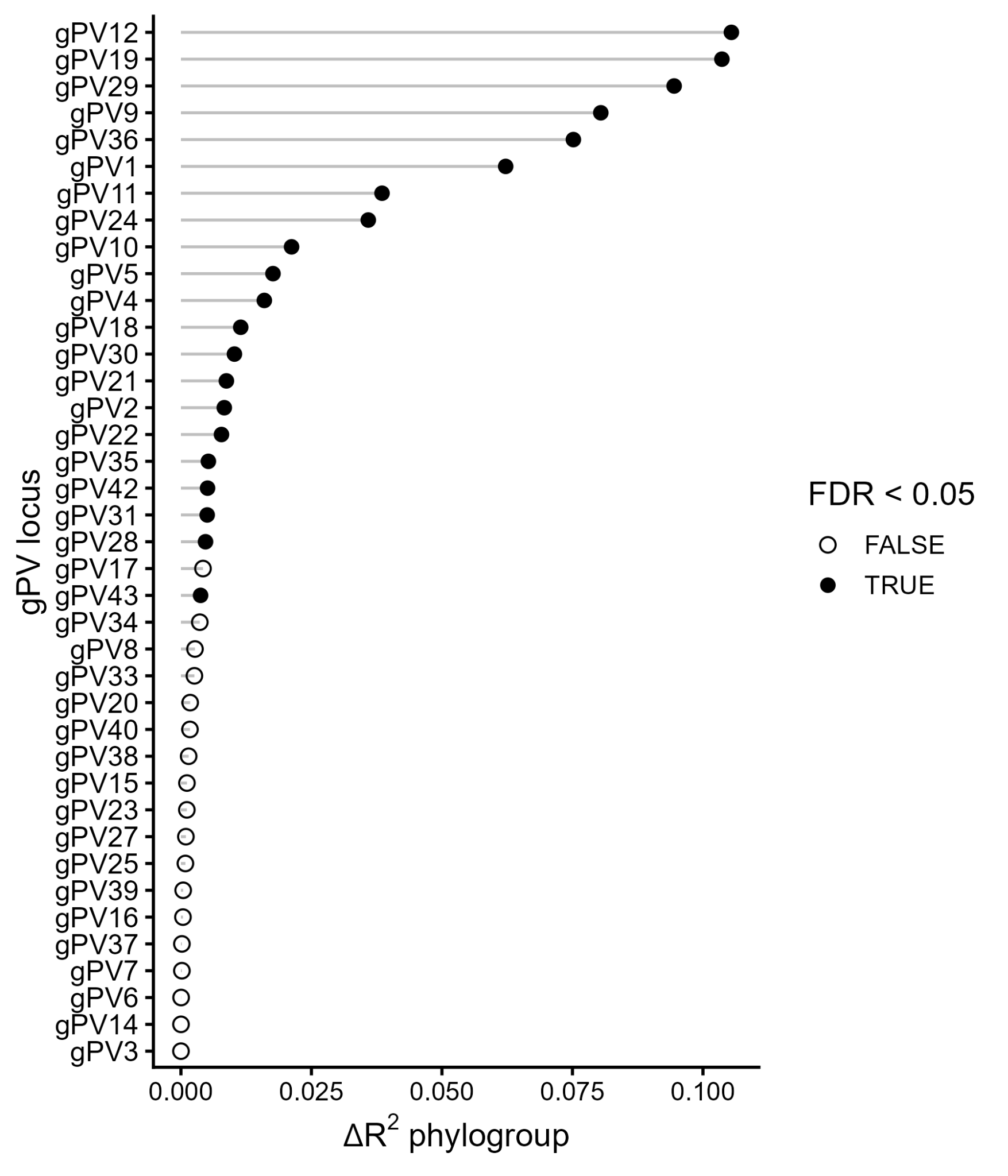

**Supplementary Fig. S13 | Contribution of Amuc phylogroup to gPV orientation across human samples.**

Increase in variance explained (ΔR²) by Amuc phylogroup for each gPV locus in the multivariable models. Filled circles indicate significant phylogroup associations after FDR correction (FDR < 0.05), and open circles indicate non-significant associations. Phylogroup effects varied substantially across loci, with the largest contribution observed for gPV12 (ΔR² = 0.105).

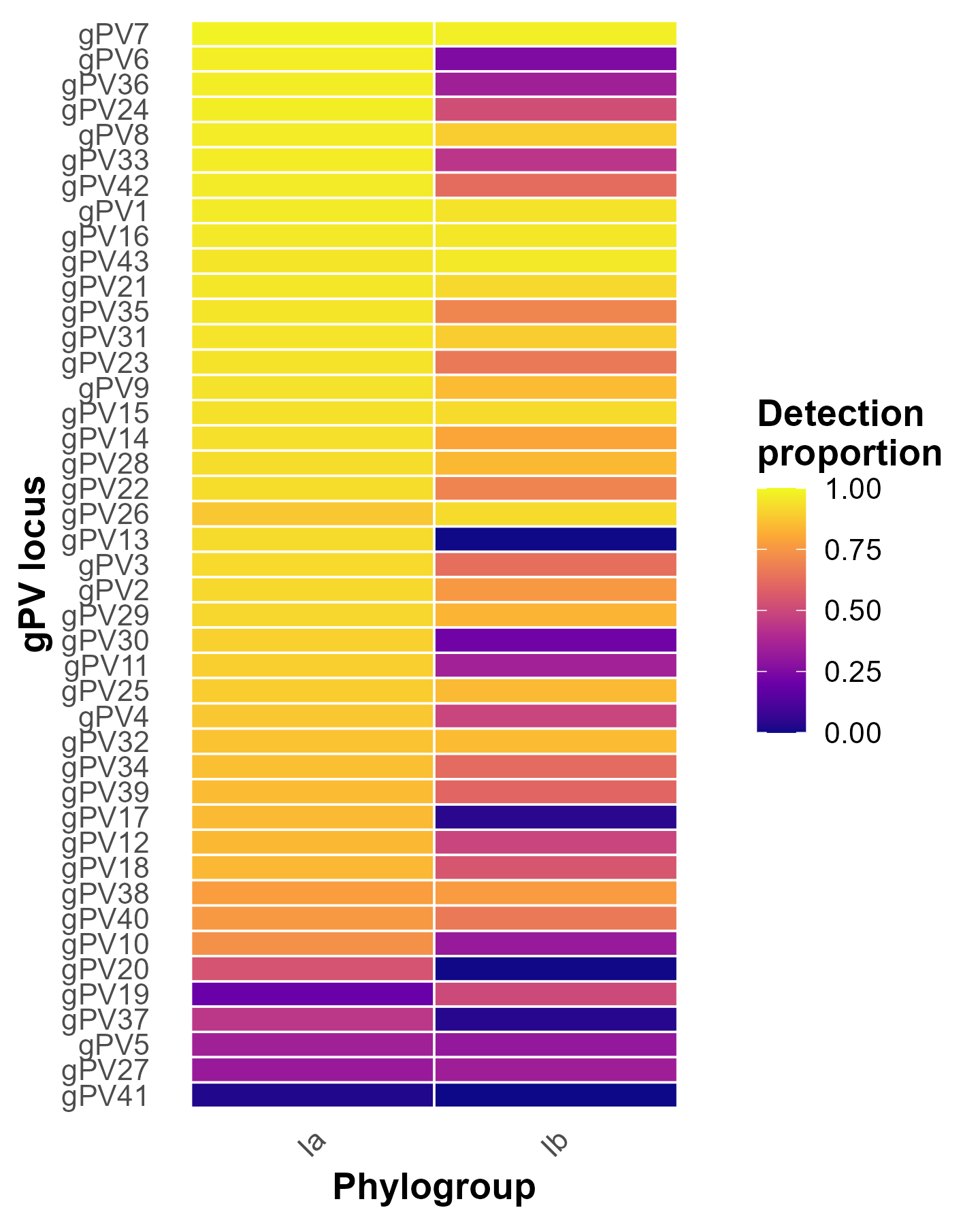

**Supplementary Fig. S14 | Detection of gPV loci across Amuc phylogroups.**

Detection proportion of individual gPV loci across human metagenomic samples assigned to Amuc phylogroups Ia and Ib. A locus was considered detected when sufficient reads mapped to the gPV region to pass the filtering criteria used for orientation analysis (Methods). Several loci differed in detection frequency between phylogroups, whereas others were similarly detected across both lineages.

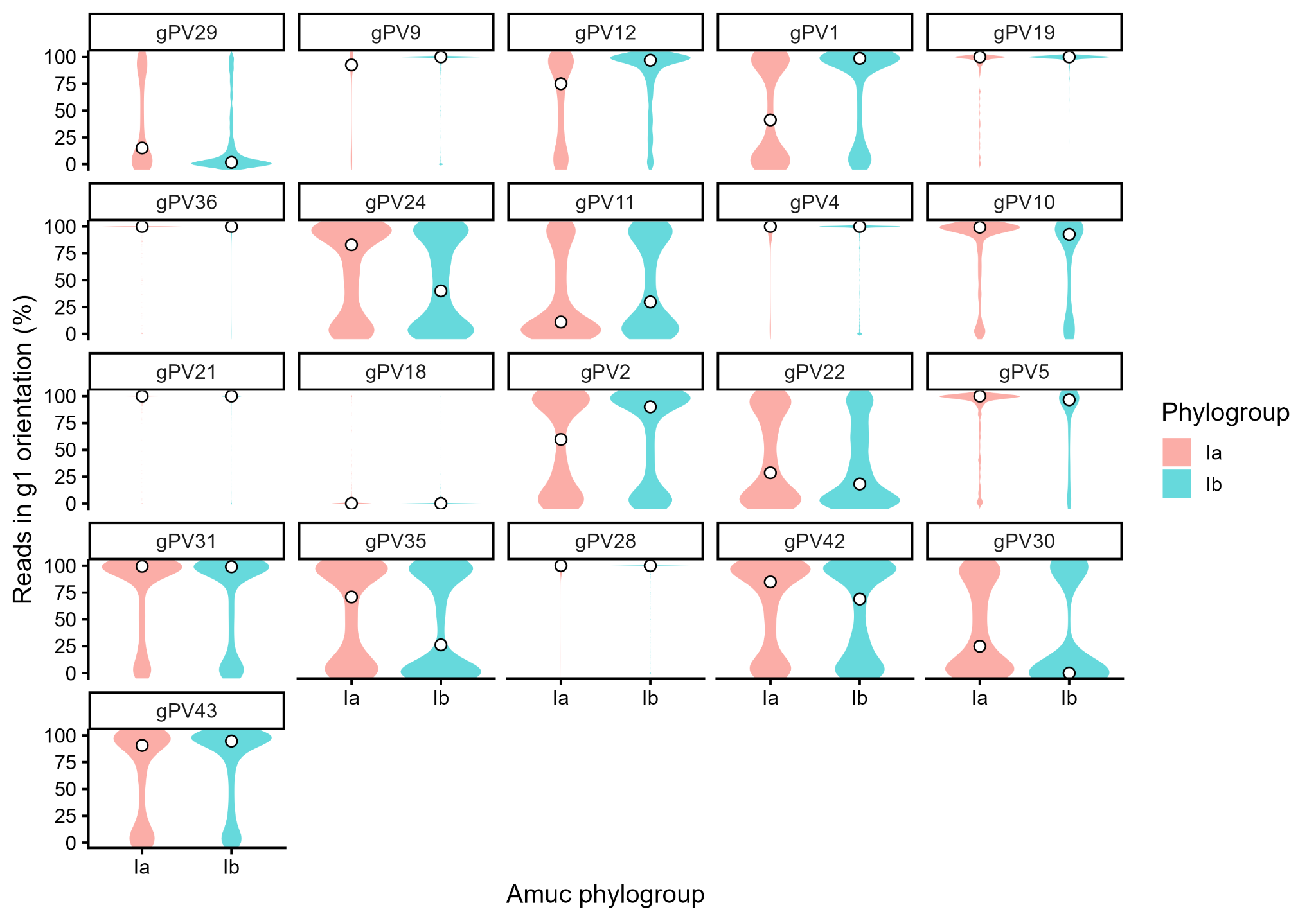

**Supplementary Fig. S15 | gPV orientation distributions across *A. muciniphila* phylogroups.**

Distribution of g1 orientation frequencies for individual gPV loci in human metagenomic samples, stratified by *A. muciniphila* phylogroups Ia and Ib. Violin plots show the distribution of reads in the g1 orientation across samples; open circles indicate median values. Despite differences between phylogroups at several loci, substantial within-phylogroup variation was observed across gPVs.

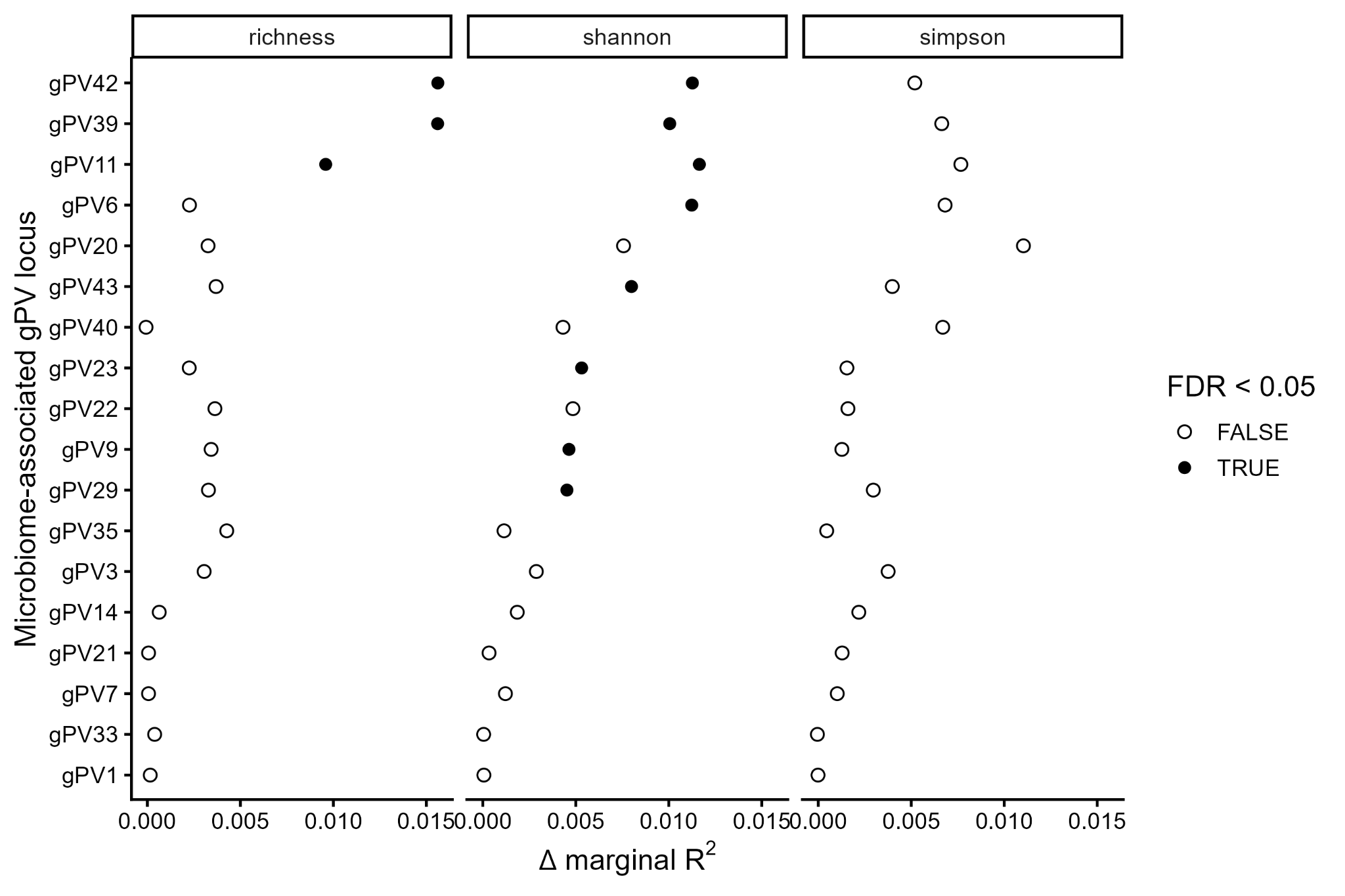

**Supplementary Fig. S16 | Associations between gPV orientation and gut microbiome alpha diversity.**

Associations between gPV orientation and three measures of microbiome alpha diversity (richness, Shannon diversity and Simpson diversity) for the 18 gPV loci associated with overall microbiome composition. Points show the increase in marginal R² (ΔR²) attributable to each alpha-diversity metric; filled circles indicate significant associations after FDR correction (FDR < 0.05), and open circles indicate non-significant associations. Eight of the 18 gPV loci were significantly associated with at least one alpha-diversity metric.

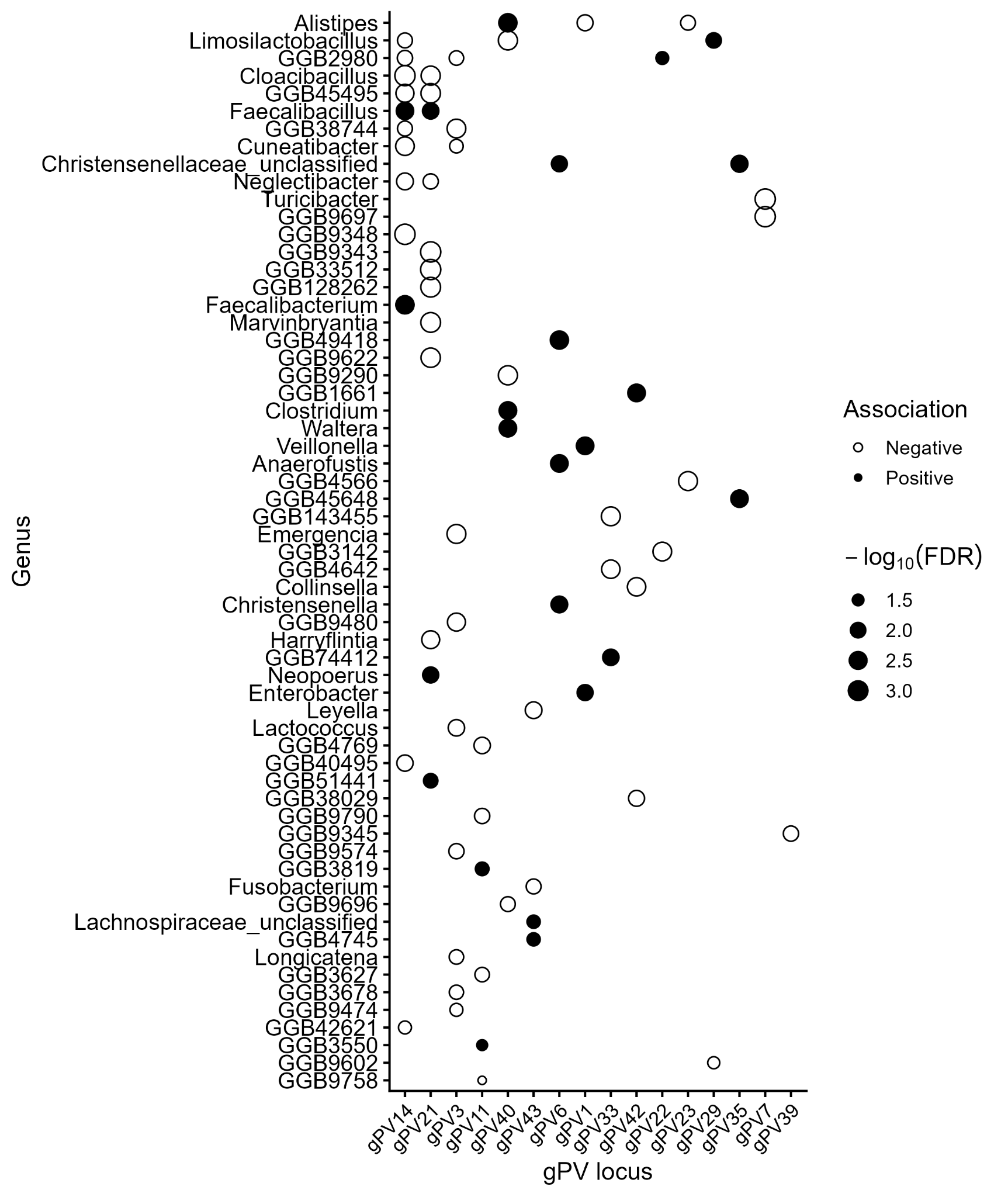

**Supplementary Fig. S17 | Genus-level microbiome associations with gPV orientation.**

Significant associations between gPV orientation and individual bacterial genera after adjustment for overall microbiome composition (PCo1 and PCo2). Columns represent gPV loci and rows represent genera. Filled and open circles indicate positive and negative associations, respectively, and point size represents −log10(FDR). Only associations significant after FDR correction (FDR < 0.05) are shown. In total, 74 significant associations involving 61 genera were identified across 16 of the 18 microbiome-associated gPV loci.

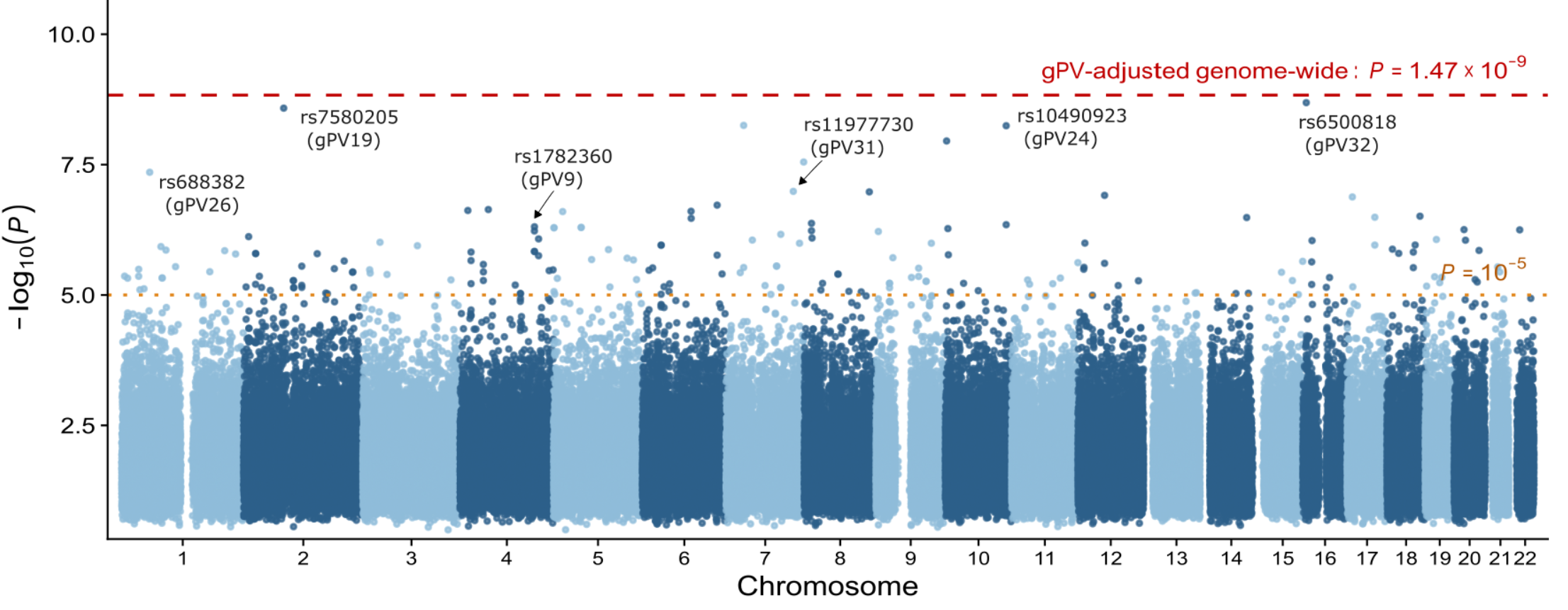

**Supplementary Fig. S18 | Genome-wide association between host genetic variants and *A. muciniphila* gPV profiles in the 500FG cohort.**

Manhattan plot showing associations between host genetic variants and 34 *A. muciniphila* gPV regions in 131 participants. Each SNP is represented by its strongest association across the tested gPV regions. The red dashed line indicates the gPV-adjusted genome-wide significance threshold (P = 1.47 × 10⁻⁹), and the orange dotted line indicates P = 1 × 10⁻⁵. No association reached the adjusted genome-wide significance threshold.

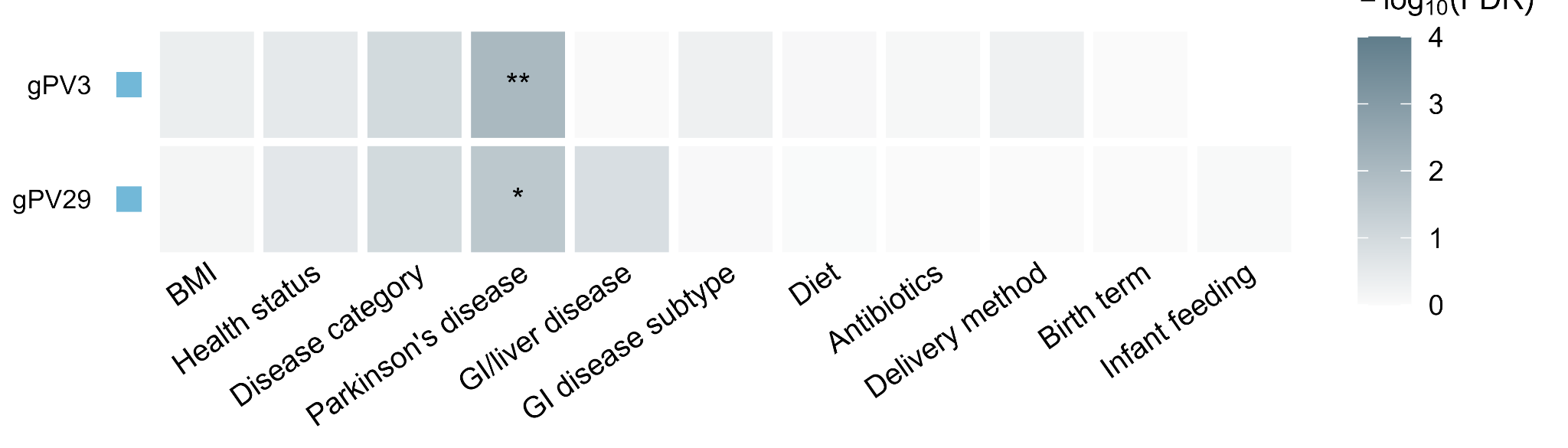

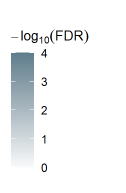

**Supplementary Fig. S19 | Associations between additional host, clinical and environmental factors and gPV orientation.**

Summary of associations between gPV orientation and additional host, clinical and environmental covariates. Color intensity represents −log10(FDR), with asterisks indicating associations significant after FDR correction (*FDR < 0.05; **FDR < 0.01). Only gPV loci with at least one significant association are shown. Significant associations were limited to Parkinson’s disease, involving gPV3 and gPV29.

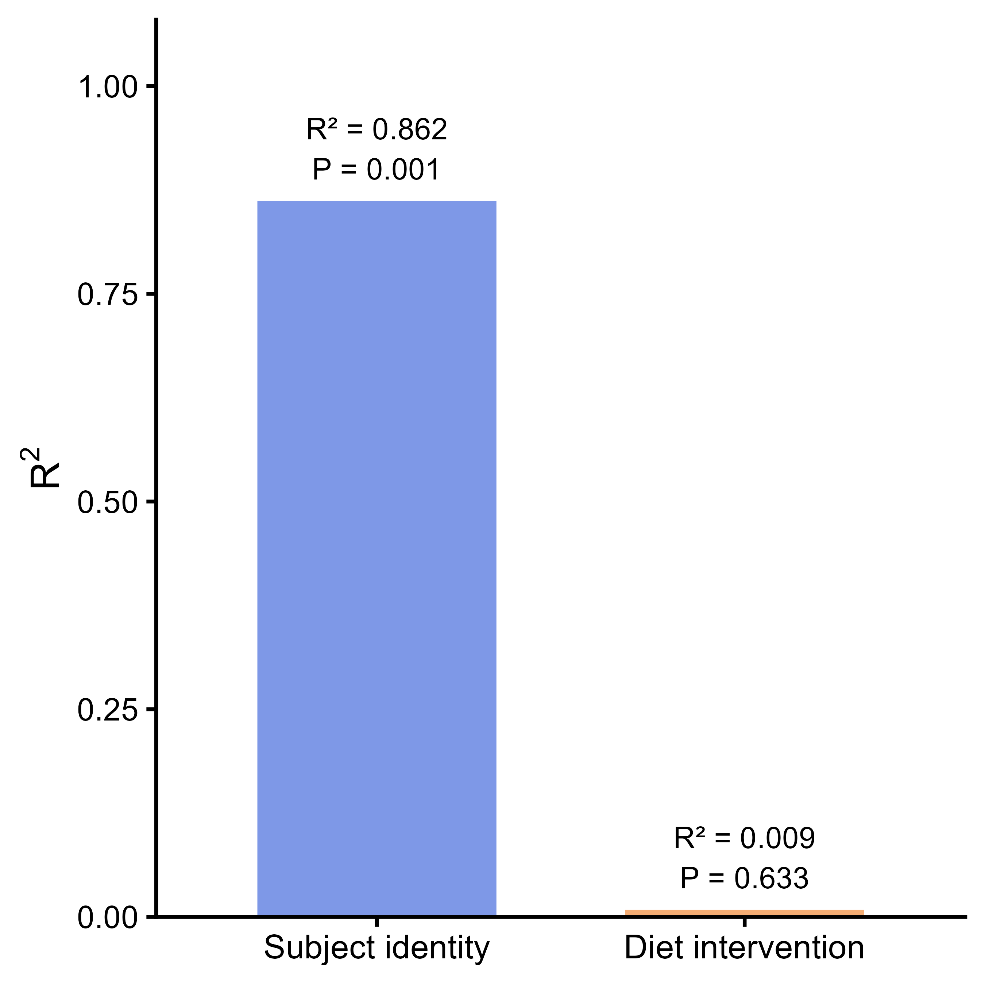

**Supplementary Fig. S20 | Association of individual identity and dietary intervention with gPV profiles in a dietary intervention study.**

PERMANOVA R² for individual identity and diet in the HansenLBS_2018 cohort, restricted to individuals sampled under both low- and high-gluten diets. Diet significance was assessed using permutations restricted within individuals. P values are shown above bars.

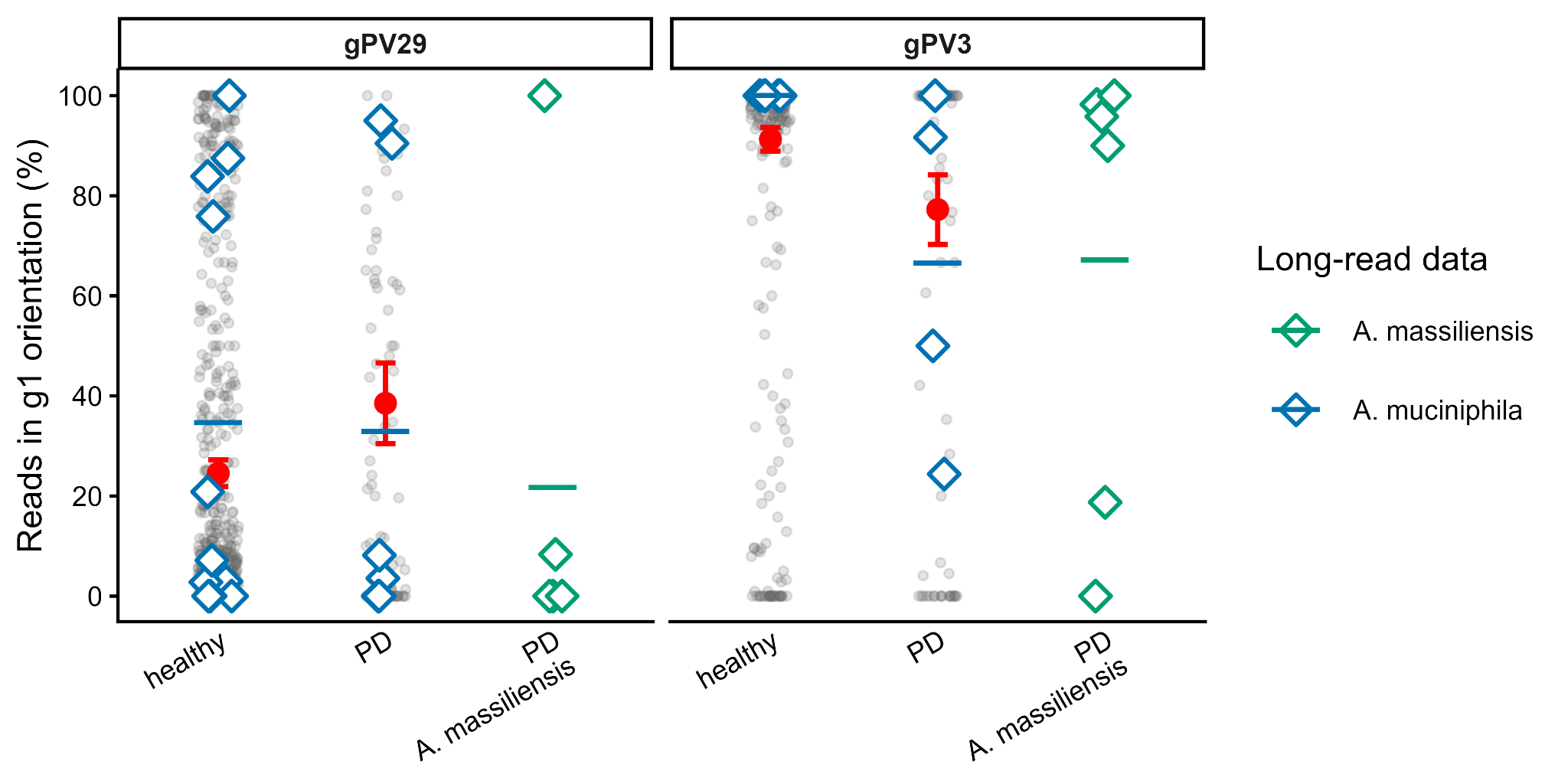

**Supplementary Fig. S21 | Parkinson’s disease-associated gPV orientations in human metagenomic and long-read datasets.**

Distribution of g1 orientation frequencies for gPV29 and gPV3 in public human metagenomes from healthy individuals and individuals with Parkinson’s disease (PD). Grey points represent individual metagenomic samples, red points and error bars indicate group estimates and 95% confidence intervals, and blue horizontal lines indicate group medians. Available long-read samples are overlaid as diamonds for A. muciniphila (blue) and A. massiliensis (green), with corresponding horizontal lines indicating medians. Both loci were significantly associated with PD in the population-level analysis; the direction of the gPV3 association was also supported by the available long-read samples.

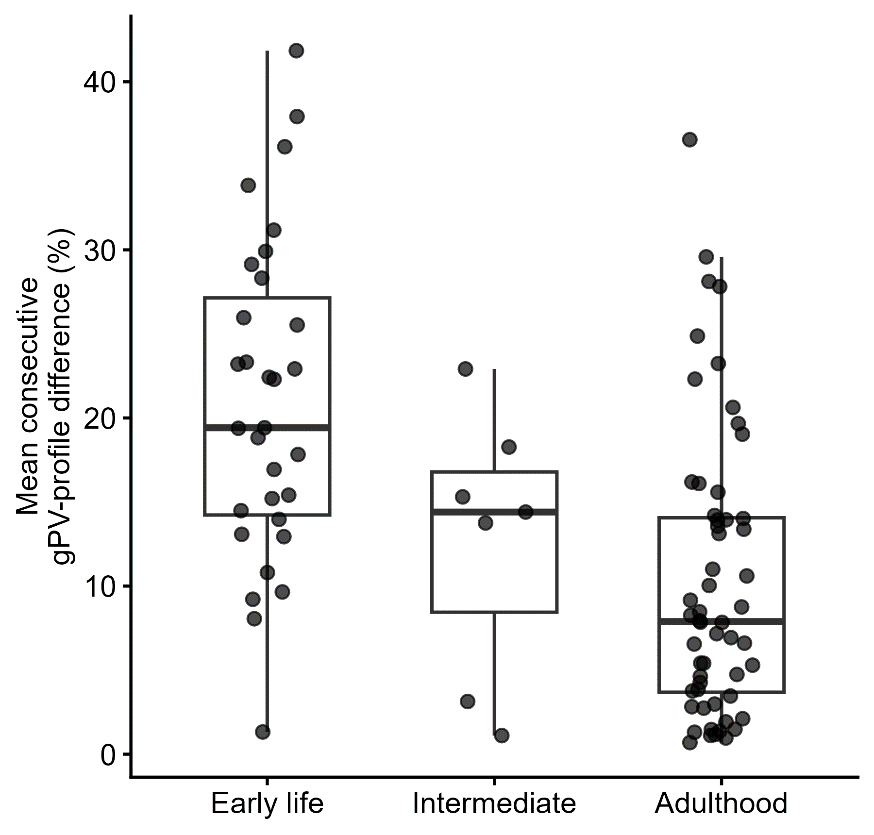

**Supplementary Fig. S22 | Age-associated differences in longitudinal gPV remodeling.**

Mean consecutive gPV-profile difference across persistent-strain longitudinal samples is shown for Early-life (<3 years; n = 31), Intermediate (3–17 years; n = 7), and Adulthood (≥18 years; n = 56) subjects. Each point represents one subject and summarizes the mean absolute gPV-profile difference across all eligible consecutive same-strain sample pairs.

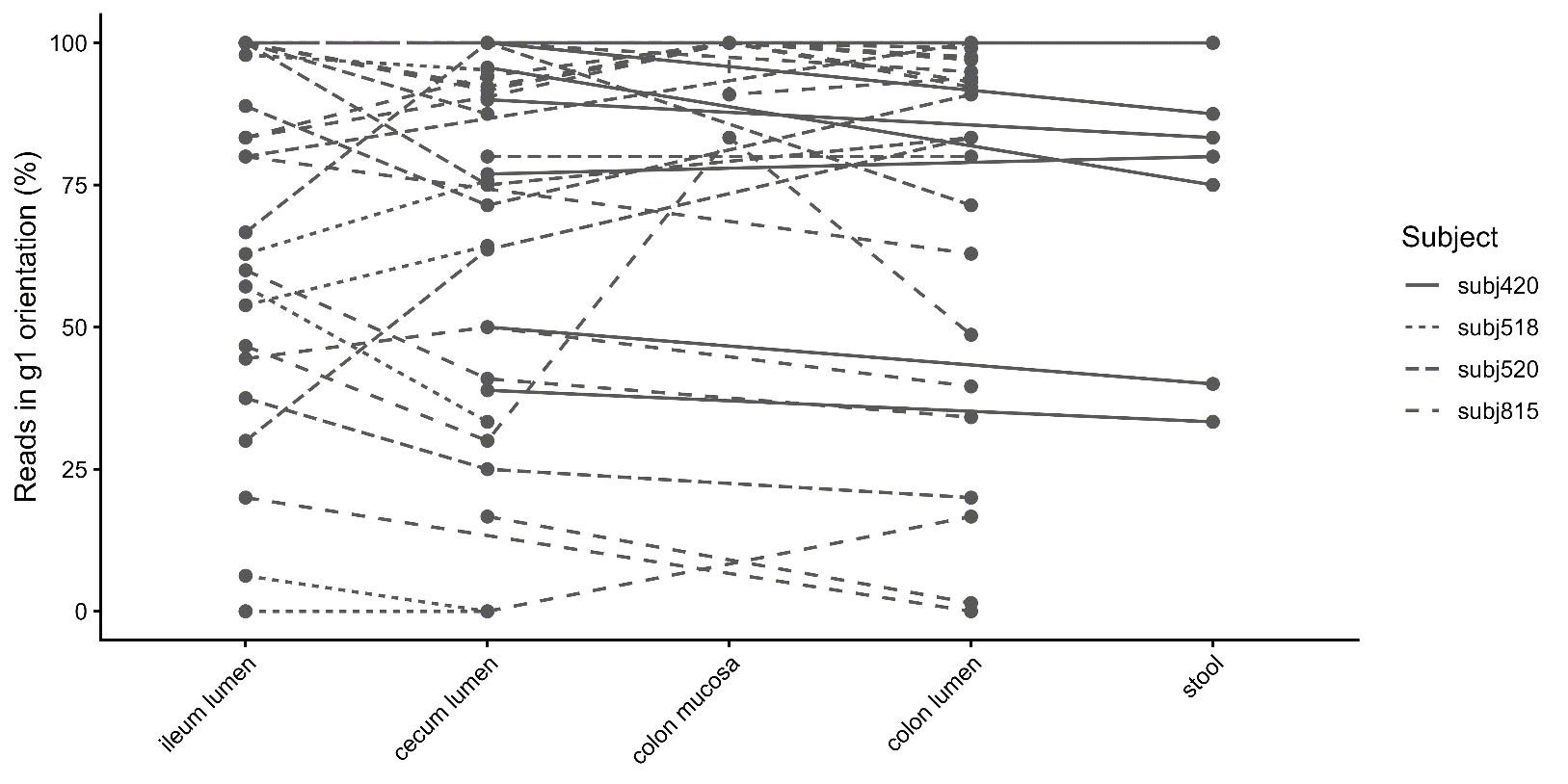

**Supplementary Fig. S23 | gPV orientations across gastrointestinal sites within individuals.**

gPV g1 orientation frequencies across samples collected from different gastrointestinal sites and feces within the same individuals from study ZmoraN_2018. Lines connect measurements of the same gPV locus across sites, with line type indicating individual subjects. g1 orientation frequencies were generally similar across gastrointestinal sites within individuals, with only a few larger fluctuations.

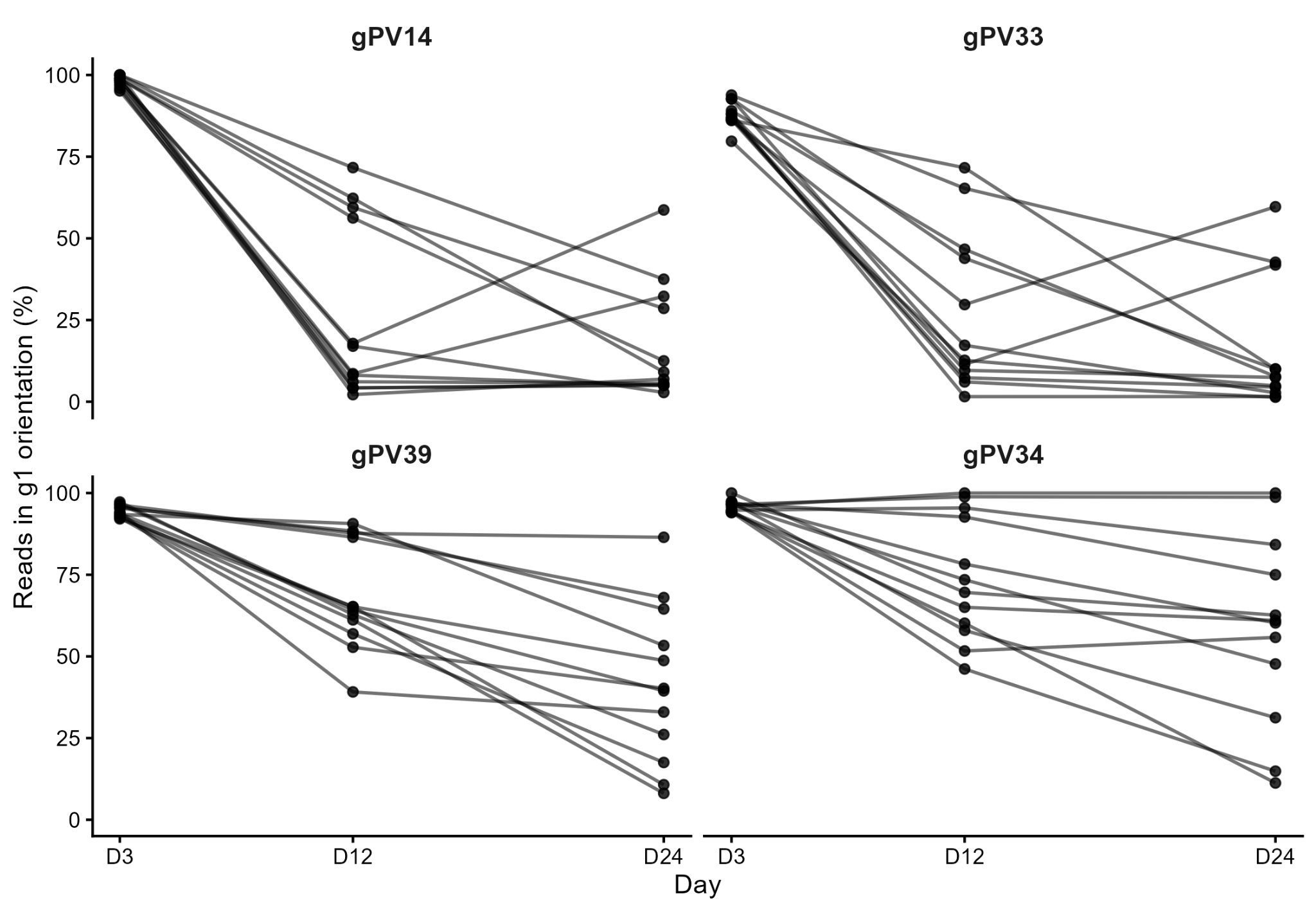

**Supplementary Fig. S24 | Longitudinal shifts in gPV orientation during mouse colonization.** Longitudinal g1 orientation frequencies for representative gPV loci showing substantial shifts during gastrointestinal colonization. Lines connect samples from the same animal across days 3, 12 and 24 after colonization. Each point represents the g1 orientation frequency in an individual mouse. Four gPV examples of longitudinal trajectories are shown.

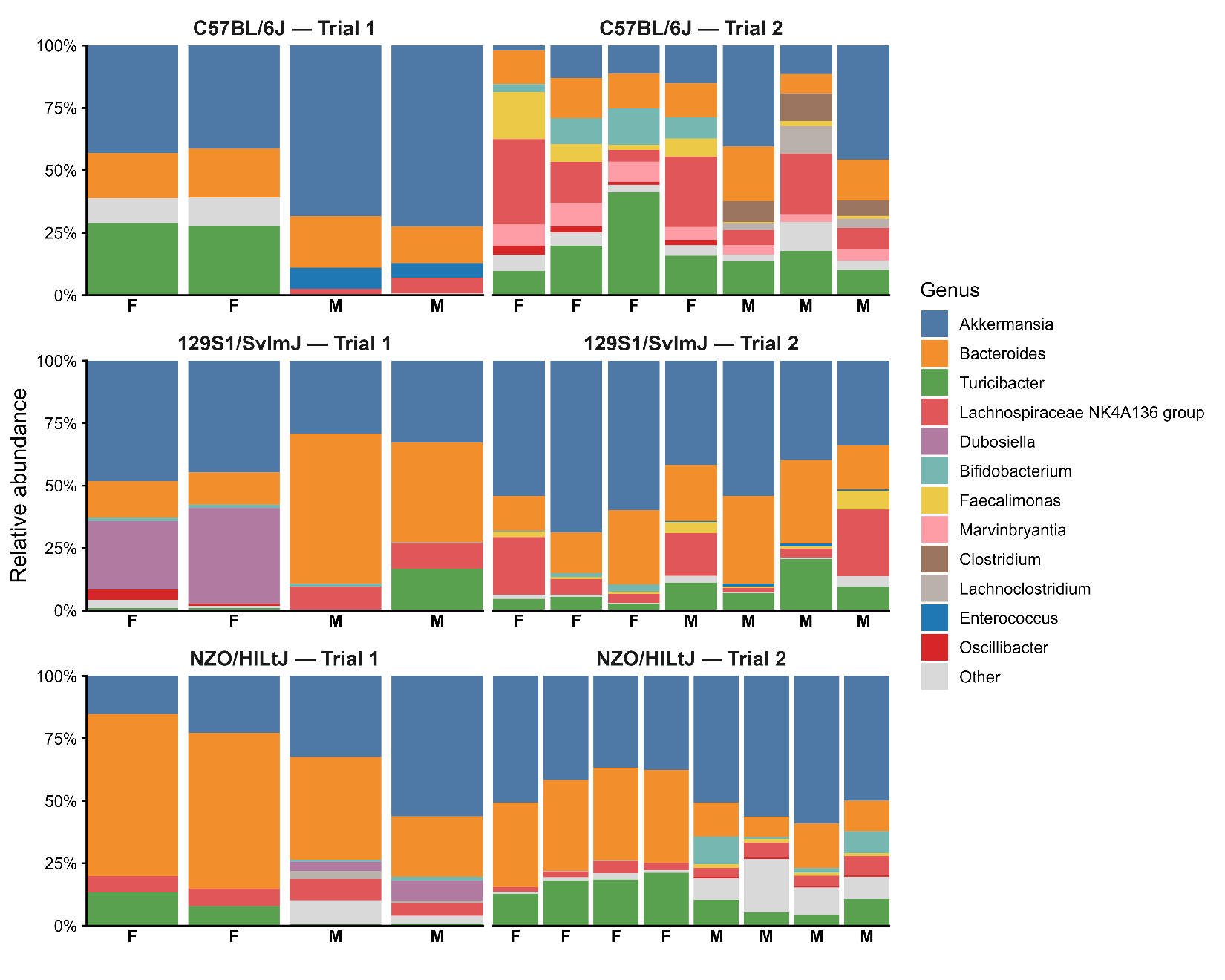

**Supplementary Fig. S25 | Genus-level microbiome profiles at the latest timepoint in mice included in Trial 1 and Trial 2 (host genetic background experiment).**

Bar plots show genus-level relative abundances, with each bar representing one mouse at the latest timepoint (~14 weeks). Each genotype is represented in a separate row, ordered from top to bottom: C57BL/6J, 129S1/SvImJ, and NZO/HlLtJ. Colors indicate bacterial genera, as shown in the legend. Below each bar, F and M indicate mouse sex (F, female; M, male). In each row, Trial 1 mice are shown on the left, and Trial 2 on the right. All Trial 1 mice received the same *Akkermansia*-free fecal slurry, while all Trial 2 mice received a different *Akkermansia*-free fecal slurry shared across Trial 2 mice. As illustrated in Fig. 4B and described in Methods, all mice were gavaged with *A. muciniphila* MucT (ATCC BAA-835) after microbiome recolonization.

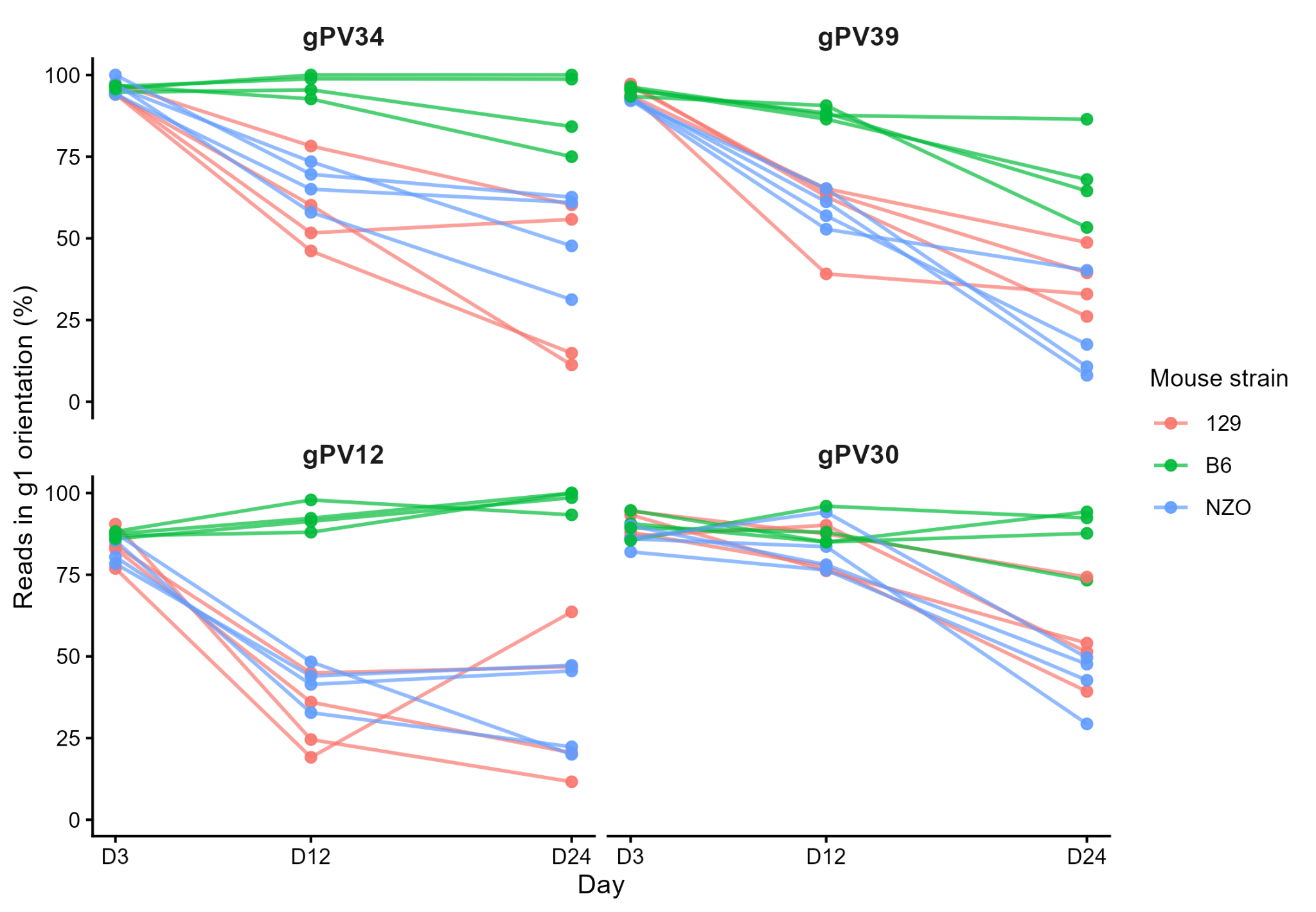

**Supplementary Fig. S26 | Host genotype-dependent longitudinal shifts in gPV orientation during mouse colonization.**

Longitudinal g1 orientation frequencies for representative gPV loci associated with host genotype. Lines connect samples from the same animal across days 3, 12 and 24 after colonization, with colors indicating mouse genotype (129S1/SvImJ, C57BL/6J and NZO/HlLtJ). Each point represents the g1 orientation frequency in an individual mouse. Distinct longitudinal trajectories across mouse genotypes illustrate host genetic background-dependent selection of gPV states.

**A**

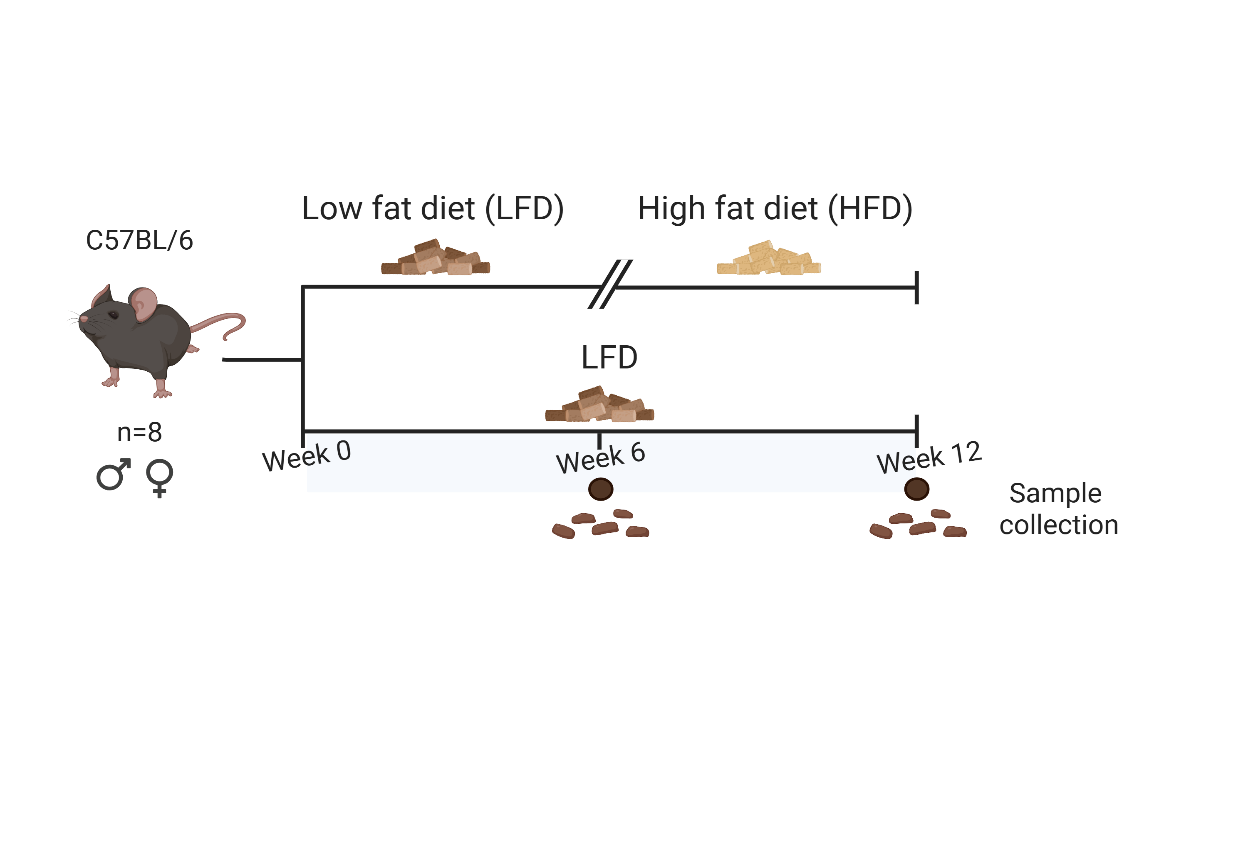

**B**

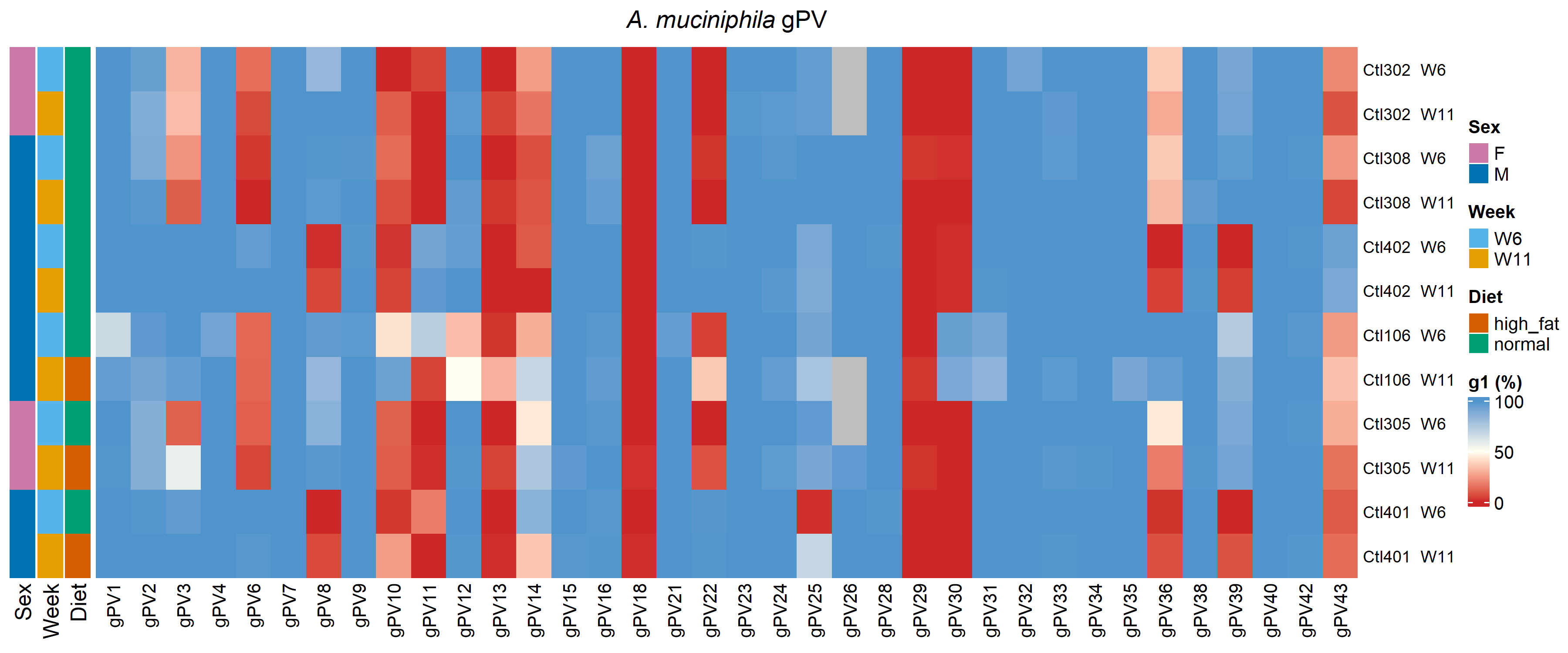

**C**

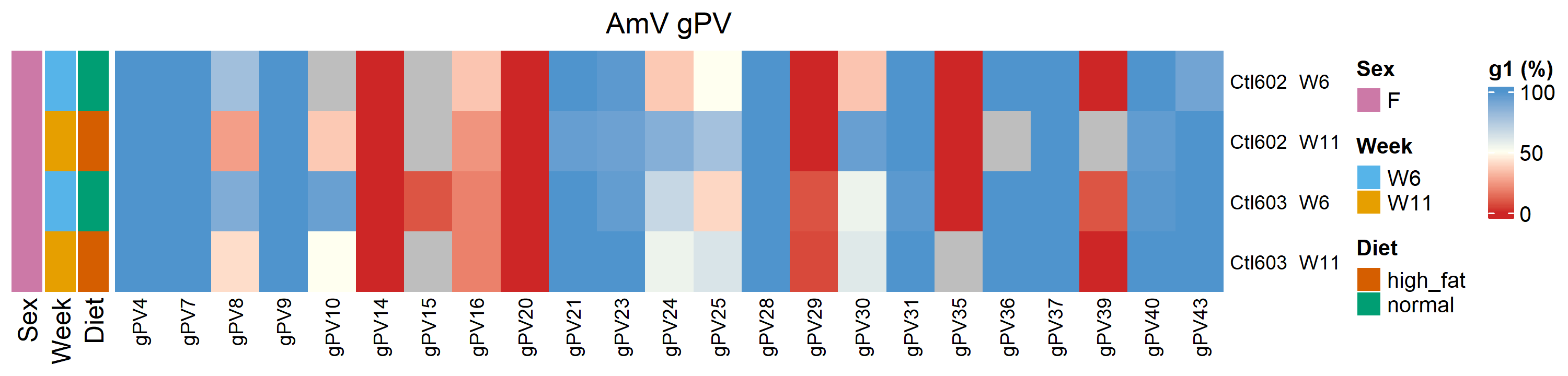

**Supplementary Fig. S27 | Diet-associated gPV dynamics in mice over prolonged time.**

**(A)** Experimental design. C57BL/6J mice were maintained on a low-fat diet (LFD) or switched from LFD to a high-fat diet (HFD), with fecal samples collected before and after the diet intervention. **(B,C)** gPV orientations at the two sampling points for two strains/species that were native colonizers in the tested mice, *A. muciniphila* **(B)** and AmV also known as proposed *A. ignis* **(C)**. Heatmaps show the percentage of reads in the g1 orientation; only gPVs with ≥10 supporting reads are shown.

**A**

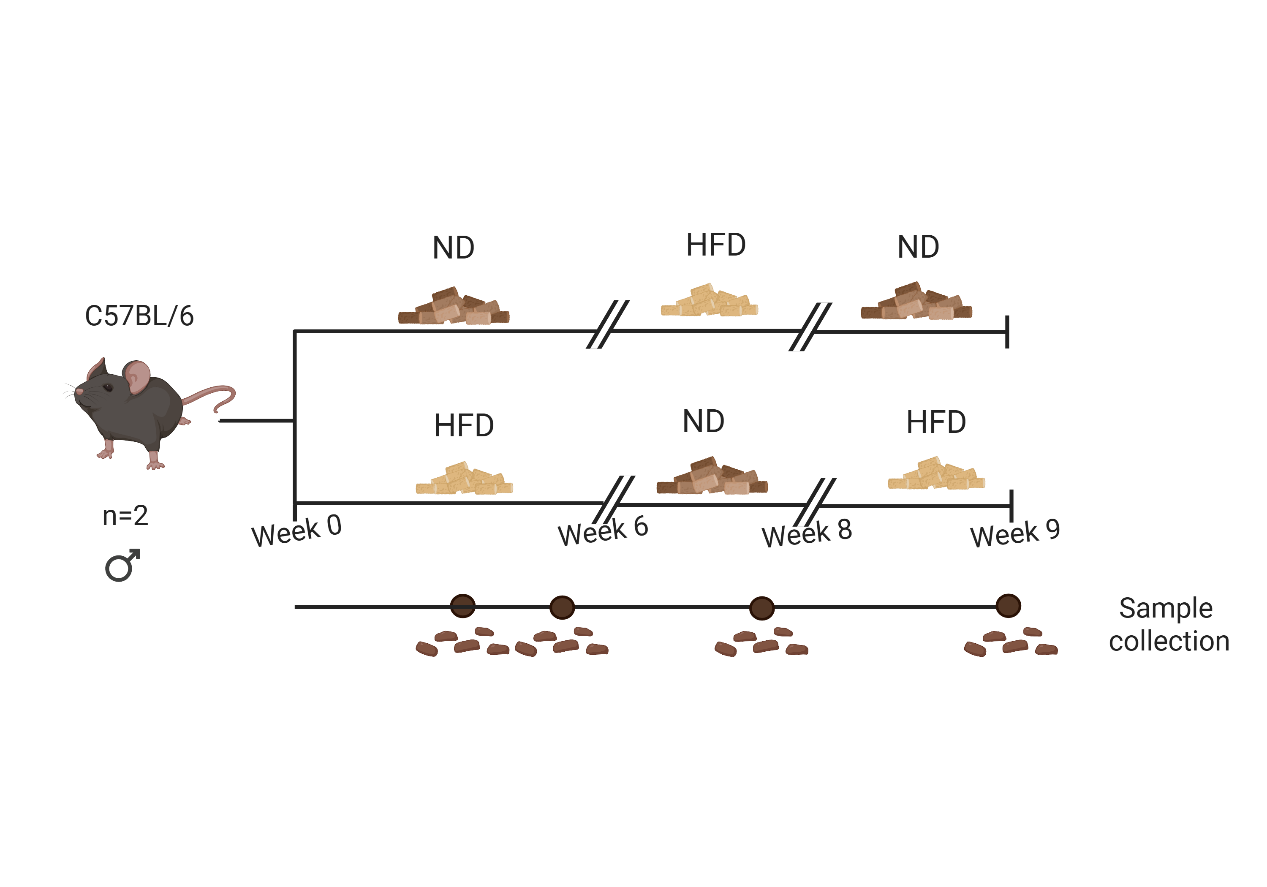

**B**

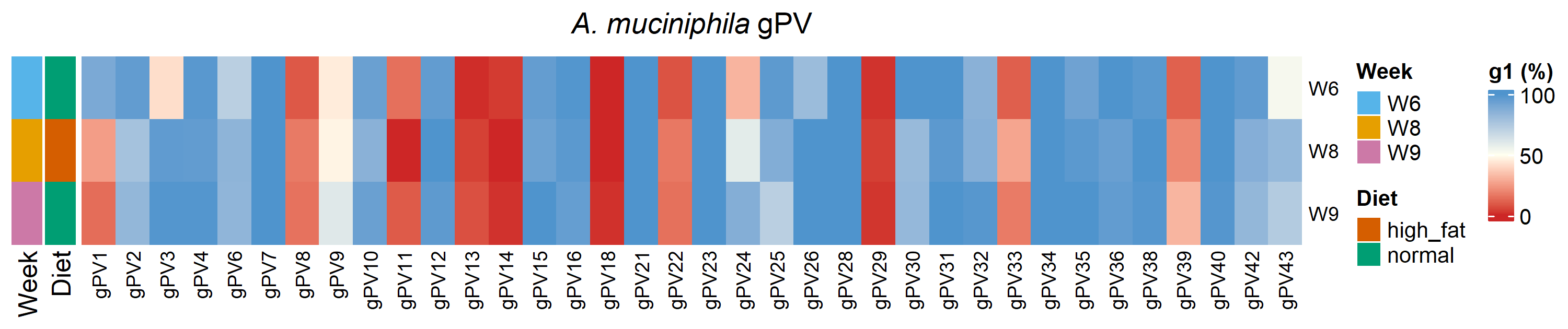

**C**

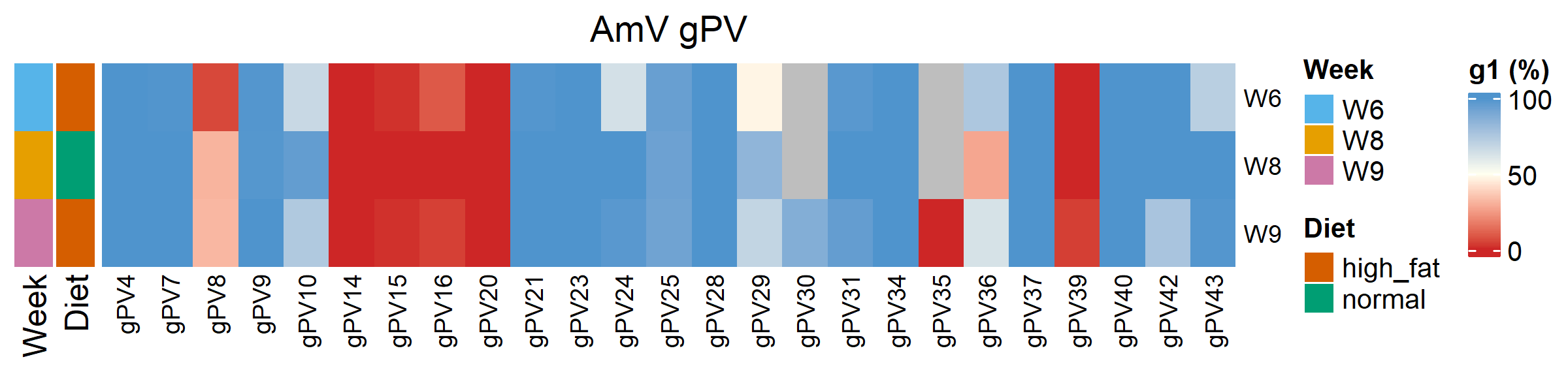

**Supplementary Fig. S28 | gPV dynamics during sequential diet switching in mice.**

**(A)** Experimental design. Two C57BL/6J mice underwent sequential switches between normal diet (ND) and high-fat diet (HFD), with fecal samples collected at weeks 6, 8 and 9. **(B,C)** gPV orientations across the three sampling points for *A. muciniphila* **(B)** and AmV **(C)**. Heatmaps show the percentage of reads in the g1 orientation; cells represent gPV calls supported by ≥10 reads.

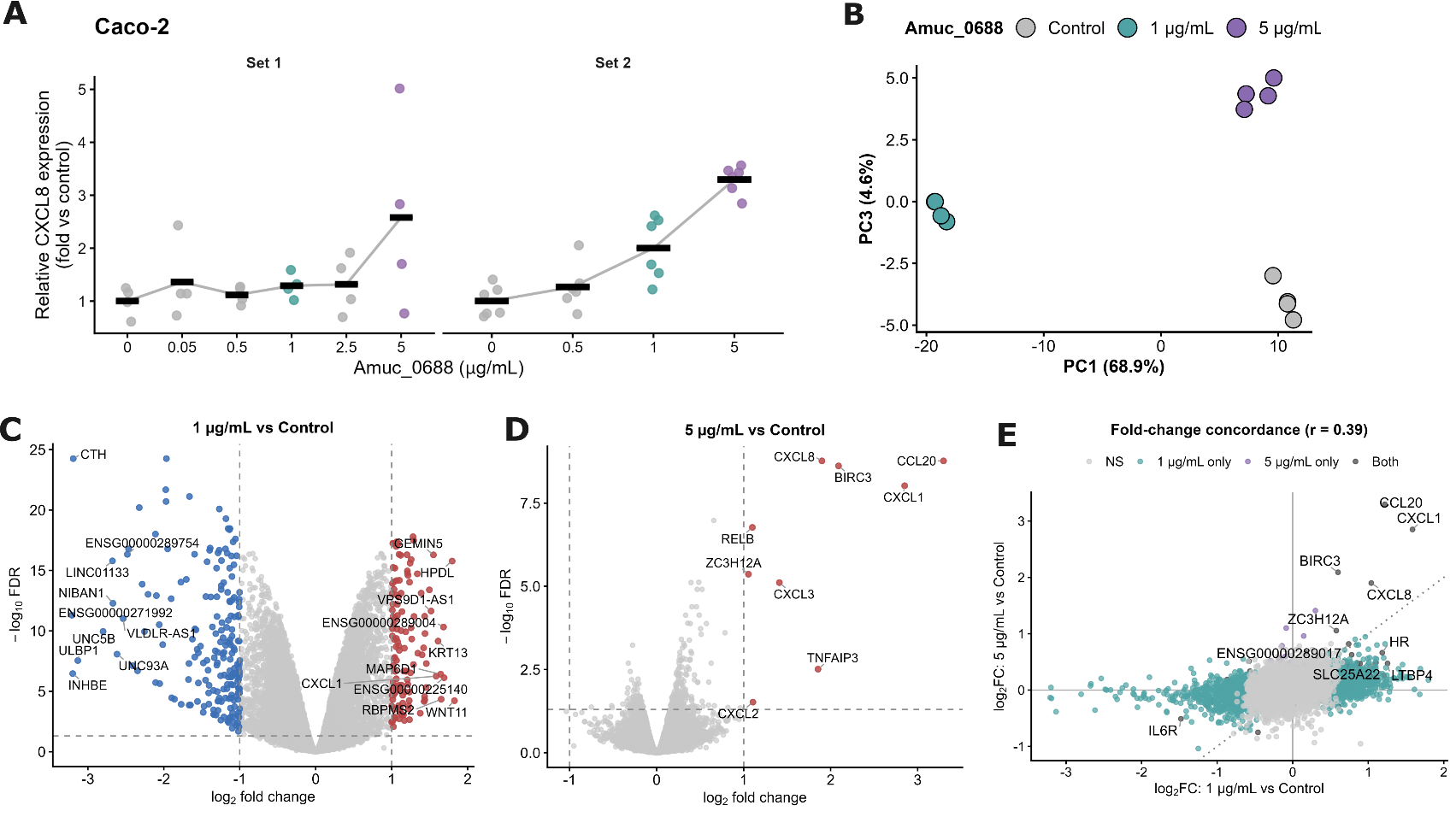

**Supplementary Fig. S29 |** **Transcriptional responses of Caco-2 cells to recombinant Amuc_0688 treatment.**

**(A)** CXCL8 expression in Caco-2 cells following Amuc_0688 treatment in two independent experiments (Set 1 and Set 2). Expression was normalized to 18S and is shown relative to the mean untreated control within each experiment. Points represent replicate samples and horizontal bars indicate means. The 1 and 5 µg/mL doses were selected for subsequent RNA-seq profiling. **(B)** Principal component analysis (PCA) of Caco-2 transcriptomes following 24-h exposure to recombinant Amuc_0688 at 1 or 5 µg/mL or control conditions (n = 4 per group). PC1 and PC3, explaining 68.9% and 4.6% of the variance, respectively, are shown. Each point represents an individual biological replicate. **(C,D)** Volcano plots showing differential gene expression in Caco-2 cells treated with recombinant Amuc_0688 at 1 µg/mL **(C)** and 5 µg/mL **(D)** compared with untreated controls. The x-axis represents log_2_ fold change, and the y-axis represents –log_10_FDR. Red and blue points indicate significantly upregulated and downregulated genes, respectively, while gray points indicate genes not meeting the significance thresholds (FDR < 0.05 and |log_2_ fold change| > 1). **(E)** Comparison of transcriptional responses to 1 and 5 µg/mL Amuc_0688 in Caco-2 cells. Each point represents one gene, plotted by its log2 fold change relative to control at each dose. Colors indicate genes significantly differentially expressed at 1 µg/mL only, 5 µg/mL only, both doses, or neither. Labels are shown for genes significantly differentially expressed at both doses.

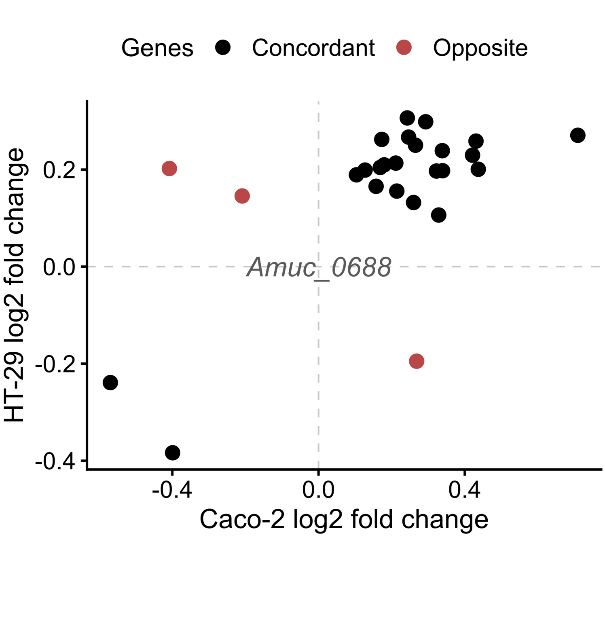

**Supplementary Fig. S30 |** **Comparison of transcriptional responses to Amuc_0688 in Caco-2 and HT-29 cells.**

Comparison of transcriptional responses to Amuc_0688 (1 µg/mL) in Caco-2 and HT-29 cells. Each point represents a gene significantly differentially expressed in both cell lines. Black points indicate concordant and red points opposite directions of change.

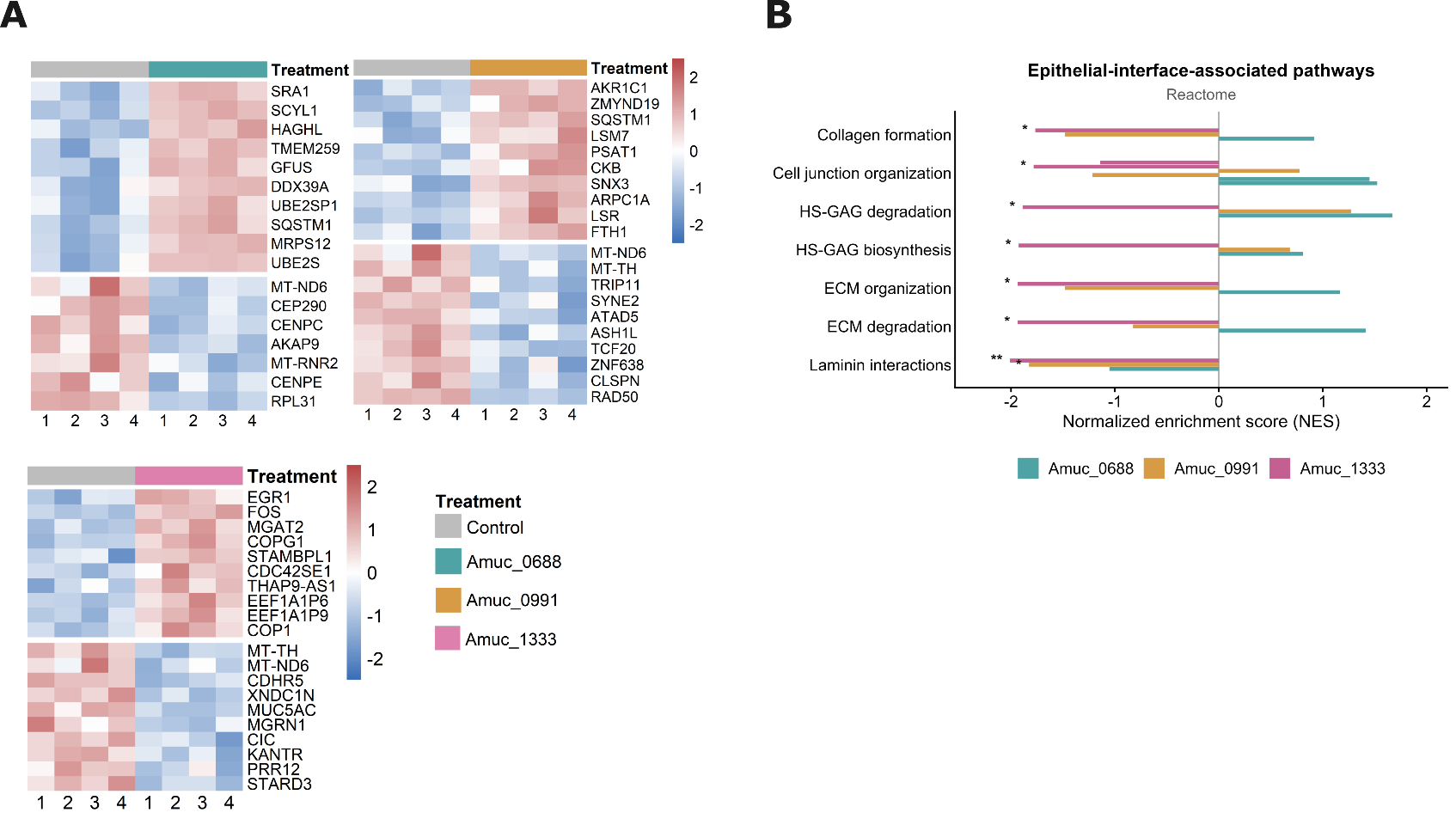

**Supplementary Fig. S31 | Transcriptional responses of HT-29 cells to recombinant Amuc_0688, Amuc_0991, and Amuc_1333.**

**(A)** Heatmaps showing the top differentially expressed genes in HT-29 cells treated with Amuc_1333, Amuc_0688 or Amuc_0991 (1 µg/mL) compared with controls (n = 4 per group). **(B)** Reactome epithelial-interface-associated pathways enrichment in HT-29 cells treated with Amuc_0688, Amuc_0991 or Amuc_1333 (1 µg/mL). Bars indicate normalized enrichment scores (NES). Positive and negative values indicate enrichment toward up- and downregulated genes, respectively. Asterisks indicate FDR-adjusted significance. ECM, extracellular matrix; HS, heparan sulfate; GAG, glycosaminoglycan.

**A**	**B**

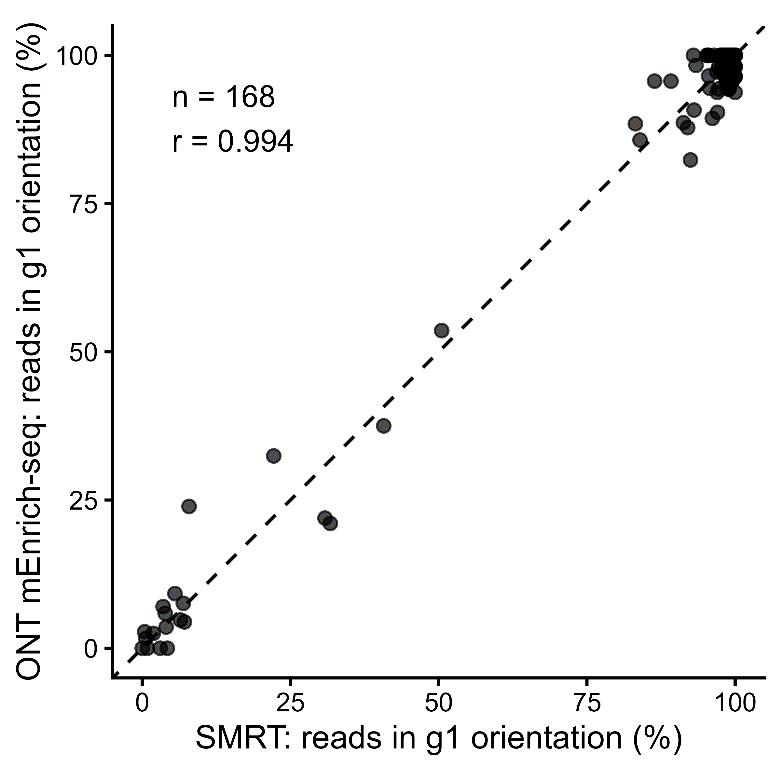

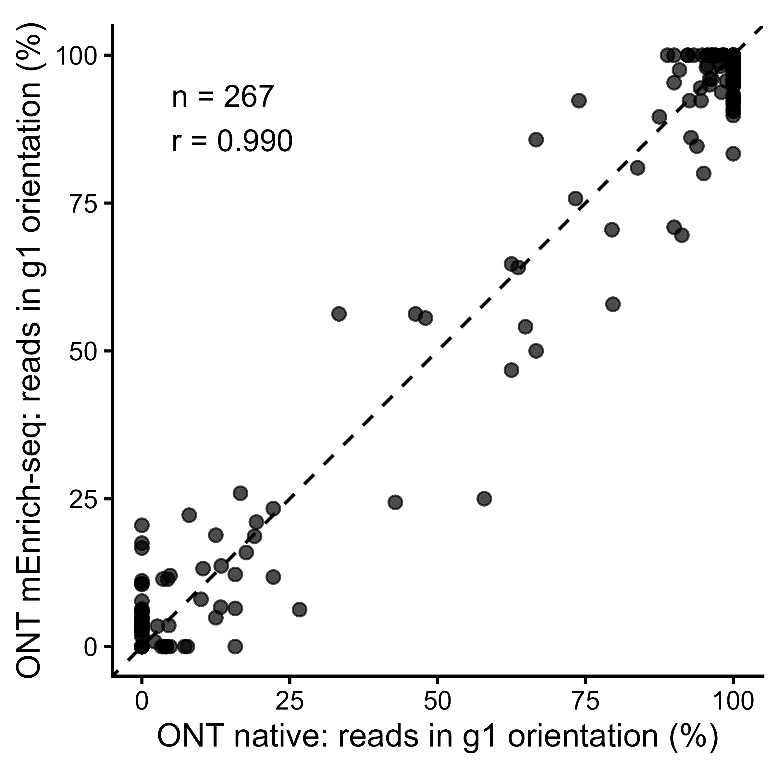

**Supplementary Fig. S32 | Validation of long-read gPV orientation quantification across sequencing and library-preparation approaches.**

**(A)** Comparison of g1 orientation estimates obtained by SMRT sequencing and ONT mEnrich-seq across 168 paired sample–gPV observations from four matched biological samples and 42 gPV loci. The dashed line indicates the line of identity. Pearson r = 0.994. (**B)** Comparison of g1 orientation estimates obtained by native ONT sequencing and ONT mEnrich-seq across 267 paired sample–gPV observations from 10 matched biological samples and 39 gPV loci. The dashed line indicates the line of identity. Pearson r = 0.990.

**A**	**B**

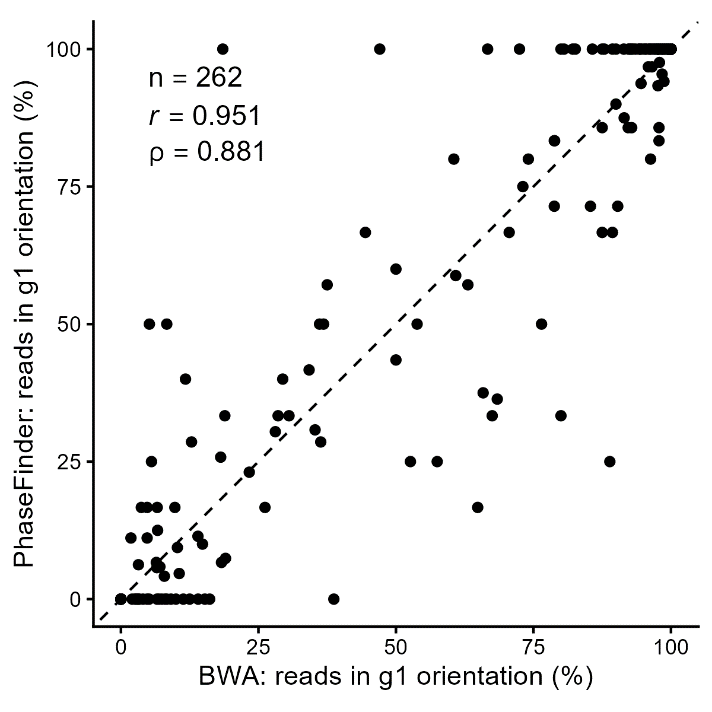

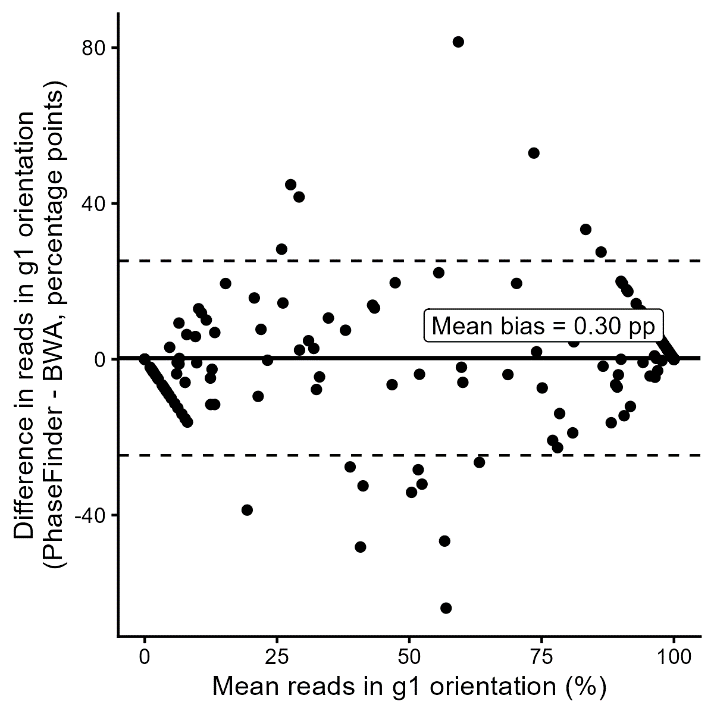

**Supplementary Fig. S33 | Benchmarking of short-read gPV orientation quantification against PhaseFinder.**

**(A)** Comparison of g1 orientation estimates obtained by competitive BWA mapping and PhaseFinder across 262 paired sample–gPV observations from 18 samples and 36 gPV loci. The dashed line indicates the line of identity. Pearson r = 0.951 and Spearman ρ = 0.881. (**B)** Bland–Altman analysis of the same paired estimates. The solid line indicates the mean difference between methods (PhaseFinder − BWA; bias, 0.30 percentage points), and dashed lines indicate the 95% limits of agreement (−24.66 to 25.27 percentage points).

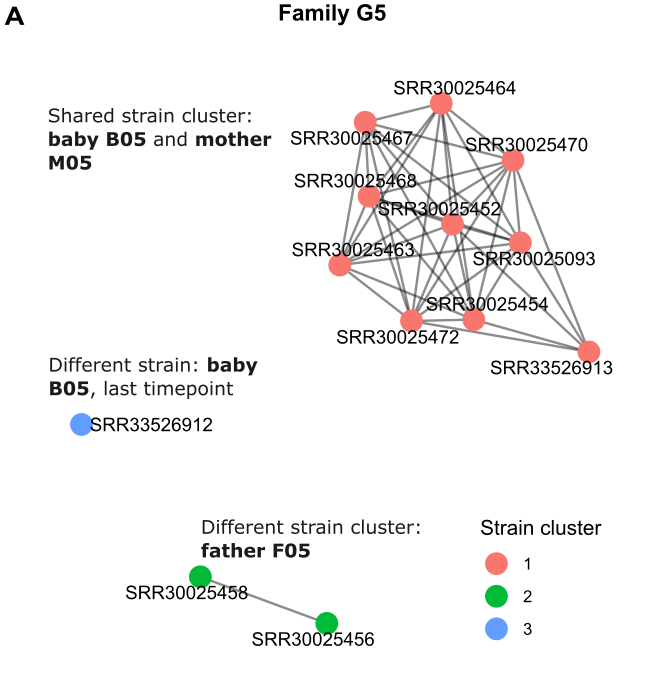

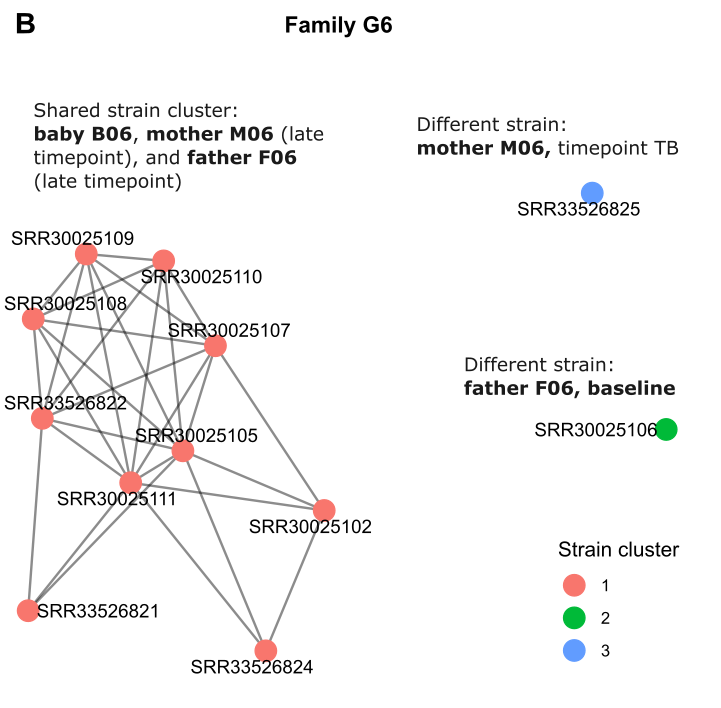

**Supplementary Fig. S34 | Validation of the same-strain classification framework using previously characterized family strain relationships.**

inStrain-based strain clustering of *A. muciniphila* populations from two densely sampled families from the Ricci et al. cohort. Nodes represent individual metagenomic samples, colors indicate strain clusters, and edges connect sample pairs classified as representing the same strain using the criteria applied in this study (popANI ≥0.99999 across ≥5 × 10⁵ compared bases). Selected family members and timepoints are annotated to facilitate comparison with the strain relationships reported by Ricci et al. The independently derived assignments reproduced the previously reported patterns of shared and distinct strains within these families, supporting the reliability of the same-strain classification framework used in this study.

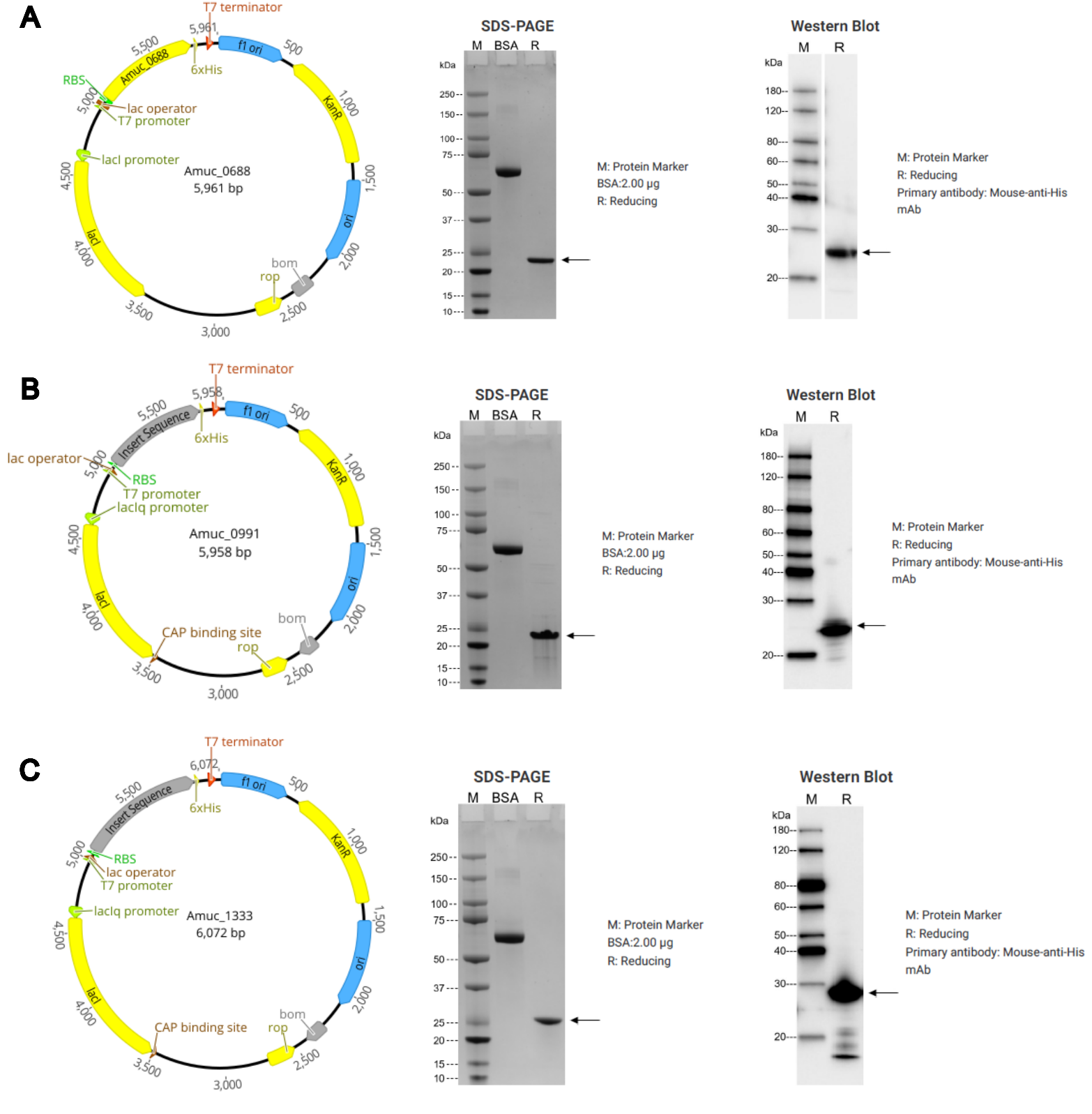

**Supplementary Fig. S35 | Construct design and validation of recombinant protein production.**

**(A–C)** Plasmid maps, SDS-PAGE analysis, and Western blot validation of recombinant Amuc_0688 **(A)**, Amuc_0991 **(B)**, and Amuc_1333 **(C)**. Plasmid maps are shown on the left. Protein samples were analyzed under reducing conditions, and Western blot detection was performed using an anti-His antibody, shown on the right. Arrows indicate the recombinant proteins. M, molecular weight marker; BSA, bovine serum albumin; R, reducing condition.
